# AI-seeded exascale computing maps the dark conformational landscape of the druggable GPCRome

**DOI:** 10.64898/2026.12.16.774457

**Authors:** Alejandro Peralta-García, Iris del Val-García, Anna Korda, Brian Medel-Lacruz, María Jose Varela, Natalia Acitores-Rich, Adrián García-Recio, Camilla Caprai, Miguel Dieguez-Eceolaza, David Aranda-García, Carmine Talarico, Andrea R. Beccari, Ferran Sanz, Antonella Di Pizio, Daniel Hilger, Matthias Elgeti, Jose Brea, María Isabel Loza, Javier García-Nafría, Toni Giorgino, Jana Selent

## Abstract

G protein-coupled receptors (GPCRs) are highly dynamic proteins that populate interconverting conformational ensembles with direct implications for ligand binding and signal transduction. A comprehensive dynamic view of the human 3D GPCRome is essential for advancing pharmacology and therapeutic development. However, current structural knowledge is dominated largely by static experimental snapshots that provide only a limited representation of the GPCR conformational landscape. Here, we introduce AI-GPCRmd, a large-scale integrative framework for mapping GPCR dynamics by seeding molecular dynamics simulations from AI-generated multistate structural models. Applying AI-GPCRmd to the human druggable GPCRome (402 receptors, including 92 orphan GPCRs) yields over 12 million snapshots spanning inactive, intermediate and active-like conformations. This resource expands accessible GPCR conformational space by four orders of magnitude, opening previously uncharted conformational territory. We validate the approach by determining a cryo-EM structure of the orphan receptor GPR32, showing that AI-seeded simulations recapitulate key experimental features while revealing additional conformational space. Moreover, conformational sampling across the druggable GPCRome reveals pronounced plasticity of therapeutically relevant binding sites, including the emergence of cryptic subpockets and state-dependent pockets. We demonstrate that targeting this expanded and previously unseen (“dark”) pocket space retrieves ligand chemotypes with nanomolar affinity that are missed when screening against experimental structures alone. To support GPCR pharmacology and ligand discovery, all data and tools are freely available through AI-GPCRmd (https://www.gpcrmd.org/ai-gpcrmd/).

## Introduction

G protein-coupled receptors (GPCRs) constitute the largest family of membrane receptors in the human genome and serve as central nodes in cellular communication. They transduce a wide range of signals, including light, odors, hormones, neurotransmitters and lipids, and represent primary drug targets, with approximately 36% of FDA-approved drugs acting on GPCRs^1^. These therapeutics are used to treat high-prevalence diseases such as hypertension (β-blockers), schizophrenia (dopamine receptor antagonists), diabetes (GLP-1 receptor agonists), inflammation (CCR5 inhibitors) and cancer (CXCR4 antagonists).

GPCRs do not function as static structures but as dynamic ensembles that interconvert between multiple conformational states^2^. Among them, specific physiologically relevant conformations can be stabilized by therapeutic agents, enabling engagement with distinct coupling partners (e.g., G proteins, GRKs and β-arrestins) that initiate diverse intracellular signaling cascades. Therefore, capturing this structural diversity of GPCRs is critical for drug discovery. Thanks to significant technological progress in X-ray crystallography and cryo-EM^3^, the structures of approximately 30% of human GPCRs have been experimentally resolved to date. Despite this rapid growth in experimentally determined GPCR structures, available structures typically capture only a very limited number of conformational snapshots from the vast dynamic landscape. Thus, expanding the coverage of pharmacologically relevant receptor conformations and capturing the associated plasticity of drug-binding sites, including transient and cryptic (sub)pockets has the potential to substantially accelerate the discovery of novel GPCR-targeting therapeutics with improved pharmacological characteristics.

Advances in deep learning enabled accurate multistate predictions of GPCR folds^4,5^, however, how to transform these static AI-generated models into functionally meaningful, druggable ensembles at GPCRome scale remains untackled. Here we introduce an AI-seeded, exascale molecular dynamics (MD) framework to systematically sample the conformational space of the druggable GPCRome by initiating long-timescale simulations from AlphaFold (AF) multistate models for 402 human receptors in both inactive- and active-like states. This strategy yields more than 12 million structural snapshots, four orders of magnitude beyond the current experimental repertoire, and maps a continuum from classical closed and open intracellular cores to previously unreported ultra-open states that differ across receptor classes and families.

Importantly, we benchmark this approach by solving the cryo-EM structure of the orphan immune receptor GPR32, whose active, Gi-coupled conformation validates key features of the MD-sampled ensemble, including an occluded extracellular entrance, a lateral lipid-facing gate and a state-dependent allosteric pocket above intracellular loop 2 (ICL2) that modulates constitutive activity in mutagenesis assays. Moreover, across the GPCRome, AI-seeded MD captures extensive orthosteric pocket plasticity, yielding multiple well-separated conformational clusters per receptor that differ markedly in shape and apolar-polar surface ratio. Importantly, exploiting this experimentally unobserved pocket space for structure-based screening uncovers ligand chemical space, with nanomolar affinity, that is otherwise inaccessible from experimental structures alone. Together, these results establish that non-experimental, AI-seeded MD-derived receptor conformations serve as privileged templates for high-affinity ligand discovery and that the choice of conformational cluster critically shapes both hit rates and recovered chemical space.

Overall, this work provides an unprecedented, proteome-scale view of GPCR dynamics and establishes a foundation for accelerating drug discovery across one of the most therapeutically important protein families. To maximize accessibility and impact, all molecular dynamics trajectories and analyses are freely available through GPCRmd (www.gpcrmd.org), an interactive platform for exploring GPCR conformational landscapes at atomic resolution.

## Results

### Covering the state-specific conformational space of the 3D GPCRome

In this study, we leverage AI-generated models from the AlphaFold multistate framework^4,5^ (mAF) to obtain both active and inactive states as starting points for large-scale computations across the majority of human GPCRs (Figure 1a-b). In total, 402 GPCRs were modeled in active and inactive states, yielding 804 distinct structures. From these, we initiated molecular dynamics simulations in triplicate for 1 μs each, enabling us to sample previously uncharacterized conformational space and amass over 12 million structural snapshots (Figure 1c-d). To achieve this, we harnessed the power of supercomputing facilities across two of Europe’s most advanced supercomputing infrastructures: Leonardo at CINECA, Italy, and MareNostrum 5 at the Barcelona Supercomputing Center. The project’s objectives were met by harnessing more than 17 GPU-years of advanced computational power, driven by NVIDIA’s A100 and Hopper H100 architectures with high-speed InfiniBand connectivity. This significant computational scale allowed us to explore complex molecular landscapes with a resolution and throughput previously unattainable, demonstrating the transformative potential of AI-guided, exascale-powered structural biology.

**Figure 1.**
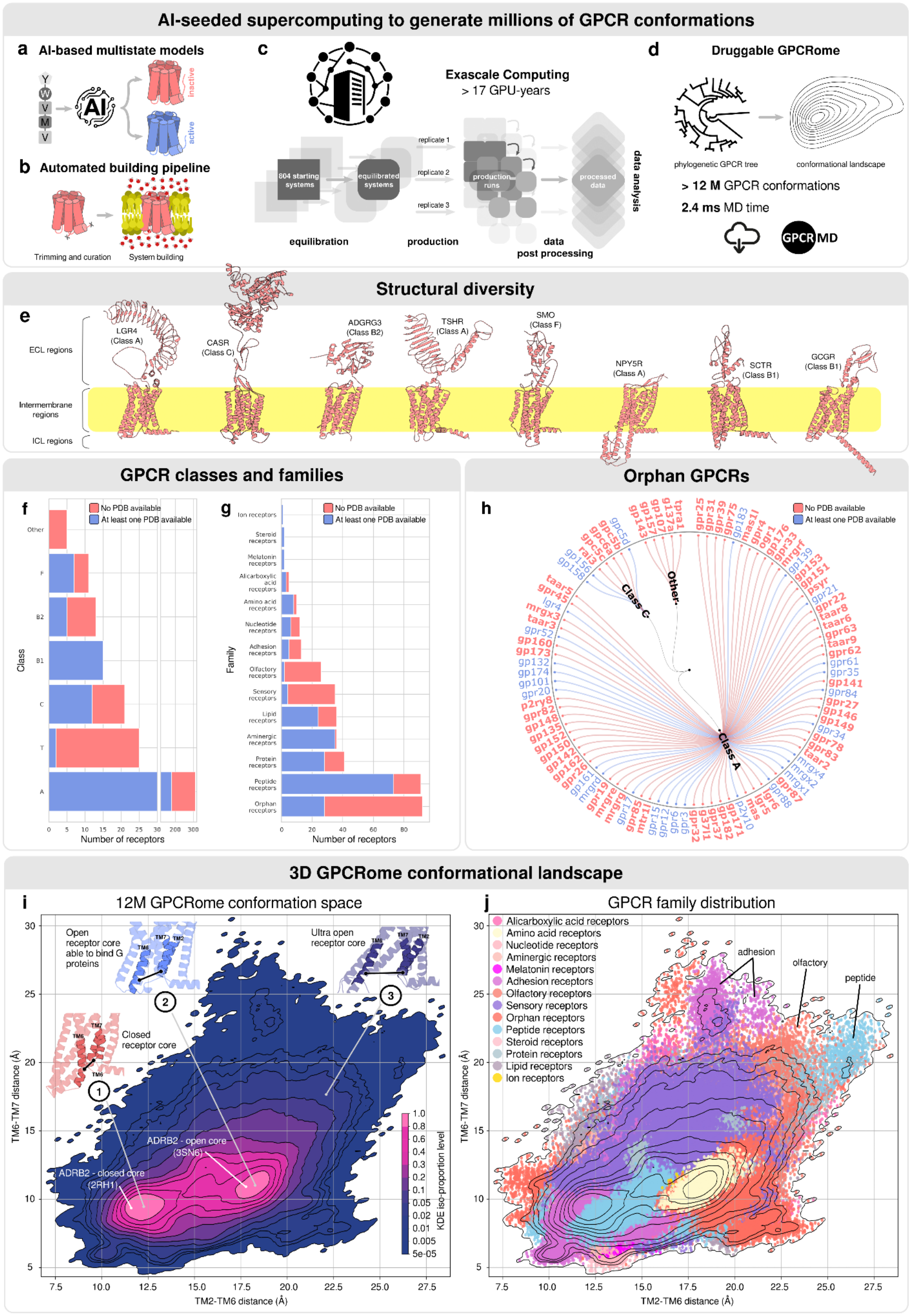
Overview of the analyzed GPCRome and structural comparison between mAF models and experimentally resolved structures. a, **b)** Schematic workflow representation. AI-generated GPCR models from the multistate AlphaFold (mAF) dataset in GPCRdb are trimmed and curated before system setup. **c)** Systems are submitted to high-performance computing facilities for equilibration and production runs (total of > 17 GPU years). Systems are subjected to 1 µs MD simulations with three independent replicates per system and state, accumulating 6 µs per receptor type. **d)** The output is a conformational landscape for the druggable GPCRome, including > 12 million structural snapshots extracted from more than 2.4 ms of simulation. The entire dataset can be downloaded from GPCRmd (www.gpcrmd.org). **e)** Examples of structural diversity of GPCRs across different classes. **f)** Distribution of receptors across GPCR classes. Receptors are color-coded based on the availability of an experimentally resolved structure: blue for receptors with at least one experimentally resolved structure available and red for those without an experimentally resolved structure. Class T had the highest percentage of unresolved structures (92%), followed by B2 (61.5%), class C (42.9%), class A (42.3%) and class F (36.4%). **g)** Distribution of receptors across GPCR families. Olfactory receptors were the least resolved (96.3%), followed by sensory (88.6%), orphan (69.6%), adhesion (61.5%), and protein receptors (31.7%). **h)** Phylogenetic representation of the orphan GPCRome. The majority of which is unresolved (69.6%) and belong to class A (87.0%). **i)** 12 Million conformational space of the druggable GPCRome, combining AI-seeded MD simulations from inactive and active receptor states. The receptor conformational space is plotted based on the degree of core opening—a key feature for engaging intracellular signaling partners—measured by the outward movement of TM6 relative to TM2 and TM7. High-density regions (pink) correspond to the starting conformations: closed core (1) and open core (2). There are also high densities along the shortest pathway connecting the closed and open receptor cores. Notably, we identify a vast, previously unexplored conformational space that includes receptor states with ultra-open cores (3). **j)** Distribution of the 14 GPCR families across the sampled conformational space.

Our dataset captures the remarkable structural diversity of GPCRs, in particular the extracellular (ECL) and intracellular (ICL) domains (Figure 1e), spanning six GPCR classes (Figure 1f), 14 families (Figure 1g), and 80 types (Supplementary Figure 1). Class A dominates with 312 receptors, underscoring its biological importance (Supplementary Figure 2), while other classes—including B1, B2, C, F, and T—are represented by up to 25 receptors each (Supplementary Figure 3). Among receptor families, orphan receptors (92) and peptide receptors (91) constitute the largest groups, highlighting major areas for therapeutic exploration (Figure 1g, Supplementary Table 1). Additional prominent families include protein receptors (41), lipid receptors (36), aminergic receptors (36), sensory receptors (35), and olfactory receptors (26), reflecting the broad functional range of the GPCRome. Importantly, our dataset substantially expands structural coverage (blue) into regions of conformational space that remain experimentally unresolved (red) (Figure 1f-h; Source Data 1). While class A and B1 receptors are the most experimentally characterized to date, our dataset provides critical new insights into underexplored classes, particularly T, B2, C, and F (Figures 1f). Notably, one of the most significant advances is the characterization of structural dynamics in orphan receptors, a group with vast and largely untapped therapeutic potential across diverse disease contexts (Figure 1h).

A valid concern relates to the accuracy of AF predictions for GPCRs. AF has been extensively benchmarked across diverse protein classes^5^, including structurally challenging regions such as flexible loops^6^. A comprehensive description of model selection, curation, structure and dynamics validation is provided (Supplementary Note 1, Supplementary Figures 4 to 10, Supplementary Table 2, Supplementary Data 2 to 6). Nevertheless, despite favorable prediction confidence scores, local deviations in helix positioning, sidechain orientations, and flexible loop conformations are inevitable and should be expected (Supplementary Note 1). Importantly, these structural variations do not constitute a fundamental limitation of the present study. Such deviations often represent alternative conformations within the GPCR conformational landscape rather than random modeling errors^4^. In addition, the mAF models are used here solely as starting conformations for extensive MD simulations (6 μs per receptor), which systematically drive GPCR systems toward physically realistic regions of the conformational space. As illustrated by a representative example, MD simulations initiated from mAF models are capable of sampling conformations that closely resemble previously “unseen” experimental structures, as shown for the orphan receptor GPR32 (discussed in a later section). Most importantly, although full convergence of the GPCR conformational landscape remains beyond current technological capabilities, we demonstrate below that the breadth and diversity of the sampled conformational space can be systematically exploited to enable actionable structure-based drug discovery.

### Accessing a 12-million conformational space of the druggable GPCRome

To efficiently sample the conformational space of the druggable GPCRome across classes A, B1, B2, C, F, and T, we initiate MD simulations from AI-predicted inactive and active receptor states. Throughout this work, we use the following terminology. A snapshot refers to an individual MD trajectory frame at a specific time point. A conformation refers to the three-dimensional molecular structure represented by a given snapshot. A conformational cluster denotes a group of structurally similar conformations identified through clustering analysis, whereas a conformational state refers to a broader, physically or functionally meaningful region of conformational space that may encompass one or multiple clusters.

Over an accumulated simulation time of 6 μs per receptor, yielding more than 12 million structural snapshots in total, we expect that intrinsic receptor flexibility would allow both inactive and active starting structures to escape their initial basins, leading to bidirectional exploration and partial overlap of the sampled conformational space along the (in)activation landscape. A key feature of GPCR activation and conformational diversity is the opening of the receptor core on the intracellular side, which enables transducer binding (e.g., G proteins, GRKs, or β-arrestins). This process notably involves the outward movement of transmembrane helix 6 (TM6).

To visualize the sampled conformational landscape, we plot the receptor core opening across the druggable GPCRome as a function of TM6 outward displacement relative to TM2 and TM7 (Figure 1i, Supplementary Figure 11). The resulting map shows high-density regions around the initial inactive (Figure 1i, label 1) and active (Figure 1i, label 2) starting structures. Notably, we also observe densely sampled intermediate conformations along the shortest pathway between inactive and active states, indicating frequent receptor transitions between the open and closed core. Strikingly, the map also reveals an extensive “dark conformational space” (Figure 1i, label 3). We define this space as a region of the sampled receptor core landscape (Figure 1i) that is typically not seen in experimentally solved structures (Supplementary Figure 12), and it includes alternative closed, intermediate and ultra-open core conformations. Here, ultra-open denotes receptor conformations with a core opening larger than that of the canonical G protein-bound state. Of note, the sampled space reflects the coverage achieved by simulations seeded from inactive and active mAF models, without implying energetic favorability, thermodynamic populations or biological function. Although direct experimental observation of ultra-open conformations is scarce, several lines of evidence support their existence (Supplementary Note 2). First, for the AT1R, a nanobody captured a receptor core opening larger than in the G protein-bound state (PDB 6DO1 versus 7F6G), which overlaps with the space sampled in our simulations (Supplementary Figure 13a, Supplementary Table 3). Second, a similar ultra-open conformation is stabilized by a small allosteric modulator that intercalates between TM6 and TM7 of the AT1R (PDB 9Q0F, Supplementary Figure 13b), which is further supported by double electron–electron resonance (DEER)^7^ (Supplementary Figure 13c). Third, single-molecule FRET (smFRET), which resolves real-time conformational dynamics, reveals low-FRET states of the µOR in cumulative profiles and individual traces^8^ (Supplementary Figure 13e,f). These low-FRET states indicate core openings larger than in the Gi-bound structure (PDB 9PY2), similar to what is observed in the sampled space by mAF-MD for the µOR (Supplementary Figure 13d).

Together, these experimental data suggest that TM6 flexibility allows the receptor to sample larger core openings. However, further experimental work is needed to validate the extent of this computationally accessible space.

We investigated the distribution of the 14 GPCR families across the sampled conformational space (Figure 1j). There is a substantial overlap around the initial active and inactive starting structures, making it difficult to distinguish individual families due to color blending. However, in the more extreme regions of the conformational landscape, distinct family-specific patterns begin to emerge. For instance, we find that this region is explored by peptide receptors (light blue), olfactory receptors (red), and adhesion receptors (purple). This suggests that different receptor families have different dynamics and can explore differential conformational space. This pattern also holds at the class level. Class A receptors show a broad distribution of core opening (Supplementary Figure 11), consistent with the peptide and olfactory subfamilies discussed above (Figure 1j). Class B1 and B2 receptors reach a distinct, separated population of ultra-open conformations, whereas class C, F and T are restricted to less open core conformations. We reasoned that specific structural signatures underlie these differences in the propensity for core opening. Interestingly, a sequence analysis of class A receptors that consistently sample ultra-open cores for a substantial part of the simulation time shows enriched polar and charged substitutions across several transmembrane helices, most prominently in TM6 (Supplementary Figure 14a–d). In contrast, receptors that spend a smaller fraction of the simulation time in ultra-open cores typically feature nonpolar residues specifically at positions 6.40 and 6.44 in TM6, which form hydrophobic packing interactions with TM3, TM5 and TM7 (Supplementary Figure 14b). We hypothesized that polar substitutions at these positions disrupt this hydrophobic interface, weaken TM6 packing against neighboring helices, increase TM6 flexibility and thereby favor sustained open core conformations. To test this, we introduced two polar substitutions observed in receptors with sustained core openings (I6.40H and F6.44D, Supplementary Figure 14c) into a receptor with reduced propensity to sample ultra-open cores over time. For this, we used the β2-adrenergic receptor (β2AR), which is an important therapeutic target for the treatment of asthma and chronic obstructive pulmonary disease ^9,10^. Of note, in MD simulations, each single mutation prolonged the time the β2AR spent in ultra-open core conformations (Supplementary Figure 14d), and the effect was further enhanced in the I6.40H/F6.44D double mutant. Together, these results suggest that increased polarity in TM6 promotes sustained core opening. This signature is, however, likely only one contributing factor. Additional sequence- and structure-dependent mechanisms probably act at the level of individual GPCR subtypes to shape receptor flexibility and the propensity for core opening.

Regarding the timescale, the sampled conformational space suggests that spontaneous transitions from inactive or active states toward intermediate and even opposite conformational states can occur during an accumulated timescale of 6 μs (Supplementary Note 3, Supplementary Figures 15 to 18, Supplementary Table 4, Supplementary Data 7 to 9). This observation is consistent with our recent work^11^ and that of others^12^, showing that once initiated, state transitions themselves are rapid processes and can take place on the nano- to microsecond timescale. Moreover, we confirm that the sampled ensembles reproduce the canonical, residue-level hallmarks of class A activation. This includes the ionic lock, toggle switch, NPxxY motif, and PIF connector which show expected state-dependent geometry maintained across the class A GPCRome (Supplementary Figure 8)^12,13^. Beyond the consistency of timescale and structural hallmarks, the sampled space is also in line with experimental evidence for functional TM6 conformational heterogeneity. In the β2AR^14^, the µ-opioid receptor^8^ and the AT1R^15,16^, DEER experiments resolved several TM6 conformations between the inactive and fully active positions, and ligands with different signaling properties (Gi versus Gs^14^, G protein versus β-arrestin^8,15^, or β-arrestin tail versus core engagement^16^) populate these conformations to different degrees.

### Cryo-EM confirms the sampled conformational space for the orphan GPR32

In order to confirm that AI-seeded MDs can reliably identify true conformations, we experimentally determined the structure of a new GPCR using cryo-EM. GPR32 is expressed in immune cells and controls inflammation resolution and atheroprotection^17,18^. It is an orphan Class A GPCR for which there is no widely accepted endogenous agonist (Resolvin D1 has been proposed with some controversy^19,20^), and no experimental structure is available to date. GPR32 displayed significant constitutive activity for Gα_i_ and β-arrestin 2 as measured in recruitment assays in mammalian HEK293T cells (Figure 2a), which allowed us to determine its cryo-EM structure in the absence of exogenous ligand while coupled to a Gα_i_βγ heterotrimer to 3.3 Å resolution (Figure 2b-c, Supplementary Figure 19 and 20, Supplementary Table 5). GPR32 displays a structure typical for a Class A GPCR, with a fold resembling that of peptide receptors (e.g. Chemerin receptor, C3AR or FPR1) when searching against the Protein Data Bank (PDB) database using PDBeFOLD^21^. However, in the case of GPR32, the extracellular loop 2 (ECL2) forms a β-sheet that packs tightly against the extracellular loop 3 (ECL3), fully closing the extracellular pocket to soluble molecules (Figure 2d). In addition, GPR32 displays a wide open cavity between TM4 and TM5 (Figure 2e), with the opening facing the membrane bilayer and the pocket running parallel to the plane of the membrane across the receptor. The pocket displays marked differences in physicochemical properties including a hydrophobic end and a positively charged entrance including R180^4.64^, H176^4.60^, H220^5.42^ and H213^5.35^ (Figure 2f). Interestingly, an unidentified cryo-EM density was observed at the orthosteric binding site, being the likely cause of the receptor constitutive activity observed in cellular assays (Supplementary Figure 20b). Several orphan GPCRs with constitutive activity in cellular assays have been later shown to have constitutive lipid binding, and hence are constantly activated^22^. Therefore, GPR32 could constantly harbour an endogenous agonist at the orthosteric binding site, however, its identification relying exclusively on the cryo-EM density was not possible. Finally, the cryo-EM structure reveals canonical structural elements involved in interactions with the Gα protein C-terminal α5 helix, which is tightly packed against the intracellular part of TM6 (A251^6.30^, R253^6.32^, P254^6.33^, L257^6.36^, L258^6.37^, L261^6.40^) with contributions from ICL3, TM3, TM5, TM7 and H8 (Figure 2g). Additionally a second canonical interface is present involving interactions between ICL2 and the Gα_i_ N-terminal helix, the C-terminal α5 and the loops connecting the β-strands (Figure 2h).

**Figure 2.**
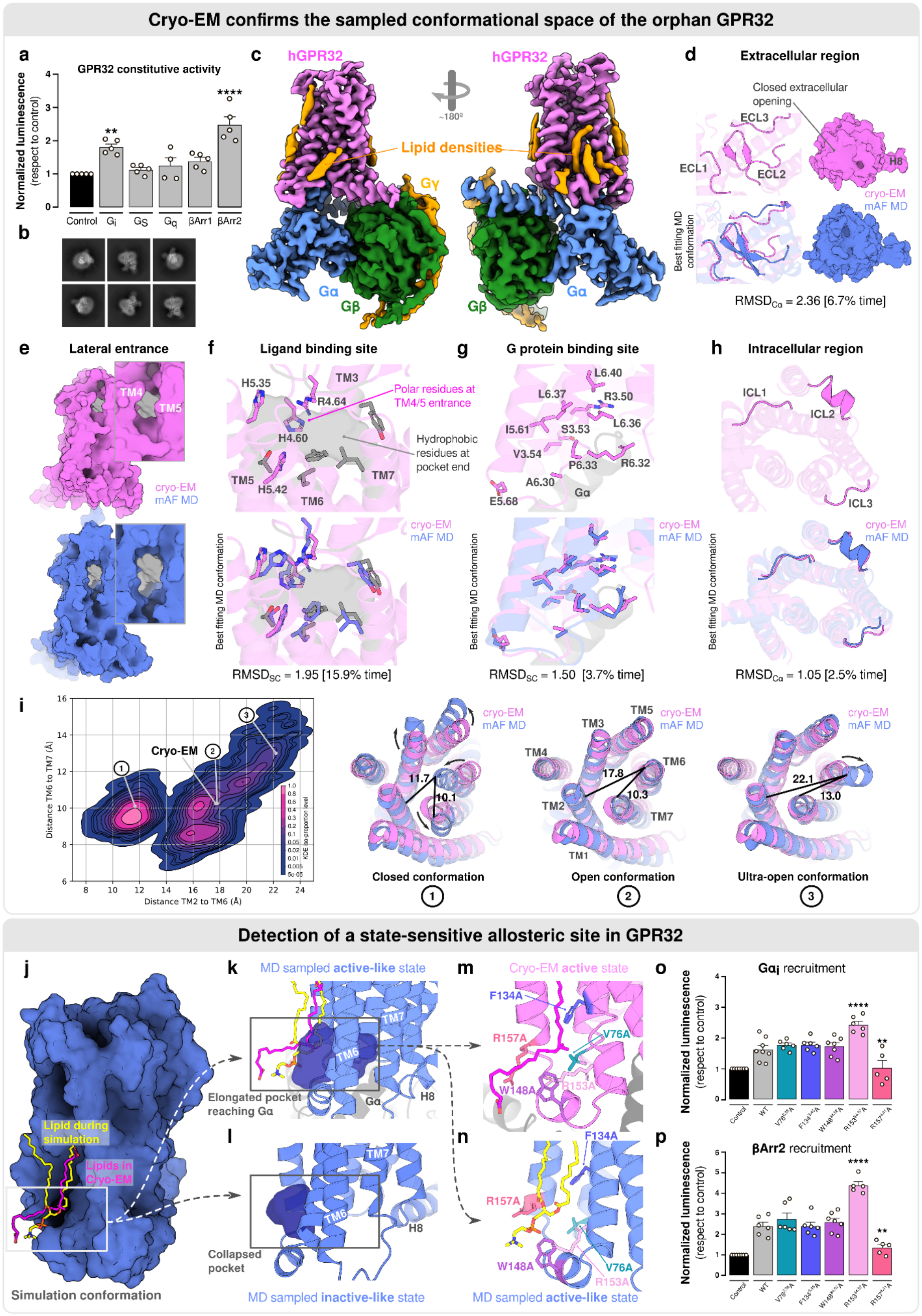
Cryo-EM structure of GPR32 validates the conformational space sampled by mAF–MD simulations. a) Constitutive activity of GPR32 as performed using the NanoBit assay. All data are means ± SEM of at least four independent experiments performed in technical triplicate. *P<0.05 (one-way ANOVA with Dunnett post hoc analysis). Statistical analysis was performed in GraphPad Prism 8.0.1 using a one-way ANOVA followed by a Dunnett’s test. **b)** Representative cryo-EM particle images of GPR32. **c)** Cryo-EM density map of the human GPR32 coloured by subunit (GPR32-pink, Gα_i_-blue, Gβ-green, Gγ-orange, lipids-orange) **d–h)** Structural comparison between the cryo-EM structure alone (top, pink) and its superposition with the closest matching conformation sampled from mAF-MD simulations (bottom, blue). Structural similarity is quantified by the root mean square deviation (RMSD), with the accumulated time of occurrence in the MD simulations indicated in brackets. **d)** Extracellular loop regions showing a closed extracellular opening (surface representation). The lowest RMSD value for the Cα atoms of the extracellular loop region and the cumulative simulation time within a cutoff threshold of ±1 Å RMSD relative to the cryo-EM GPR32 structure are indicated. **e)** Presence of a lateral entrance gate. Protein shown as surface representation. An unidentified orthosteric-pocket density observed in the cryo-EM map is shown in grey for reference. **f)** Residue composition of the orthosteric binding site, revealing polar residues at the lateral entrance and hydrophobic residues toward the pocket end. The lowest RMSD value for the side chains of the ligand binding site and the cumulative simulation time within a cutoff threshold of ±1 Å RMSD relative to the cryo-EM GPR32 structure are indicated. **g)** Residues involved in G protein binding. The lowest RMSD value for the side chains of the G protein binding site and the cumulative simulation time within a cutoff threshold of ±1 Å RMSD relative to the cryo-EM GPR32 structure are indicated. **h)** Intracellular loop regions (ICL1–3), with ICL2 adopting a helical conformation. The lowest RMSD value for the Cα atoms of the intracellular loop region and the cumulative simulation time within a cutoff threshold of ±1 Å RMSD relative to the cryo-EM GPR32 structure are indicated. **i)** AI-MD derived conformational space of the orphan GPR32. Conformations are projected according to the degree of core opening, quantified by the outward displacement of TM6 relative to TM2 and TM7. Closed conformations (inactive-like, structure 1), open conformations (active-like and resembling the cryo-EM structure, structure 2), and ultra-open conformations (structure 3) are sampled during AI-seeded MD simulations. **j)** Lipid binding at the intracellular side of GPR32 observed in the cryo-EM structure (purple) and in MD simulations (yellow). **k)** Elongated binding pocket extending toward the α5 helix in the active GPR32 receptor state sampled by mAF–MD. **l)** Collapsed binding pocket in the inactive GPR32 receptor state sampled by mAF–MD. **m, n)** Key residues involved in lipid binding in the cryo-EM structure and in the MD-sampled state, including R157^4.41^, W148^34.52^, V76^2.38^, F134^3.45^, and R153^34.57^. **o, p)** Alanine site-directed mutagenesis of residues in the lipid binding site and their impact on constitutive recruitment of Gα_i_ and β-arrestin 2 performed as in panel **a.** All data are means ± SEM of at least four independent experiments performed in technical triplicate. *P<0.05 (one-way ANOVA with Dunnett post hoc analysis). Statistical analysis was performed in GraphPad Prism 8.0.1 using a one-way ANOVA followed by a Dunnett’s test.

A comparison of the cryo-EM structure of GPR32 with conformations sampled from AI-seeded MD simulations reveals striking similarities. For instance, the double-stranded architecture formed by ECL2 packing against ECL3 is well defined and can occlude the extracellular entrance (Figure 2d). Interestingly, our simulations reveal that this extracellular entrance can transiently open, likely promoted by the absence of an orthosteric ligand in the MD simulations (Supplementary Figure 21a), suggesting that ligands can also enter the receptor from the extracellular side. One notable difference is that the ECL2 strands appear slightly longer in the MD ensemble than in the cryo-EM structure (Figure 2d). Another marked structural feature recovered in the MD-sampled conformational space is the entrance between TM4 and TM5 (Figure 2e). MD simulations indicate that this lateral opening in GPR32 is flexible and can fully close during simulations (Supplementary Figure 21b). Moreover, despite the absence of the orthosteric ligand and the G protein, we observe a good structural alignment of residue sidechains within the orthosteric binding pocket (Figure 2f), residues flanking the G protein binding site (Figure 2g) and the overall fold of the intracellular loops (Figure 2h). Of note, when comparing these structural features with the initial mAF model, we find that the structural similarity is lower compared to MD-sampled conformations (Supplementary Table 6) indicating that MD can drive conformations closer to experimentally solved cryo-EM structure.

Importantly, in addition to conformations that closely resemble the cryo-EM structure, our simulations capture a large, experimentally unobserved conformational space for the GPR32 based on the TM6 outward movement (Figure 2i). On the one hand, we identify closed intracellular core conformations corresponding to inactive-like states that are unable to couple G proteins (Figure 2i, structure 1, TM2-TM6 distance: 11.7 Å). Moreover, we identify GPR32 conformations displaying a markedly enlarged opening of the intracellular receptor core (Figure 2i, structure 3, TM2-TM6 distance: 22.1 Å) compared to the G protein coupled conformation (Figure 2i, structure 2, TM2-TM6 distance: 17.8 Å). The role of the ultra-open conformation may be to facilitate initial G protein recognition and penetration into the receptor core which could be followed by core closure around the Gα α-helix to form the functional signaling complex (i.e., induced fit mechanism) with implications for G protein selectivity (see discussion). However, we can expect that these ultra-open core states are likely transient in nature and therefore challenging to capture experimentally.

Of note, structural features that most closely resemble the cryo-EM structure (Figure 2d–h) are not all observed within a single MD-derived conformation. For example, while a conformation observed at 22 ns most closely reproduces the ligand-binding pocket observed in the cryo-EM structure (Figure 2f), a conformation at 57 ns more closely resembles the G protein binding interface (Figure 2g). This observation is consistent with the view that GPCRs are highly flexible proteins, in which different receptor regions, despite being loosely coupled, can independently explore conformational space. This has been previously reported where a GPCR despite being coupled to an agonist can adopt a closed intracellular core^13,23^.

Overall, the data support the notion that AI–seeded MD simulations reliably generate conformational ensembles that not only recapitulate experimentally determined structures, but also reveal a broad, previously unexplored conformational space that is likely relevant for GPCR activation and G protein coupling.

### Experimental confirmation of the allosteric function for a state-dependent pocket

We previously showed that lipid dynamics and their interactions with GPCRs detected in MD simulations can reveal potential allosteric sites as well as ligand entry pathways in GPCRs^11^. An analysis of lipid penetration into the GPR32 discloses such a prominent site above ICL2, between TM4 and TM5 (Figure 2j, yellow lipid). Remarkably, this finding is consistent with the cryo-EM structure of the active G protein coupled GPR32, which displays density for two well-ordered lipid moieties, modelled as palmitic acid, although the precise molecular identity cannot be unambiguously assigned (Figure 2j, purple lipid moieties). MD simulations suggest that the main lipid occupies an elongated pocket that reaches the α5 helix of the G protein (Figure 2k). Notably, MD indicates that this elongated pocket is state-dependent, being present only in the active-like conformations (Figure 2k) but not in the inactive-like states (Figure 2l). Interestingly, the potential of this pocket to function as an allosteric site for GPR32 modulation is supported by observations that analogous pockets in other GPCRs accommodate allosteric ligands^24^. To experimentally validate the functional relevance of this putative allosteric pocket, we focused on five residues in the lipid binding site of the cryo-EM structure and the MD-sampled active state (R157^4.41^, W148^34.52^, V76^2.38^, F134^3.45^, R153^34.57^) (Figure 2m, n). Among them, the positively charged R157^4.41^ seems to have the most important role by forming strong electrostatic interaction with negatively charged phosphate group of the lipid in MD or H-bonding the carboxylic acid group of the fatty acid in the cryo-EM, as well as establishing Van der Waals interactions with the carbon chain. In contrast, the hydrophobic residues seem to form more unspecific contacts with the lipid/fatty acid tails. Finally, R153^34.57^ is more oriented towards the inside of the pocket without a clear contribution. To evaluate their functional role, we performed alanine site-directed mutagenesis on each residue, quantified surface expression to ensure similarity to the wild-type receptor (Supplementary Figure 22), and measured their constitutive recruitment of Gα_i_ and β-arrestin 2 using the NanoBit system in HEK293T cells (Figure 2o-p). Interestingly, alanine substitution of hydrophobic residues seems to have no major impact on G protein or arrestin recruitment. In contrast, R157^4.41^A, a residue whose sidechain significantly interacts with the main lipid inserting in the pocket, displayed a significant reduction in constitutive activity in both Gα_i_ and β-arrestin2 recruitment supporting an allosteric hotspot. Surprisingly, R153^34.57^A enhanced constitutive activity in Gα_i_ and β-arrestin 2. One possible mechanistic explanation is that removing this bulky sidechain could allow an even better penetration of the lipid into this pocket that further stabilizes the active receptor state which is measured as enhanced receptor activity.

In summary, our computational analysis identifies a state-dependent allosteric site in GPR32. Computational models, cryo-EM and mutational validation studies suggest that this site mediates a positive allosteric modulation effect of lipids on the GPR32.

### AI-seeded MD samples conformational states relevant to ligand binding

Can AI-seeded simulations reveal receptor conformations that enable ligand binding? Ligand recognition by a GPCR, whether involving full, inverse, biased agonists or antagonists, depends on the receptor adopting specific, functionally relevant conformations of the orthosteric pocket. Previous studies have shown that sidechain conformations in ligand-binding pockets of AlphaFold models often differ from experimentally observed pocket orientations, frequently resulting in steric clashes with experimentally resolved ligands^25^. In this respect, it remains largely unknown whether such critical binding sites conformations can be accessed using AI-seeded MD simulations in the absence of ligands in the apo GPCR. Results for the GPR32 (Figure 2f) indicate that such pocket conformations can be indeed partially explored in the absence of the ligand. To address this more systematically, we studied the β2 adrenergic receptor (β2AR). In detail, we analysed if the sampled conformational space collected from the ligand-free mAF model of the β2AR discloses pocket conformations that are structurally close in sidechain orientations to experimentally resolved ligand-bound pockets in 26 β2AR structures (Figure 3a, Source Data 10). For this, we calculated the root-mean-square deviation (RMSD) of residues in the orthosteric binding pocket along the MD trajectory and assessed the time spent in a conformation close to the PDB structure.

**Figure 3.**
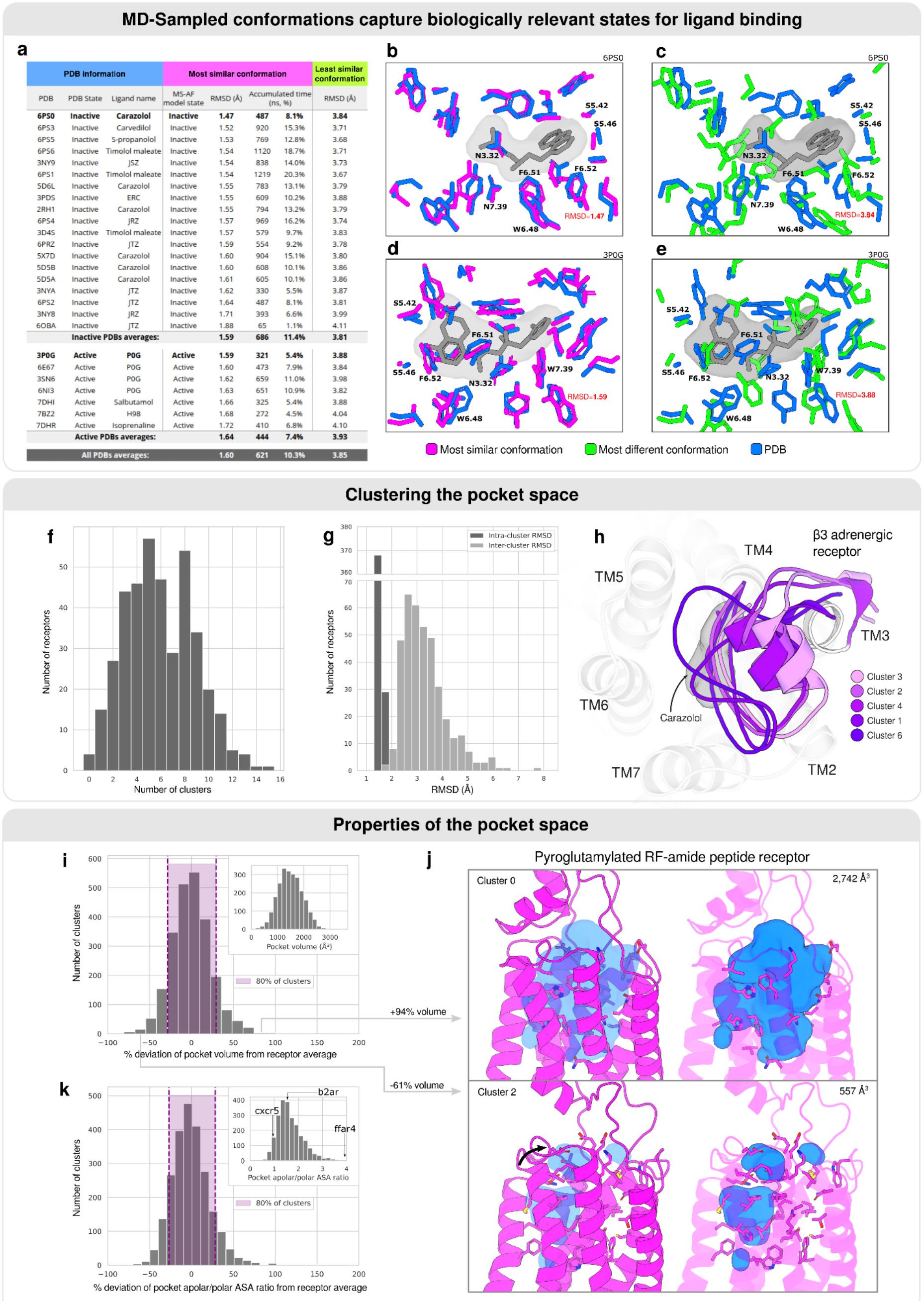
AI-seeded MDs sample conformational states relevant to ligand binding.a) Recovery of β2 adrenergic receptor (β2AR) orthosteric pocket conformations in AI-seeded MD simulations. Root-mean-square deviation (RMSD) of orthosteric pocket residues in β2AR MD trajectories compared to 26 ligand-bound β2AR experimentally resolved structures from the Protein Data Bank (PDB). The structural recovery is assessed for both inverse agonists/antagonists (19 PDBs) and agonists (7 PDBs). For each experimentally resolved structure, two MD-derived conformations are reported: (i) the conformation most similar to the orthosteric pocket of the experimentally resolved structure, including the state in which the receptor was modeled, its RMSD, and the accumulated time of occurrence spent within +0.3 Å of that RMSD (the percentage is according to the total active and inactive simulation time of 6 µs), and (ii) the conformation most different from the orthosteric pocket of the experimentally resolved structures (RMSD shown in the table). The best structural recovery is observed for the inverse agonist carazolol (PDB ID: 6PS0) and the agonist P0G (PDB ID: 3P0G). **b, c)** Comparison of orthosteric pocket sidechain conformations of AI-seeded simulations with the inactive β2AR PDB 6PS0. **b)** Residues in the orthosteric pocket from MD simulations closely resemble those in PDB 6PS0, with an RMSD of 1.47 Å and an accumulated time of occurrence of 487 ns. **c)** The largest deviation observed (3.84 Å) corresponds to a shift in extracellular loop 2 (ECL2), potentially disrupting critical interactions necessary for ligand binding. **d, e)** Comparison of orthosteric pocket sidechain conformations of AI-seeded simulations with the active β2AR PDB 3P0G. **d)** Orthosteric pocket residues align with experimentally resolved active β2AR structures, particularly 3P0G, with an RMSD of 1.59 Å and an accumulated time of occurrence of 321 ns. **e)** The highest observed deviation reaches 3.88 Å. **f)** Distribution of orthosteric pocket clusters per receptor. Orthosteric pocket conformations from AI-seeded MD trajectories (1,200 conformations per receptor) were clustered using DBSCAN. On average, 6 distinct clusters per GPCR were detected, though some receptors exhibit greater variability, with up to 15 clusters. **g)** Intra- and inter-cluster structural variation. To assess structural differences within and between clusters, RMSD values were calculated. The average intra-cluster RMSD is 1.47 Å, indicating high structural similarity within clusters, while the average inter-cluster RMSD is 3.23 Å, suggesting the presence of functionally distinct pocket states. **h)** β3AR conformational diversity shown as a clustering example. The most diverse clusters (1, 2, 3, 4 and 6) are displayed, revealing substantial variability in ECL2 conformations, ranging from coil-like to helical arrangements. Carazolol (β3AR PDB code: 9IJD) is shown as a reference in the pocket of the AI-MD derived clusters. **i, j)** Variation in pocket volume. **i)** Orthosteric pocket volume distributions reveal significant flexibility, ranging from 165 Å³ to 3,504 Å³, with an average of 1,493 Å³. Most receptors maintain pocket volumes within ±28% of their average, but within the same receptor, values can be up to 113.2% higher or 80.5% lower than the receptor’s average. **j)** The Pyroglutamylated RF-amide peptide receptor exhibits extreme pocket flexibility, with its volume shrinking from 2,742 Å³ in cluster 0 to 557 Å³ in cluster 2. **k)** Variation in apolar-to-polar accessible surface area (ASA) ratio. Pocket physicochemical properties vary across GPCRs, influencing ligand binding. The ASA ratio ranges from 0.5 to 15.6, with an average of 1.72, similar to β2AR ASA ratio. CXCR5 has a highly polar pocket (ASA ratio <1), suited for recognizing peptides, whereas FFAR4 has a predominantly hydrophobic pocket (ASA ratio >3), favoring lipophilic ligands such as omega-3 fatty acids. As with pocket volume, most clusters fall within ±27% of the receptor average, though extreme values can be substantially higher or lower.

Remarkably, we found that the sidechain orientations in complexes with antagonists or inverse agonists (19 PDB structures) are recovered with an average RMSD of 1.59 Å (Figure 3a). Among these cases, the best structural recovery achieves an RMSD of 1.47 Å for the β2AR in complex with the inverse agonist carazolol (PDB ID: 6PS0), with an accumulated time of occurrence of 487 ns (8.1%) during the simulation. In this conformation, orthosteric binding pocket residues in the inactive-state MD trajectories closely resembled those in 6PS0 which enables the accommodation of the experimentally resolved ligand without clashes or lost contacts (Figure 3b). In contrast, due to pocket flexibility we also observe largely deviated pocket conformations with a RMSD of 3.84 Å for PDB 6PS0 (Figure 3c). This occurs particularly in the extracellular loop region (i.e., ECL2) which disrupts important interactions necessary for stable ligand recognition (Supplementary Figure 23). A similar trend is observed for the β2AR in complex with agonists (7 PDB structures), with an average RMSD of 1.64 Å (Figure 3a). MD-derived conformations from mAF models closely resemble the orthosteric binding pocket residues (Figure 3d). In contrast, large conformational variations in sidechain orientations, in particular in the loop region (Figure 3e), disturb the binding of the agonist P0G (PubChem CID: 49837874).

In summary, these results indicate that MD simulations starting from AI-predicted receptor states closely resemble pocket conformations observed in experimentally resolved ligand-bound structures, even in the absence of a ligand. The strong alignment between MD-generated conformations and experimentally determined structures suggests that the sampled states are biologically relevant and capture key functional conformations of the receptor. Furthermore, the observed structural plasticity may play a crucial role in ligand recognition and receptor activation, underscoring the potential of AI-seeded MD simulations to provide valuable insights into receptor dynamics and function.

#### Access to millions of structurally diverse GPCR binding site conformations

Understanding the structural flexibility of ligand binding pockets is crucial for effective virtual screening and drug design. By analyzing the conformational landscape of the orthosteric binding pocket, we aim to identify distinct pocket states that could serve as targets for the identification of novel chemotypes. Through MD simulations and clustering approaches, we explore how pocket variability influences ligand binding and receptor function.

In the first step, we clustered the sampled pocket space based on RMSD, obtaining 6 clusters per receptor type on average (Figure 3f). Notably, the number of clusters per system can largely vary from 0 (noise only) to 15 (Source Data 11-15). This suggests that some receptors sample a broader conformational space than others, potentially due to functional differences in their intrinsic flexibility. To assess the consistency and distinctiveness of each cluster, we calculated the intra-cluster RMSD (within-cluster variability) and inter-cluster RMSD (variability between clusters). Notably, the intra-cluster RMSD with an average value of 1.47 Å indicates high structural pocket similarities within clusters (Figure 3g). In contrast, the inter-cluster RMSD reaches an average of 3.23 Å, suggesting substantial structural divergence between clusters (Figure 3g). The relatively high inter-cluster RMSD further supports the existence of distinct functional states, possibly corresponding to ligand-specific binding modes or intermediate conformations along the (in)activation pathway. The existence of distinct states is further supported by computing the overall GPCR backbone intra- and inter-RMSD for each pocket cluster (Supplementary Figure 24).

Structural plasticity of the binding pocket is exemplified by the β3 adrenergic receptor (β3AR), a class A GPCR with therapeutic relevance for overactive bladder, metabolic disorders, and heart failure. AI-seeded molecular dynamics simulations sampled seven distinct pocket clusters, revealing a high degree of structural diversity. Examination of the most diverse clusters (Figure 3h) uncovers substantial conformational variability in the ECL2, which defines the upper boundary of the ligand-binding pocket. Notably, ECL2 adopts conformations ranging from disordered coil states (e.g., cluster 6) to well-defined helical arrangements (e.g., cluster 3). These observations indicate that ECL2 undergoes large-scale dynamic rearrangements in β3AR, with potential implications for ligand recognition and binding. Consistent with this interpretation, ECL2 is unresolved in the available experimentally determined β3AR structures (PDB IDs: 9IJD and 9IJE), likely reflecting its intrinsic flexibility. This behavior is also in line with previous observations showing that ECL2 can interchange between unstructured and structured states within the same receptor, as reported for the related β2AR (unstructured and partially unsolved ECL2: PDB 9CHV and helical arrangement: PDB 2RH1).

Further pocket characterization shows that the observed pocket flexibility goes along with significant variability in the pocket volume (Figure 3i, Source Data 16). On average, the volume of the orthosteric binding pocket was 1493 Å³, though it exhibited significant variability, ranging from 165 Å³ to 3504 Å³ (Figure 3i, inset). For the same GPCR, the variability can be as much as 80.5% lower than the pocket average or up to 113.2% higher, indicating substantial flexibility in pocket size (Figure 3i). An example of this variability can be observed in the pyroglutamylated RF-amide peptide receptor, where cluster 0 exhibits a volume of 2,742 Å³ which collapses to just 557 Å³ in cluster 2 (Figure 3j). Despite this wide dynamic range, 80% of clusters are within ±28% of their average pocket volume, suggesting less exaggerated pocket alterations for the majority of sampled GPCR pockets (Figure 3i).

We also analyzed the apolar-to-polar accessible surface area (ASA) ratio, a key indicator of the pocket’s physicochemical environment that determines the chemical space of ligands able to modulate the receptor (Figure 3k). It is remarkable that pockets exhibited a wide distribution of the apolar/polar ASA ratio, from 0.5 to 15.6, across the different receptor types with an average of 1.72, a value found e.g. for the prototypical β2AR. The apolar/polar ASA ratio enables remarkable inferences on potential ligand preferences across different receptor types. Ratios below 1 indicate highly polar binding pockets, as exemplified by the C-X-C chemokine receptor type 5 (CXCR5), which features a large, solvent-accessible cavity optimized for the recognition of endogenous peptides. CXCR5 plays a critical role in immune cell trafficking and has important implications in autoimmune disorders, cancer, and infectious diseases^26^. In contrast, ASA ratios greater than 3 suggest predominantly hydrophobic pockets, exemplified by the free fatty acid receptor 4 (FFAR4). This receptor is primarily activated by endogenous omega-3 fatty acids, reflecting its lipophilic binding environment. FFAR4 plays a crucial role in metabolic regulation, inflammation, and insulin sensitivity^27^. To quantify how this plasticity is distributed across the receptor, we further computed per-residue sidechain RMSF from the cluster representative structures. Across the GPCRome, this flexibility is concentrated in a structurally meaningful minority of pocket residues (approximately 35% of residues account for 50% of total RMSF, Supplementary Figure 25a,b) which is located predominantly at the ECL2 interface and orthosteric-site periphery and precisely the residues that define the cluster-to-cluster differences exploited for virtual screening (Supplementary Figure 25c). Not surprisingly, variations in pocket plasticity and ASA are closely related to the hydration pattern (water occupancy and H-bond connectivity) of the ligand-binding cavity (Supplementary Note 4, Supplementary Figure 26). We further find that the hydration pattern can serve as a readout for receptor activation state (e.g., the dopamine D2 receptor, Supplementary Figure 27) and deep lipid penetration that reduces pocket hydration almost to zero (GABA_B receptor, Supplementary Figure 28).

Our findings highlight the structural and physicochemical plasticity of the orthosteric binding pocket. The presence of multiple, well-separated conformational clusters demonstrates that MD simulations are an effective approach for capturing a broad ensemble of receptor states, even in the absence of a bound ligand. Importantly, we hypothesize that this intrinsic conformational diversity significantly expands the range of ligand chemotypes that can be recognized by a single receptor beyond what can currently be anticipated from the limited experimentally resolved pocket space per receptor. The entirely sampled pocket space of 12 million pocket conformations (i.e. 30,000 conformations × 402 GPCR types) are made freely accessible for virtual screening studies via GPCRmd.

### Pocket plasticity provides access to new chemical ligand space

Traditional structure-based virtual screening typically relies on static receptor conformations, often derived from a single crystal structure. While this approach has been successful, it overlooks the full flexibility of highly dynamic systems such as GPCRs, potentially leading to missed opportunities in identifying relevant ligands.

To explore the potential of screening into different pocket states of GPCRs, we first used the prototypical β2AR as a model drug-discovery target. The pocket-clustering analysis on the 6 μs of the β2AR results in five distinct clusters (Figure 4a-b), each capturing different conformational states sampled during the simulation (Figure 4c, Supplementary Note 5, Supplementary Figure 29). To evaluate the potential of these different conformational pocket states to identify true β2AR binders, we conducted a computational validation experiment by screening a dataset of 15,732 compounds, comprising both known binders and decoys in a ratio of 1:32, sourced from the DUD-E database^28^. As the MD-sampled binding pockets exhibit marked structural differences when compared among themselves and to our reference structure (PDB ID: 3NY8) (Figure 4d), we anticipate pronounced differences in the retrieved chemical ligand space. Specifically, clusters 1, 2, and 3 expose a larger solvent-exposed pocket entrance compared to cluster 0. Furthermore, we observe a small subpocket only in clusters 0 and 2. Interestingly, this subpocket has been previously shown to be relevant for ligand binding. Extended ligands adopting a U-shaped conformation, such as the salmeterol ligand (PDB ID: 6MXT) (Figure 4d), utilize this subpocket for binding. Notably, while this U-shaped pose fits well within clusters 0 and 2, it leads to steric clashes in clusters 1 and 3. These structural differences in pocket architecture primarily stem from variations in sidechain orientations at the solvent-exposed pocket entrance and/or within the described subpocket (Supplementary Figure 30). To assess how the individual pocket clusters perform in virtual screening, we analyzed the chemical space of the retrieved hits in comparison to the reference structure (3NY8). Specifically, we analysed the top 1% hits, which are typically considered the most active candidates in classical screening programs. Intriguingly, we find that clusters 0 to 3 retrieve a large fraction of active hits (30%, 53%, 57%, and 69%, respectively) that are not identified by the experimentally resolved reference structure (3NY8) (Figure 4e, Supplementary Figure 31). Moreover, the Tanimoto similarity coefficient for the retrieved actives hits in the clusters relative to the reference actives is less than 0.5. Remarkably, this low Tanimoto coefficient underscores the significant chemical diversity among the retrieved hits across different clusters compared to the reference structure (Figure 4f, Supplementary Figure 31).

**Figure 4.**
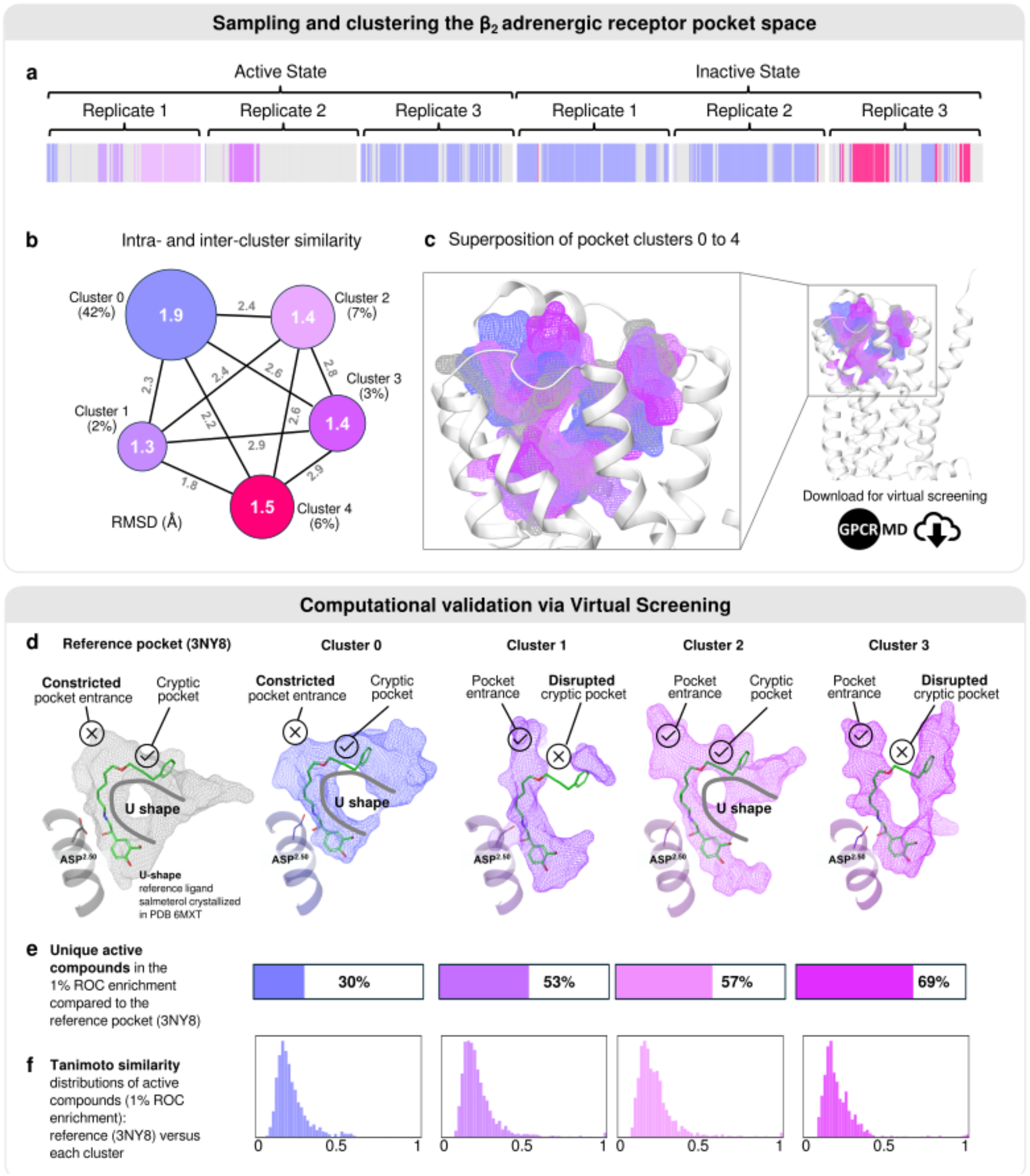
Sampling and clustering the β2 adrenergic receptor (β2AR) pocket space for virtual drug screening. **a)** Conformational clustering of the β2AR orthosteric binding pocket. This clustering was performed across 6 μs of MD simulations, spanning active and inactive receptor states. The color-coded timeline illustrates the dynamic behavior of the orthosteric pocket across three independent MD replicates per state, revealing five distinct clusters (with grey indicating unassigned conformations). **b)** Intra- and inter-cluster structural variation, illustrating five distinct clusters. Cluster 0 (42%) is the most populated and appears across multiple replicates, while clusters 1–4 (2–7%) are predominantly found in specific replicates. Intra-cluster RMSD values indicate high structural similarity within clusters, whereas inter-cluster RMSD values highlight structural divergence between pocket clusters. **c)** Superposition of pocket clusters 0 to 4, illustrating the spatial distribution of pocket conformations. These diverse states offer an expanded target space for virtual screening, capturing receptor flexibility beyond static crystal structures. The clustered pocket conformations are available for download from GPCRmd, enabling their direct use in structure-based virtual screening. **d)** Structural visualization of pocket clusters 0 to 3, highlighting key structural differences among them (note: cluster 4 was discarded for VS due to a collapsed pocket). The reference pocket (PDB: 3NY8) is shown in grey, while the remaining clusters are colored from blue to purple. Mesh surfaces show the volume of the orthosteric pocket cavity, calculated with MDpocket and restricted to the region within 4 Å of the universal ligand (see Methods). In each cluster, we superimpose the crystallized salmeterol ligand (green, PDB: 6MXT), which adopts a U-shaped conformation in this receptor. For each pocket, we indicate whether the entrance is solvent exposed (cluster 1, 2 and 3) or not (reference and cluster 0) and whether a cryptic pocket is formed (reference, cluster 0 and 2) or not (cluster 1 and 3). **e)** Unique active compounds identified within the top 1% ROC enrichment compared to the reference. Across different clusters, from 30% to 69% of the actives retrieved are not found in the reference set at the same enrichment level, enabling exploration of distinct chemical spaces within the same enrichment. **f)** Tanimoto similarity histograms for active compounds retrieved at 1% ROC enrichment between the reference and each cluster. Lower similarity tanimoto coefficients indicate less structural similarity between the two groups.

We next examined whether the function of the retrieved ligands relates to the activation state of the retrieving cluster. Overall, we found no clear association between ligand function (agonist or blocker) and whether a cluster was active-like or inactive-like (Supplementary Table 7). This is consistent with the findings of Lyu et al.^29^, who docked a billion-scale compound library against an active-state cryo-EM structure and an inactive-like AlphaFold2 model of the 5-HT2A receptor. Both screening campaigns yielded agonists and antagonists, with the most potent agonists emerging from the inactive-like model.

We then asked whether the MD-sampled clusters add value beyond the AlphaFold2 (AF2) models used to seed the simulations. Indeed, the mAF-MD clusters perform similarly to or even better than the original AF2 models (Supplementary Figure 31d), and together they retrieve more unique active compounds than the AF2 models alone (Supplementary Figure 31e). To test whether this extends to another receptor, we performed a retrospective screen of the adenosine A2A receptor (A2AAR) using the DUD-E set. Again, the mAF-MD clusters retrieved a large fraction of actives not found by the experimental reference structure, with low chemical similarity to those it did retrieve (Supplementary Figure 32).

These findings highlight the value of alternative pocket conformations in broadening the chemical space of active binders for the GPCR target.

### Nanomolar ligand binders emerge from MD-derived pocket plasticity

To further demonstrate the utility of pocket conformations derived from AI-seeded molecular dynamics (MD) simulations, we performed a real-world screening campaign. As a proof of concept, we screened a focused library of GPCR-like ligands (53,440) against the 5-hydroxytryptamine receptor 1A (5-HT1AR) to determine whether simulation-derived conformational plasticity could uncover ligand-binding opportunities that are not evident from a single static receptor structure. The 5-HT1AR plays a central role in the regulation of anxiety- and depression-related behaviors and is therefore a clinically important therapeutic target for these CNS disorders^30^. Following the sampling and conformational clustering described above for the β2AR (Figure 4a–c), we obtained seven distinct conformational clusters for the 5-HT1AR, which span different receptor activation states (Supplementary Figures 33 and 34). An initial assessment of the conformational plasticity of pocket residues in the 5-HT1AR, quantified as per-residue RMSD, reveals substantially larger conformational flexibility (Figure 5a). Virtual screening against mAF-MD derived pocket conformations reveals substantial structural diversity relative to each other and to the reference experimental structure (PDB ID: 7E2Y). This is reflected in the low hit overlap, with only 10–32% of ligands across all comparisons (Figure 5b). This indicates that many ligands are uniquely identified within mAF–MD conformational clusters and absent from the top-ranked hits of the experimental structure. A key question arising from these observations is whether ligands retrieved exclusively from non-experimental MD-derived conformations represent bona fide 5-HT1AR binders.

**Figure 5.**
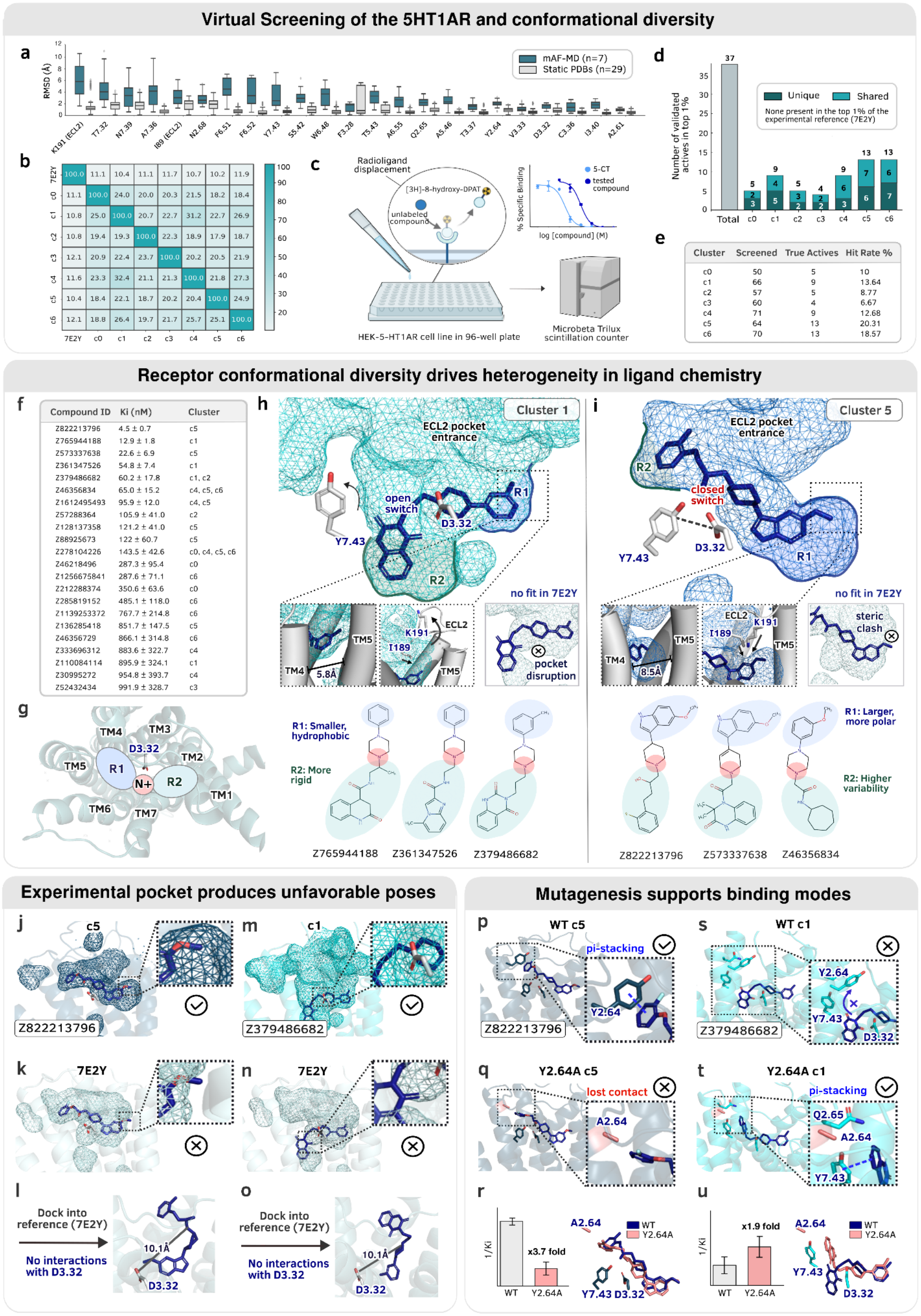
Virtual Screening Results and Experimental Validation for 5-HT1AR. **a)** Binding site flexibility comparison between mAF-MD and experimental structures. Per-residue RMSD values for each set are shown in a boxplot to compare binding-site flexibility between the mAF-MD clusters (teal, n = 7) and all available experimental structures (grey, n = 29). Binding-site residues were defined as the union of residues within 5 Å of co-crystallized ligands and curated to represent key binding-site positions. Structures were pairwise backbone-aligned within each set, and RMSDs of the side chain heavy atoms were calculated per residue. The centre line in the plot represents the median while the box boundaries extend from the first (25%) and third (75%) quartile, representing the interquartile range (IQR). Boxplot whiskers extend to 1.5 × IQR and outliers are represented as circles. Residues are ordered along the x-axis by the average maximum RMSD of both ensembles (highest to lowest). **b)** Pairwise overlap of top 1% docking hits across structures. Values indicate the percentage of shared compounds between consolidated hit sets, showing overall low overlap across comparisons (10-32%). Overlap between mAF-MD clusters and the experimental structure (7E2Y) is lowest, averaging approximately 11%, while overlap among mAF-MD clusters spans a broader range (17.9-32.4%). Because consolidated hit sets are not identical in size, overlap percentages depend on the direction of comparison, resulting in a non-symmetric matrix. **c)** Schematic representation of radioligand binding assays methodology employed for calculating the affinity of the compounds (see Methods section). Binding affinity was determined by competitive displacement of the radioligand [³H]-8-OH-DPAT. Representative concentration-dependent displacement curves are shown for the top hit compound (dark blue) in comparison with the reference ligand 5-carboxytryptamine (5-CT, light blue). Illustration was made using BioRender. **d)** Distribution of validated actives across clusters (c0-c6) in mAF-MD top 1%. Single grey bar (left) shows total number of actives (Kᵢ < 10 μM), none of which were present in the top 1% of the experimental reference structure (PDB ID: 7E2Y). Stacked bars indicate the number of unique actives per cluster (dark teal) and actives shared across clusters (light teal), with the total count displayed above each bar. **e)** Hit rates per mAF-MD cluster. Hit rate per cluster is calculated as the number of true actives (Kᵢ < 10 μM) found in the top 1% of that cluster divided by total compounds screened against that cluster. **f)** Validated active compounds identified exclusively in mAF-MD top 1% hits. Table of 22 nanomolar binders (Ki < 1 μM) sorted by ascending affinity that were retrieved as top 1% hits from mAF-MD clusters but absent from the experimental structure (7E2Y) top 1%. Compound IDs, Ki values (mean ± SD), and source cluster(s) are shown. Multiple cluster annotations indicate retrieval from more than one conformation. Hits span all seven clusters (c0-c6). **g)** General ligand binding model in the 5-HT1AR orthosteric pocket. Schematic representation of the orthosteric binding pocket showing transmembrane helices (TM1-TM7) and a generalized ligand binding model. The central protonated nitrogen (N+) forms a critical salt bridge with D³·³². R1 denotes the portion of the ligand extending toward the TM4-TM5-TM6 region, while R2 represents the portion oriented toward TM1-TM7-TM2. **h)** Cluster 1 pocket architecture, binding mode, and chemistry of top hits. Top: Overview of the cluster 1 binding pocket featuring the D³·³² and Y⁷·⁴³ open switch configuration that enables pocket extension toward the sodium binding site (mesh represents the pocket volume of the specific conformation generated in PyMOL). The compound Z379486682 (Ki = 60.2 ± 17.8) is shown with its protonated nitrogen forming a salt bridge with D³·³², the R1 substituent extending into the TM4-TM5-TM6 region, and the R2 group occupying the deep, accessible subpocket in the TM1-TM7-TM2 region. Middle: Zoomed views of key structural determinants (dotted boxes). Left: Close TM4 and TM5 arrangement (5.8Å Cα distance between S⁵·⁴² and I⁴·⁵⁶) restricting lateral R1 expansion. Center: ECL2 residues K191 (upward orientation) and I189 (close to ligand) create a hydrophobic R1 environment. Right: Ligand overlay in the experimental reference structure (PDB ID: 7E2Y) illustrating pocket disruption and lack of fit. Bottom: Chemical structures of the top three cluster 1 hits by affinity: Z765944188 (Ki = 12.9 ± 1.8 nM), Z361347526 (Ki = 54.8 ± 7.4 nM), and Z379486682 (Ki = 60.2 ± 17.8 nM). All three exhibit smaller, hydrophobic R1 groups (light blue) that fit the more hydrophobic and constrained R1 subpocket and rigid R2 substituents (light green) that extend into the subpocket created by the open switch configuration. Protonated amine groups are highlighted in red. **i)** Cluster 5 pocket architecture, binding mode and chemistry of top hits. Top: Overview of the cluster 5 binding pocket featuring the D³·³² and Y⁷·⁴³ closed switch configuration that restricts pocket extension toward the sodium binding site (mesh represents the pocket volume of the specific conformation generated in PyMOL). The top-ranked compound Z822213796 (Ki = 4.5 ± 0.7 nM) is shown with its protonated nitrogen forming a salt bridge with D³·³², the R1 substituent extending into the TM4-TM5-TM6 region, and the R2 group occupying a shallower subpocket in the TM1-TM7-TM2 region positioned above the closed switch. Middle: Zoomed views of key structural determinants (dotted boxes). Left: Greater separation between TM4 and TM5 (8.5 Å Cα distance between S⁵·⁴² and I⁴·⁵⁶) allowing lateral R1 expansion. Center: ECL2 residues K191 (oriented downward into R1) and I189 (also facing downward but more distant from the ligand than in cluster 1) create a more polar R1 environment. Right: Ligand overlay in the experimental reference structure (PDB ID: 7E2Y) illustrating steric clash and lack of fit. Bottom: Chemical structures of the top three cluster 5 hits by affinity: Z822213796 (Ki = 4.5 ± 0.7 nM), Z573337638 (Ki = 22.6 ± 6.9 nM), and Z46356834 (Ki = 65.0 ± 15.2 nM). All three exhibit larger, more polar R1 groups (light blue) that fill the expanded R1 subpocket and more diverse R2 substituents (light green) with higher conformational variability that occupy the upper R2 subpocket created by the closed switch configuration, positioning above the switch toward TM1, TM2, and TM7. Protonated amine groups are highlighted in red. **j–l)** Cluster 5 top hit Z822213796 binding mode cannot be reproduced in the experimental structure. **j)** Successful binding pose in cluster 5 (c5) structure with the compound (dark blue sticks) well accommodated within the cluster 5 pocket (dark blue mesh) and interacting with D³·³². Inset shows proper fit toward TM5 (checkmark). k) Transferring the cluster 5 pose to experimental structure 7E2Y results in steric clashes with the narrower pocket geometry (pale cyan mesh). Inset shows steric clash (X). l) Direct docking into experimental structure 7E2Y yields an unfavorable pose with the compound positioned 10.1 Å from D³·³², unable to form key interactions. (Meshes in panels j–k represent binding pocket volumes generated in PyMOL.) **m–o)** Cluster 1 hit Z379486682 binding mode cannot be reproduced in the experimental structure. **m)** Successful binding pose in cluster 1 (c1) structure with the compound (dark blue sticks) well accommodated within the cluster 1 pocket (cyan mesh) exploiting the open switch configuration and interacting with D³·³². Inset shows proper fit (checkmark). **n)** Transferring the cluster 1 pose to experimental structure 7E2Y results in steric clashes as the closed switch disrupts the pocket geometry (pale cyan mesh). Inset shows steric clash (X). **o)** Direct docking into experimental structure 7E2Y yields an unfavorable pose with the compound positioned 10.1 Å from D³·³², unable to form key interactions. (Meshes in panels m–n represent binding pocket volumes generated in PyMOL.) **p–r)** Mutagenesis supports cluster 5 binding mode for Z822213796. **p)** Wild-type (WT) cluster 5 (c5) structure with Z822213796. Inset shows key pi-stacking interaction between the ligand and Y²·⁶⁴ (checkmark). **q)** Y²·⁶⁴A mutant c5 structure showing Z822213796 losing its pi-stacking contact with A²·⁶⁴ (X) **r)** Experimental and structural evaluation of the Y²·⁶⁴A mutation in c5. Left: Bar plot showing relative experimental binding affinity (1/Ki) for WT (grey) and Y²·⁶⁴A mutant (salmon), displaying a 3.7-fold reduction in affinity (detailed in Supplementary Table 8). Right: Structural overlay of predicted Z822213796 binding poses in WT (dark blue) and Y²·⁶⁴A (salmon) models around A²·⁶⁴, Y⁷·⁴³, and D³·³². **s–u)** Mutagenesis supports cluster 1 binding mode for Z379486682. **s)** Wild-type (WT) cluster 1 (c1) structure with Z379486682. Inset shows no contact with aromatic residues Y²·⁶⁴, Y⁷·⁴³ due to the inability of the ligand to extend upward toward them (X) **t)** Y²·⁶⁴A mutant c1 structure where alanine substitution relieves steric hindrance, allowing the ligand to extend upward and establish a favorable pi-stacking interaction with Y⁷·⁴³. **u)** Experimental and structural evaluation of the Y²·⁶⁴A mutation in c1. Left: Bar plot showing relative experimental binding affinity (1/Ki) for WT (grey) and Y²·⁶⁴A mutant (salmon), displaying a 1.9-fold increase in affinity (detailed in Supplementary Table 8). Right: Structural overlay of predicted Z379486682 binding poses in WT (dark blue) and Y²·⁶⁴A (salmon) models around A²·⁶⁴, Y⁷·⁴³, and D³·³².

To directly test the functional relevance of MD-derived conformational diversity, we selected a subset of top 1% hits for each conformational cluster after visual inspection and subjected them to radioligand binding assays (Figure 5c). None of the selected compounds ranked among the top 1% of hits obtained using the experimental structure (PDB ID: 7E2Y). Remarkably, of the 220 compounds tested, 37 exhibited binding affinities below 10 µM (Figure 5d), demonstrating that MD-derived conformations uncover binding-competent pocket conformations that are inaccessible to static experimental models.

Moreover, several ligands were uniquely associated with individual conformational clusters and were not retrieved using alternative cluster conformations, highlighting the additional specificity encoded by distinct pocket states (Figure 5d). Furthermore, our results reveal that clusters display distinct retrieval efficiencies, with clusters 5 and 6 showing the highest hit rates (20.31% and 18.57%, respectively; Figure 5e). However, high hit rates for specific cluster conformations are difficult to generalize as they depend on the chemical space and composition of the screened library.

Remarkably, among our hits, we retrieved several candidates with binding affinities in the nanomolar range (< 1 µM, Figure 5f). Overall, such 5-HT1AR binders are characterized by a positively charged nitrogen which forms the critical salt bridge with D³·³². Often this nitrogen is located in a 6-membered saturated ring (e.g. piperidin or piperazine ring). From there fragment 1 (R1) extends into the canonical subpocket between TM3, TM4, TM5 and TM6 whereas the second fragment (R2) is directed toward TM2, TM1 and TM7 (Figure 5g).

Structural inspection of representative binding complexes demonstrates that pocket conformation directly shapes the retrieved ligand chemical space. Substantial structural differences are observed between the pockets of cluster 1 and 5. Cluster 1 features a smaller, more hydrophobic subpocket resulting from tighter helical packing, which limits pocket extension toward TM4 and TM5. This is reflected by a shorter I167^4.56^–S199^5.42×43^ distance compared with cluster 5 (5.8 Å vs 8.5 Å; Figure 5h). In addition, ECL2 adopts a conformation that increases pocket hydrophobicity, with I189^ECL2^ oriented toward the binding cavity, while the polar K191^ECL2^ is exposed to the extracellular solvent. In contrast, cluster 5 displays a more open subpocket that extends toward TM4 and TM5 due to a TM4–TM5 helical opening (Figure 5i). An alternative ECL2 conformation reorients the polar K191^ECL2^ toward the binding pocket, reinforcing the polar environment established by TM5 residues S^5.42^ and S^5.46^. These structural differences are reflected in the retrieved ligands: cluster 1 preferentially accommodates smaller, less polar R1 fragments, whereas the more open and polar subpocket of cluster 5 allows binding of larger and more polar R1 moieties.

We also observe differences between clusters 1 and 5 at the subpocket accommodating the R2 fragment. A conserved switch in aminergic GPCRs, formed by the D^3.32^–Y^7.43^ interaction, is closed in cluster 5 but open in cluster 1, providing access to an additional subpocket below D^3.32^ (Figure 5h versus 5i). Opening of this switch has been observed in MD simulations previously for aminergic GPCRs^31^, but is only rarely seen in experimentally solved structures. One example is the κ-opioid receptor, where the antagonist JDTic intercalates between D^3.32^ and Y^7.43^, preventing hydrogen bond formation (PDB 4DJH, Supplementary Figure 35a)^32^. As a final note, this open-switch conformation may not necessarily represent the dominant binding state and may coexist with alternative states. If so, our results suggest that even less populated conformational states can play a relevant role in ligand recognition.

Chemically, the subpocket that becomes accessible by the opening of the D^3.32^–Y^7.43^ switch, accommodates relatively rigid aromatic R2 fragments in cluster 1, enabling nanomolar-affinity ligands to pack tightly against W^6.48^ (Supplementary Figure 35b). There are structural examples showing that ligands can extend from the orthosteric pocket into this subpocket, enabling interactions with W^6.48^ in class A GPCRs, such as the leukotriene B4 receptor (PDB ID: 5X33, Supplementary Figure 35c)^33^. In contrast, cluster 5 lacks this subpocket accessibility due to the closed D^3.32^–Y^7.43^ switch (Figure 5i) and instead positions its R2 fragment toward the more open and flexible extracellular pocket opening, allowing greater chemical diversity, including mono- or bicyclic aromatics and other moieties. Comparing the experimentally measured affinities of ligands retrieved from clusters with an open or closed switch, we see no clear tendency for the switch state to influence binding affinity. This is consistent with the literature, which indicates that the effect may depend on the receptor and the ligand. For instance, breaking the interaction with a Y7.43F mutation has no effect on agonist or antagonist binding at the 5-HT7 receptor^34^ and only a minor effect on eticlopride affinity at the D3R^35^. In contrast, a Y7.43F mutation substantially reduces ligand binding affinity at the 5-HT4 receptor for some chemotypes^36^.

Overall, the observed chemical features reveal informative trends for the identified candidates with nanomolar affinity and underscore the role of pocket conformation in shaping the retrieved ligand chemical diversity.

Importantly, structural inspection of the docking poses of the top two 5-HT1AR binders also provides illustrative examples as to why these compounds are not retrieved as top-ranked hits in the experimental reference structure (PDB ID: 7E2Y). For instance, the nanomolar-affinity binder Z822213796 (4.5 ± 0.7 nM) adopts an extended ligand conformation that is well accommodated within mAF-MD derived cluster 5 to form the essential salt bridge with D³·³² (Figure 5j). In contrast, this extended pose would lead to steric clashes in the experimental reference structure (Figure 5k). Interestingly, when docked into the experimental reference structure (PDB ID: 7E2Y), Z822213796 adopts an alternative pose to avoid these clashes that is unable to form the ionic interactions with D³·³² (Figure 5l). The lack of this energetically favorable electrostatic interaction likely explains its absence from the top-ranked hits in virtual screening. A similar scenario is observed for Z379486682 (60.2 ± 17.8 nM) which adopts an extended conformation in MD-derived conformational cluster 1 by exploiting the previously described subpocket below D³·³² (Figure 5m). In contrast, this subpocket is not accessible in the static experimental structure (Figure 5n). As a result, docking into the experimental structure results in an alternative pose that is not able to form the critical D³·³² ionic interaction (Figure 5o). Overall, the observed clashes among top-ranked binders suggest that the pocket conformation of the reference structure is not well suited to accommodate the retrieved candidates with favorable interactions. To rule out the possibility that this result reflects a scoring-function artifact, we validated the findings using two independent docking platforms (AutoDock^37^ and Glide^38^; see Methods), which consistently reproduced the same outcome.

We also performed site-directed mutagenesis to provide evidence for the proposed binding modes in cluster 1 and cluster 5, which differ in ligand binding orientation due to the open/closed D^3.32^-Y^7.43^ switch. For cluster 5, the ligand (e.g., Z822213796) extends to the upper pocket towards TM2 due to the closed D^3.32^-Y^7.43^ switch where it engages in pi-stacking with Y^2.64^(Figure 5p). Of note, this interaction is lost in the Y^2.64^A mutant (Figure 5q–r), which is confirmed in our *in vitro* studies showing a 3.7-fold reduction in affinity (Supplementary Table 8). For cluster 1, the ligand (e.g., Z379486682) adopts a more deeply inserted docking pose in the wild-type 5-HT1AR owing to the open D^3.32^-Y^7.43^ switch - a ligand binding pose that does not reach Y^2.64^ (Figure 5s). Interestingly, when docking Z379486682 into the Y^2.64^A mutant, the compound changes its pose. It places its bicyclic ring toward TM2, into the space freed by the removal of the bulky Y^2.64^ side chain where it engages in pi-stacking with Y7.43 (Figure 5t–u). This suggests that a Y^2.64^A mutant should maintain or even improve binding affinity, in contrast to cluster 5 compound Z822213796. This is, in fact, supported by our *in vitro* data: Y^2.64^A increases the affinity of Z379486682 1.9-fold (Supplementary Table 8).

Altogether, our results demonstrate that nanomolar affinity binders can be retrieved by docking into AI-seeded MD-derived pocket conformations, which would be potentially missed if a VS campaign was conducted using the experimental structure alone. Interestingly, although this GPCR-focused library (53,440 compounds) is modest in size compared with billion-scale libraries, 7 of the 37 experimentally confirmed actives (Ki < 10 µM), including the 12.9 nM binder Z765944188, have a Tanimoto similarity below 0.35 to known 5-HT1AR ligands (Supplementary Figure 36), indicating that they occupy structurally distinct chemical space. These findings show that AI-seeded MD ensembles can identify structurally novel, high-affinity ligands even from comparatively small libraries, suggesting that this capability could be further amplified when applied at billion-compound scale.

### Accelerating drug discovery via the GPCR pocket atlas

To facilitate the exploration of conformational variability of the primary binding pocket in the upper transmembrane bundle for virtual screening and other drug discovery programs, we developed a conformational pocket atlas (Figure 6a-d). This resource allows users to browse and analyze clustered conformations derived from the MD simulations of the complete dataset presented in this project, encompassing all major receptor classes and families (https://www.gpcrmd.org/ai-pocketspace/).

**Figure 6.**
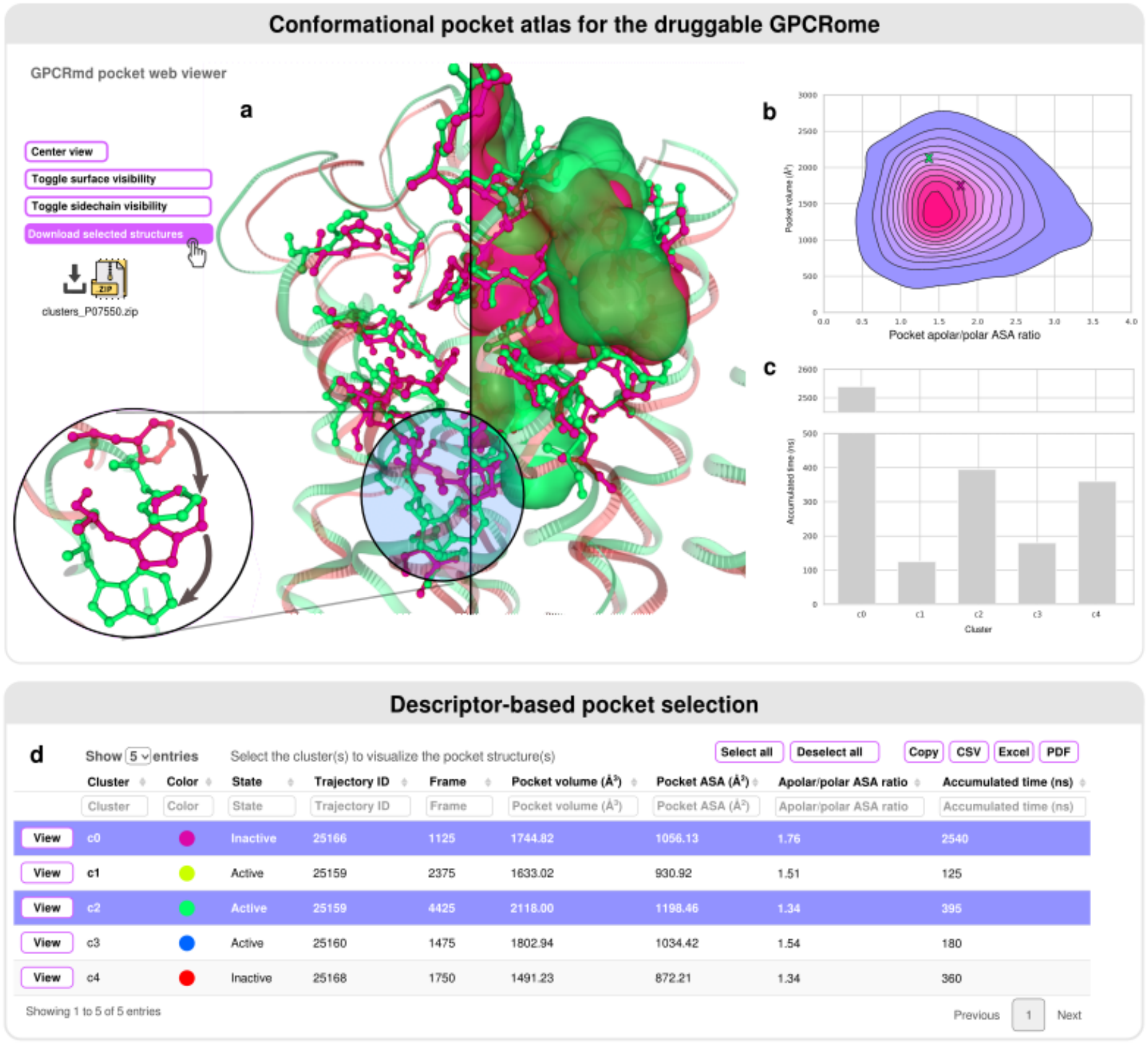
Online streaming of the GPCR pocket space - the GPCR pocket atlas web tool. a) Visualization of clustered conformations. Upon receptor selection, the diverse pocket cluster can be visualized, where representative frames are aligned based on the orthosteric pocket to highlight conformational differences. For instance, sidechain rotations of phenylalanine and tryptophan can be clearly distinguished in the example shown. The viewer includes tools to toggle orthosteric pocket surfaces, show/hide sidechains, and download conformations and pocket volumes for further analysis. **b)** Distribution of selected conformations across the GPCRome pocket atlas. Selected conformations are mapped on the complete pocket atlas, based on pocket volume and the apolar/polar accessible surface area (ASA) ratio. **c)** Clusters accumulated time. A bar plot displays the total simulation time for the appearance of each cluster during the production runs, allowing a comparison of their relative prevalence. **d)** Descriptor-based selection of a pocket cluster. Pocket clusters can be selected based on a range of descriptors, including pocket volume, ASA, apolar/polar ASA ratio, and total simulation time. For each selected cluster, the representative structure, defined as the cluster center, is visualized in the GPCRmd pocket viewer. Each cluster is annotated with associated metadata, including the receptor state (active or inactive), trajectory ID (source simulation), and frame (specific snapshot index). In this example, we illustrate the clustered conformations for the β2 adrenergic receptor. The pocket web tool is available at https://www.gpcrmd.org/ai-pocketspace/.

Upon selecting a receptor, users can visualize representative conformations directly in the GPCRmd pocket viewer (Figure 6a), where structures are aligned to enable direct comparison of pocket geometries and sidechain orientations. Interactive controls allow toggling of pocket surfaces, sidechain visibility, and downloading of selected structures and descriptors. To contextualize the selected conformations within the broader conformational space, they are projected onto a 2D density map (Figure 6b), which plots all conformations across the druggable GPCRome based on their pocket volume and apolar/polar ASA ratio. This global view highlights the diversity of pocket shapes sampled across the GPCRome. Finally, a bar plot summarizes the cumulative simulation time associated with each cluster (Figure 6c), offering insight into their relative stability and prevalence during the MD simulations. Importantly, the user can select pocket clusters for each receptor type based on specific pocket descriptors, including pocket volume, accessible surface area (ASA), hydrophobicity density, apolar/polar ASA ratio, appearance time during simulation, among others (Figure 6d).

Given the vast unexplored diversity of pocket conformations across the GPCRome, this resource holds significant potential to uncover novel chemical space and guide the discovery of innovative ligands for a broad range of GPCR targets.

## Discussion

Our study tackles a fundamental gap in GPCR drug discovery by addressing major limitations: the limited structural coverage of the human GPCRome and the lack of insights into their functional plasticity, specifically of drug binding sites. By exploiting AI-seeded multistate simulations combined with exascale computing, we address this gap and provide structural dynamics data for the druggable GPCRome with over 12 million conformational snapshots totaling more than 2.4 milliseconds of cumulative simulation time (each receptor type is represented with 6 μs) (Figure 1). Considering the currently available number of structural GPCR snapshots (i.e., ∼1700 PDB structures), we are increasing the amount of structural information for the druggable GPCRome by four orders of magnitude. Within this broad conformational space, we capture snapshots of classical closed (TM2-TM6 distance ∼ 12.5 Å) and open (TM2-TM6 distance ∼ 18 Å) that are similar to experimentally solved structures in terms of core opening (e.g. inactive (PDB ID: 2RH1) or active β2AR (PDB ID: 3SN6)).

Remarkably, this conformational space is corroborated by a previously unresolved GPCR, the orphan receptor GPR32, which was solved in this work (Figure 2). Importantly, this newly resolved structure reinforces that MD simulations initiated from mAF-derived states explore physiologically relevant conformations at multiple levels, including the extracellular loop regions, the ligand-binding site, a lateral entrance gate, the G protein binding interface, and intracellular loop architecture. Even more compelling, we identify a state-dependent site that mediates allosteric lipid effects, consistently observed in both cryo-EM and MD simulations and validated by site-directed mutagenesis. Additionally, the GPCRome MD dataset aids in GPCR de-orphanization and understanding functional mechanisms. Although the experimental GPR32 structure only displayed a lateral pocket entry, the structural similarity to peptide receptors, the capability of an extracellular pocket opening and the ability to undergo ultra-open states (a feature characteristic of peptide receptors as seen from the whole dataset analysis), point to GPR32 as a peptide receptor. The identified allosteric pocket above ICL2 could potentially be a site for the proposed regulation of the lipid mediator Resolvin D1.

Moreover, the simulations reveal a broad space of ultra-open conformations, with distinct family- and class-level propensities (Supplementary Figure 11). Our results suggest that such core openings larger than the canonical G protein bound state are accessible through substantial TM6 flexibility around the dominant active state, which is in line with experimental evidence from cryo-EM, DEER and single-molecule FRET (Supplementary Note 2). We also anticipate that binding partners, such as nanobodies or small-molecule modulators, can stabilize these conformations (Supplementary Note 2).

The size and duration of intracellular receptor core opening appear to have important functional implications. On the one hand, core size plays a critical role in G protein selectivity: larger intracellular openings are particularly well-suited to accommodate the bulky C-terminal α5 helix of Gα_S_ proteins. Such structural features likely contribute to the preferential coupling of class B1 receptors to G_S_ over G_i_, as the smaller G_i_ C-terminus is less compatible with the expanded pocket^39,40^. On the other hand, increased core opening may facilitate sustained signaling, as observed in receptors like the glucagon receptor in contrast to class A GPCRs^39,40^. A more open core might also result in slower guanine nucleotide exchange factor activity, resulting in delayed GDP release and GTP binding on the G protein as suggested for class B1 receptors. This kinetic difference likely contributes to the distinct temporal signaling profiles observed in class B1 versus class A receptors^39^.

Most importantly, the majority of conformations within the sampled 12-million space has never been observed experimentally, representing an uncharted conformational landscape with unknown functional relevance. Such receptor conformations could enable the binding of alternative interaction partners, potentially mediating signaling properties of GPCRs that remain largely understudied. In fact, recent studies mapping the GPCR interactome^41,42^ reveal a vast diversity of potential partners. It is plausible that many of these partners recognize distinct receptor conformations to exert their specific regulatory effects which is the focus of our ongoing work. In this respect, the central hallmark of this work is that the breadth and diversity of the sampled conformational space can be systematically exploited to support actionable structure-based drug discovery:

First, we demonstrate that AI-seeded MDs are capable of sampling functionally relevant pocket conformations even in the absence of an orthosteric ligand that overlap with structurally resolved pockets as exemplified for the β2AR (Figure 3). This capability is particularly impactful for receptors that have not yet been experimentally resolved, which constitute approximately 45% of our dataset. For these understudied receptors, our simulations offer the first dynamic and structural insights into how their ligand binding pockets behave, opening the door to exploring their pharmacological potential.

Second, beyond sampling structurally resolved pocket conformations, our analysis highlights the remarkable plasticity of the GPCR binding pockets, evidenced by substantial variations in pocket volume and physicochemical properties such as the apolar-to-polar accessible surface area across the simulation trajectories. This plasticity is not only a reflection of intrinsic receptor flexibility but can also unveil transient binding sites (so-called cryptic pockets) inaccessible in static experimental structures^11^. This is, for instance, evidenced in the prototypical GPCR β2AR, where our MD-driven clustering analysis reveals a subpocket that is accessible only in specific conformational states (clusters 0 and 2, Figure 4d). We find that such pockets emerge during specific conformational transitions, particularly in flexible loop regions and at the orthosteric site entrance. By systematically sampling this phenomenon across the druggable GPCRome, our dataset provides an invaluable resource for exploiting the flexibility of ligand binding pockets in drug discovery efforts.

Third, we demonstrate the value of the pocket conformational space sampled by AI-seeded MD simulations in expanding the chemical ligand space accessible to structure-based screening. Specifically, we show that conformational flexibility reshapes the orthosteric pocket of the β2AR, including the emergence and disappearance of cryptic subpockets, thereby enabling recognition of alternative ligands that are not accommodated by the experimental structure (Figure 4). However, we found no clear relationship between ligand function (agonist or antagonist) and the active-like or inactive-like character of the retrieving cluster (Supplementary Table 7). Hence, docking into receptor-only conformations does not by itself distinguish ligands with different functional profiles in our study. These findings highlight the need for additional approaches, such as extended or biased MD simulations of ligand–receptor complexes, followed by an analysis of the ligand-stabilized conformational states, to better infer their function.

Fourth, the direct retrieval of nanomolar binders from AI-MD derived pocket conformations in a real-world virtual screening against the 5HT1AR, further demonstrates the value of the sampled GPCRome pocket space that is largely untapped in drug discovery. Four key lessons emerge: (i) Binders with nanomolar affinities can originate from non-experimental AI-seeded MD derived conformations and remain undetected when screening experimental structures alone (Figure 5); (ii) ligand recognition can be highly cluster-specific (Figure 5d,f); (iii) hit rates vary markedly across conformational clusters (6% to 20%) (Figure 5e), and (iv) screening alternative pocket states can increase binder recovery by more than 10% in the most favorable scenario.

Fifth, our findings highlight a broader principle: incorporating receptor dynamics into virtual screening pipelines can advance structure-based drug discovery^43,44^. Here, we show that ensemble docking against AI-seeded MD-sampled conformations retrieves structural opportunities missed by static structures alone. This increased structural diversity in hit retrieval can come at the cost of an ‘apparent’ hit enrichment loss compared to the experimental reference structure as seen in our own DUD-E benchmarking of the β2AR (Supplementary Figure 31a). However, this comparison should be interpreted with caution, as benchmark ligand databases may themselves be biased toward chemotypes suited to experimental structures, which can substantially affect apparent hit rates^28,45,46^. This reflects a broader distinction between retrospective and prospective screening. Non-experimental structures typically underperform in retrospective benchmarks (for example, AlphaFold2 models show lower docking pose accuracy than experimental structures^47^) yet show clear prospective value. For instance, prospective screens against unrefined AlphaFold2 models yielded high hit rates and potent hits with distinct chemotypes, including a nanomolar serotonin 2A receptor agonist whose cryo-EM structure confirmed the predicted pose^29^. Similarly, a screen of 16 million compounds to models of the trace amine-associated receptor 1 found that the AlphaFold screen yielded a more than twofold higher hit rate (60%) than the homology model and discovered the most potent agonists^48^.Our own prospective 5-HT1AR screen follows this pattern, identifying high-affinity binders uniquely prioritized by individual pocket conformations.

Furthermore, lower docking performance for certain receptor conformations has also been attributed to low-population states of limited physiological relevance, including unstable or transient conformations. This has motivated population-weighted scoring approaches, in which ligands binding to less-populated conformations are penalized^49,50^. However, this strategy might not be straightforwardly applicable to GPCRs, because sparsely populated states in the apo conformational ensemble can still be functionally important for ligand binding and modulation; for example, the active β2AR state has been reported to represent only ∼0.5% of the apo receptor ensemble^51^. Penalizing such states based solely on their population in the apo receptor conformational landscape could confuse physiologically relevant rare states with unphysical noise, while also biasing screening toward known chemotypes that target dominant conformations. We therefore propose two complementary strategies: (a) population-weighting can reduce decoy retrieval^49,50^, but risks missing binders to conformations that are rare under the modeled condition, and (b) alternatively, screening conformations selected based on accumulated simulation time in MD (without population-weighting) can provide access to greater ligand diversity, including binders to states whose physiological relevance has not yet been characterized, while accepting a modest increase in decoys.

Despite the general agreement with experiment, we would also like to acknowledge several limitations of our computational approach. These include the trimming, when necessary, of regions that were poorly predicted by AlphaFold, typically corresponding to intrinsically disordered regions. In addition, post-translational modifications and receptor dimerization were not included, although both can influence receptor structure and dynamics. Finally, despite the large-scale sampling of the conformational landscape of the 3D GPCRome, the sampled space is not fully converged. Nevertheless, we observe substantial conformational overlap between sampled ensembles starting from inactive and active receptor conformations. This is illustrated qualitatively at the whole-GPCRome level (Fig. 1i,j) and quantitatively, with time-resolved evidence of convergence (Supplementary Note 3, Supplementary Figure 17e to f). Specifically, we see that a substantial fraction of systems starting in one core state reach the fully opposite state within the simulated timescale (9.7% closed-to-open, 8.6% open-to-closed), and that inactive- and active-seeded ensembles drift toward each other over simulated time rather than diverging. Together, this indicates that our AI-seeded MD ensembles constitute overlapping, interconverting populations rather than two isolated, non-communicating basins.

As a final note, beyond the implications of our work for drug discovery, we highlight the broader value of large-scale, homogeneous, and curated MD datasets such as ours for advancing data-driven potential energy models and structure prediction frameworks. The power of incorporating time-resolved configurational data into AI-driven modeling is exemplified by its recent integration into Boltz2, a model capable of jointly predicting folding and co-folding of proteins, nucleic acids, and small-molecule ligands, as well as estimating ligand-binding affinities^52^. In addition, our approach is complementary to recent AI-driven strategies for sampling alternative GPCR conformations directly from sequence, such as MSA-depth-subsampled AlphaFold2 predictions^53^ and MSA-clustering methods^54^, which generate discrete static structures without an explicit time dimension. However, their reliance on target-specific tuning, which in practice depends on known experimental states for calibration and validation, currently limits their applicability at GPCRome scale, particularly for orphan and understudied receptors. By contrast, AI-GPCRmd combines AI-seeded starting states with time-resolved, physics-based MD, applicable at GPCRome scale including receptors without experimental structures. We anticipate that datasets of this kind will, in turn, help train and benchmark the next generation of generative, ML-based conformational ensemble predictors^52^. This is a rapidly evolving field, and we expect further advances in AI-based ensemble prediction to complement our approach.

Another important direction to obtain population-weighted, energy-landscape-informed descriptions of GPCR dynamics is also to pair MD with complementary experimental biophysical data. This has recently been demonstrated for a membrane ion channel by integrating AI-generated conformational sampling with small-angle scattering data against independently derived free-energy landscapes^55^, and for GPCRs directly through strategies that combine EPR/DEER^16,56^ or NMR with MD-sampled conformations^57^. Extending this principle to the present resource represents a natural direction for future work.

In summary, our work provides an unprecedented, structurally rich, and highly diverse view of the druggable GPCRome, encompassing millions of receptor conformations that capture both known and previously hidden facets of GPCR conformational dynamics. The vast majority of this conformational space has not yet been observed experimentally and is unlikely to be readily accessible through experimental approaches in the near future. Through real-world case studies, we demonstrate the tangible potential of this dataset to advance GPCR drug discovery by uncovering binding-competent pocket states and ligand opportunities that remain invisible when relying on the limited set of experimental structures alone. By making this resource freely available through GPCRmd (www.gpcrmd.org), we aim to empower the community to explore new frontiers in GPCR biology, structure-based drug discovery, and the rational design of next-generation therapeutics.

## Methods

### Receptor selection, curation and system set-up

#### Receptor selection, curation and validation

Structure models were obtained from GPCRdb (download date: February 2023), which provides state-specific GPCR models generated with the AlphaFold-MultiState (mAF) protocol^4^. In a benchmark^4^, this protocol outperformed standard AlphaFold2, template-based modeling and RoseTTAFold multistate modeling, giving the most accurate active-state GPCR models. All available mAF models for human GPCRs were manually inspected in both the active and inactive state; receptors for which either state displayed a structural anomaly or misfolding (e.g., a collapsed or non-canonical transmembrane fold) were excluded from the dataset. This yielded a final curated set of 402 receptors, each retained as a matched active/inactive pair (804 structures total), used to seed the MD simulations below. Receptor models were then trimmed with an automated, pLDDT-based protocol applied uniformly to all receptors. Intrinsically disordered segments and low-confidence extended N-/C-terminal regions were removed, and extended extracellular domains were retained or removed after manual inspection on a case-by-case basis. All systems are apo and do not represent post-cleavage states (see “Structure curation” in Supplementary Note 1). This selection represents the conventionally defined, druggable non-olfactory GPCRome. Future expansions will also incorporate olfactory receptors as their therapeutic relevance continues to emerge.

### System preparation for MD simulation

After receptor trimming, systems were prepared for simulation using a modified version of the GPCRmd automatic build protocol^11^. Receptors were oriented in the membrane using PPM 2.0^58^, and protonation states were assigned using PROPKA^59^ pKa predictions within the *proteinPrepare* function of HTMD (ver. 2.0.6) at pH 7.0^60^. Additional manual protonation adjustments were applied: ASP^2.50^ was deprotonated in inactive class A receptors and protonated in active ones, HIS^6.52^ and HIS^7.43^ in adenosine receptors were set to ε (HIE) and δ (HID), respectively, ASP^3.32^ in adrenergic receptors was deprotonated, and ionized CYS and TYR residues (CYM and TYM) were neutralized. The assigned protonation state of each titratable residue is stored in the system files of every simulation and can be inspected and downloaded from GPCRmd (www.gpcrmd.org). Protonation states were kept fixed during the simulations (no constant-pH sampling). Internal water molecules were incorporated using HOMOLWAT^61^, and the system was solvated with the TIP3P water model. A POPC lipid bilayer was added, and the system was neutralized with 0.15 M NaCl. Terminal residues were capped with ACE and CT3 groups. The final system was assembled using the *charmm.build* function in HTMD.

### Molecular dynamics simulations

#### High-Performance Computing Resources

All large-scale computations were performed on the Leonardo supercomputer at CINECA (Italy) and MareNostrum 5 at the Barcelona Supercomputing Center (Spain). On Leonardo, simulations were run on the Booster module. Each compute node is equipped with 4 × NVIDIA A100 GPUs and 1 × 32-core Intel Xeon Platinum 8358 CPU, with 512 GB of RAM. The nodes are interconnected via the NVIDIA HDR100 InfiniBand network^62^. On MareNostrum 5, simulations were run on the Accelerated

Partition^63^. Each compute node is equipped with 4 × NVIDIA Hopper H100 GPUs and 2 × Intel Xeon Platinum 8460Y processors, with a total of 512 GB of RAM. The nodes are interconnected via the NVIDIA NDR200 InfiniBand network. Jobs were submitted using the SLURM scheduler, and software dependencies were managed via Conda environments. Simulations were executed on a single node, using one GPU and either 8 CPU cores (on Leonardo) or 20 CPU cores (on MareNostrum 5). The combined computational infrastructure enabled us to achieve over 17 GPU-years of processing time, consuming approximately 60,000 kWh of energy.

#### Production protocol

Molecular dynamics simulations were conducted using OpenMM 8.1.1^64^ with the CHARMM36m force field^65^. Systems were prepared and equilibrated following the GPCRmd protocol previously described in Aranda-García et al.^11^ (2025). Each system underwent three separate production runs of 1,000 ns each with a 4 fs integration timestep. Frames were saved every 0.2 ns (5,000 frames per trajectory). Non-bonded interactions were treated as in equilibration, with PME electrostatics and a 9 Å cutoff. The lengths of all bonds were constrained, and a 4-amu hydrogen mass repartitioning scheme^66^ was used to allow a 4 fs integration timestep^67^. The system was maintained at 310 K using a Langevin integrator with a 0.1/ps relaxation time, and initial velocities were assigned from a Maxwell-Boltzmann distribution at 310 K. Of note, the influence of simulation software, membrane composition and force field on the sampling was tested in control simulations (Supplementary Note 6, Supplementary Figure 37).

### Generic residue numbering

All GPCR residue positions were mapped and annotated using the generic numbering scheme provided by GPCRdb (e.g., Ballesteros–Weinstein, Wooten, etc.).

### Measuring receptor core opening

To quantify the degree of intracellular core opening in GPCRs, we measured the distances between helices TM6–TM2 and TM6–TM7. These distances have been previously established as indicators of receptor core openness in class A GPCRs, using conserved residue positions: 2.46 (TM2), 6.37 (TM6), and 7.53 (TM7)^11^. To identify equivalent positions in other GPCR classes (B1, B2, C, T, and F), we performed structural alignments of representative PDB structures from each class (PDB IDs: 6WI9, 7SF7, 7DTT, 8J9N and 9IIX) using UCSF Chimera. From these alignments, we selected the residues most spatially aligned with the class A annotated positions (Supplementary Table 9).

### Comparison of MD-sampled GPR32 conformations with the cryo-EM structure

To identify MD-sampled conformations most consistent with the cryo-EM structure of GPR32, simulation trajectories were aligned to the corresponding segment residues using MDAnalysis (ver. 2.6.1). Alignments were performed on backbone atoms for loop regions and on sidechain heavy atoms for ligand-binding site residues. For each region, the trajectory frame with the lowest root-mean-square deviation (RMSD) relative to the cryo-EM structure was selected as the best-fitting conformation.

To estimate the accumulated time of occurrence of these conformations, all frames within ±1 Å RMSD of the best-fitting conformation were considered.

### Calculating orthosteric pocket similarity between mAF β2AR trajectory to experimentally resolved structures (PDBs)

#### Generation of the reference structure for the orthosteric binding pocket

For each class A receptor, all PDBs annotated for that receptor in GPCRdb (access date: February 2025) were downloaded, selecting only those containing an agonist, antagonist, or inverse agonist bound to the orthosteric pocket. These structures were aligned using Chimera (ver. 1.17.3)^68^ to the A2a receptor (PDB ID: 6GDG), which served as a reference. Ligand atoms from the aligned PDBs were merged into a single PDB, forming the orthosteric pocket of the reference structure, which included the merged ligand atom coordinates (pseudo-atoms) and the A2a receptor as a structural reference. This structure was further refined by retaining only those ligand pseudo-atoms surrounded by a sufficient number of neighbors to ensure reliability. The final filtered collection of ligand pseudo-atoms is referred to as the “universal ligand.”

#### Comparing mAF simulations to β2AR PBDs

Each PDB was aligned to the orthosteric pocket of the reference structure and residues within 4 Å of any universal ligand pseudo-atom were defined as the orthosteric pocket residues. β2AR active and inactive simulation replicates were then aligned to the residues’ sidechain heavy atoms of the orthosteric pocket for each PDB using MDAnalysis. This alignment was performed per frame for the three active and three inactive replicates (5,000 frames × 6 replicates). The RMSD of each alignment was calculated to assess the similarity between the PDB orthosteric pocket and the mAF orthosteric pocket. For computing the accumulated time of occurrence that the mAF orthosteric pocket spent close to the corresponding PDB structure, a threshold of 0.3 Å was used.

### Clustering the pocket space

#### Defining the orthosteric pocket

For each receptor, the first frame of the active system (first replicate) was aligned to the TM domain of the orthosteric pocket from the reference structure (A2a receptor (PDB ID: 6GDG)). Then, residues within 2.5 Å of the aligned universal ligand were defined as orthosteric pocket. Next, MD trajectories were aligned to the defined orthosteric pocket residues to facilitate a direct comparison across conformational states and replicates.

#### Clustering with DBSCAN

To identify distinct orthosteric pocket conformations, the RMSD of orthosteric pocket sidechains was calculated between pairs of frames along the concatenation of the three active and three inactive trajectories, using a stride of 25. RMSD values were transformed by raising them to the fourth power to enhance separation between clusters. DBSCAN clustering was performed using the scikit-learn package (ver. 1.4.0)^69,70^, with an epsilon of 3 and a minimum sample size of 16, balancing noise reduction and cluster preservation. Both the RMSD⁴ transformation and this parameter choice were validated by a systematic sensitivity analysis across the full EPS/MIN_SAMPLES grid and against untransformed RMSD (Supplementary Note 5, Supplementary Figure 29).

#### Calculating intra- and inter-cluster RMSD

Intra-cluster RMSD was determined by averaging the RMSD values from pairwise comparisons within the same cluster, reflecting structural stability within conformations. Inter-cluster RMSD was calculated by averaging RMSD values from comparisons between different clusters, providing a measure of conformational divergence between clusters.

### Describing the pocket space

#### Per-cluster representative frame extraction

To characterize the orthosteric pocket structure within each cluster, a representative frame was selected by averaging the coordinates of all orthosteric pocket residues across the cluster frames. The frame with the lowest RMSD to this average was chosen as the ‘cluster representative’, ensuring that the selected structure best reflects the overall cluster conformation.

#### Pocket description with Mdpocket

The representative frame from each cluster was aligned to the TM domain of the orthosteric pocket from the reference structure to define the orthosteric pocket by residue proximity to the universal ligand. MDpocket^71^ was used to analyze the different pockets of the receptor, specifying a maximum alpha sphere size of 20 Å. A density grid was generated with an isovalue of 0.5 to capture the pockets’ spatial properties. This grid was then filtered to retain only regions within 4 Å of the universal ligand, ensuring that only the orthosteric pocket was considered in the analysis. Finally, MDpocket was rerun with the isolated orthosteric pocket to extract pocket descriptors, characterizing the binding site’s structural and physicochemical properties.

### Docking the DUD-E database into different conformational pocket states of the β2AR

#### Protein preparation

The β2 adrenergic receptor (β2AR) was chosen as the target protein for evaluating the cluster applicability for the virtual screening. The reference structure was extracted from the DUD-E (targets) database (PDB ID: 3NY8)^28^. The protein structures for the clusters were derived from molecular dynamics. All proteins were prepared using the Protein Preparation Wizard in Maestro under default settings. Additionally, missing sidechains were modeled, waters were removed, and polar hydrogen orientations were optimized using PROPKA 3.0 at a pH of 7.4. The docking grid was defined on the orthosteric site of the GPCR using the default parameters of the Glide Grid Generator (Schrödinger, inc.).

### Ligand preparation

Actives and decoys for the β2AR were extracted from the DUD-E (targets) database. LigPrep (Schrödinger) was utilized to generate a single low-energy pose for each molecule, optimized using the OPLS_2005 force field at pH 7.4. The stereochemistry reported in the database was preserved for all actives and decoys during preparation. We obtained a total number of 15,732 compounds, composed of 447 active molecules and 15,255 decoys.

### Virtual screening

Docking was performed using Glide in Standard Precision (SP) mode using the default settings. A post-docking minimization step was applied for each ligand to refine poses. Glide automatically handled conformational sampling, generating multiple conformers for each ligand.

### ROC enrichment analysis

The ROC enrichment was computed for each MD cluster and the reference structure. This metric evaluates the ability of the receptor-ligand docking system to prioritize active compounds over decoys, and quantifies how much better the system performs compared to a random selection. We used the standard formula^72^:

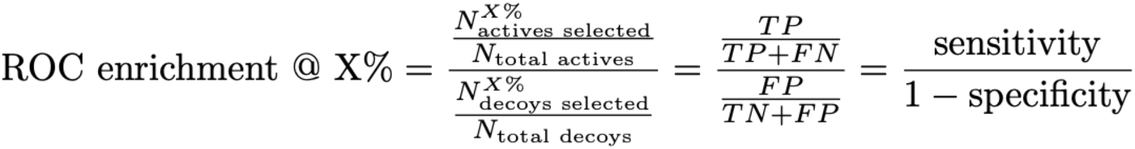

where the *N^X%^* terms denote the number of true positives (retrieved actives) and false positives (retrieved decoys), respectively, found within the subset of the ranked list corresponding to a false positive rate of X%. Higher ROC enrichment values indicates a better performance in identifying active compounds within a small fraction of the screened dataset.

*Diversity Assessment of Hits.* To assess diversity, the overlap between the retrieved hits at 1% ROC enrichment for each cluster and the reference was analyzed. For this, we computed how many of the retrieved actives in the clusters were different from the reference. This analysis highlights the capabilities of MD-derived clusters to retrieve a diverse chemistry.

### Tanimoto Similarity Analysis

Tanimoto similarity scores were calculated for actives retrieved at 1% ROC enrichment, using linear fingerprint at radius 2. Lower Tanimoto scores represent lower molecular similarity between pairs of molecules. We focused on two key aspects: the diversity of actives within individual clusters and the distinctiveness of hits retrieved from the clusters compared to those obtained from the reference structure.

### Heatmap Visualization

A heatmap was generated to visualize the Tanimoto similarities between hits retrieved at 1% ROC enrichment for the reference structure and each cluster. These plots highlight which specific actives from clusters share scaffolds with those retrieved by the reference.

### Virtual screening of ENAMINE compounds into the 5-HT1AR

#### Virtual screening approach

To ensure that overall conformational selectivity patterns were not artifacts of a single scoring function, two independent docking pipelines with distinct scoring methodologies were employed: Glide^73^ (Schrödinger Suite; empirical GlideScore in Single Precision (SP) mode) and AutoDock-GPU^37^ (OpenCL version of Autodock4.2.6; semi-empirical free energy force field) via Virtual Flow^74^ (scalable workflow engine). Both pipelines were applied independently to all MD-derived cluster representatives and the reference structure.

#### Protein preparation

The serotonin 1A receptor (5-HT1A) was used for the virtual screening with MD-derived clusters, followed by experimental testing of selected compounds. The reference structure (PDB ID: 7E2Y) was selected for its well-resolved binding pocket and was retrieved from PDB. Seven cluster representatives were obtained from the AF molecular dynamics simulations. For Glide docking, the same preparation protocol as in the DUD-E benchmarking was employed. For AutoDock-GPU docking, proteins were prepared using AutoDockTools^75^ under default settings. All the receptor structures were aligned to the reference structure prior to docking. Water molecules were removed prior docking and the conserved D^3.32^ maintained the charged state. The docking boxes were centered on the geometric center of the co-crystallized ligand after alignment to the reference structure. Grids were generated with AutoGrid4^75^ and Receptor Grid Generator for Autodock and Glide, respectively.

#### Ligand preparation

Enamine’s GPCR library of 53,440 compounds was retrieved and ligands were processed according to the requirements of each docking workflow. For Glide-based screening, ligands were prepared as described for the DUD-E benchmarking. For the AutoDock-GPU workflow, ligand preparation was performed using the VirtualFlow Ligand Preparation module (VFLP)^74^ to generate a single lowest-energy conformer per compound. In both workflows, ligand protonation states were assigned assuming physiological pH (7.4), and up to 16 stereoisomers were generated per compound for chiral centers not explicitly defined in the library. This resulted in approximately 125,000 ligand structures for Glide and 170,000 for VirtualFlow. The difference in total ligands is reflected in the ligand preparation method, including the treatment of tautomeric and ionic species specific to each workflow.

#### Library filtering

To focus on ligands capable of forming key interactions with the orthosteric site of 5–HT1AR, ligand libraries were filtered to retain structures containing at least one protonated amine group. The protonated nitrogen is expected to form electrostatic and hydrogen–bonding interactions with D^3.32^. This resulted in 56,059 structures for Glide and 50,100 structures for VirtualFlow screening.

*Virtual screening.* The reference structure and cluster representatives were docked against their respective filtered libraries (56,059 compounds for Glide; 50,100 for AutoDock-GPU). In both cases, ligands were treated as flexible while the receptor was kept rigid. For each ligand, only the pose with the lowest docking score was retained for the ranking. Glide SP docking followed the DUD-E benchmarking pipeline described before using GScore to rank the compounds. AutoDock-GPU docking was performed using VirtualFlow in local mode adjusted for GPU docking, employing AutoDock4.2 default parameters . For AutoDock-GPU, docking results were ranked by first filtering poses based on the proximity of the positively charged nitrogen to the D³·³² oxygens, requiring at least one contact within 3.8 Å, and then prioritizing ligands by AutoDock score, with lower scores ranked higher. The top 1% of compounds per structure and workflow were selected for post-docking refinement. Selected compounds were subjected to energy minimization and re-ranked based on GBSA^76,77^ binding energies.

#### Cluster overlap analysis

The virtual screening top-ranked compounds obtained from each docking workflow and cluster structure were deduplicated, retaining only the highest-ranked instance per compound regardless of stereoisomeric or tautomeric state. For each cluster, the resulting Glide and AutoDock-GPU compound lists were then merged and further deduplicated, prioritizing Glide-ranked entries when overlaps occurred. The final consolidated compound lists contained 810 compounds for the reference structure (7E2Y), and 809, 776, 834, 786, 748, 798, and 793 compounds for clusters c0 through c6, respectively. To assess compound overlap across the structures, pairwise comparisons were performed between the compound list of all clusters and the reference structure. Overlap was quantified as the percentage of shared compounds within the sets.

#### Compound selection

From the GBSA-reranked top 1% compounds, 220 compounds were selected for experimental validation after visual inspection. For each cluster (c0–c6), selection included 10 compounds top-ranked by both workflows, 10 AutoDock-GPU-specific compounds, and 10 Glide-specific compounds. All compounds underwent visual inspection to confirm orthosteric binding poses, key interactions, chemical diversity and absence of steric clashes or conformational strain. An additional set of 10 compounds was selected for their distinctive chemotypes.

#### Binding site RMSD analysis

To evaluate binding site flexibility, all available experimental 5-HT1AR structures derived from the PDB (29 structures) and MD-derived cluster representatives (7 structures) were analysed. The binding site was defined as residues within 5 Å of co-crystallized ligands to include 23 functionally relevant residues. All mAF-MD and experimental structures were pairwise backbone-aligned within their respective sets with PyMOL (Version 3.1.0), and RMSDs were calculated for each residue and for all structure pairs. RMSD distributions were visualized in a single boxplot.

#### Per cluster hit rate

The hit rate per mAF-MD cluster was calculated as the number of true actives (K_i_ < 10µM) prioritized in the top-ranked results of that cluster divided by the total number of compounds that were experimentally screened from that cluster. Because two docking methods were used, the set of clusters in which a compound was considered present was defined as the union of the clusters identified by both methods.

### Competition Binding in Human 5-HT1A receptor

10 μg of membranes from HEK-5-HT_1A_ #11 cell line prepared in our laboratory (Lot: A006/15-11-2021, protein concentration = 2645 μg/ml), were incubated with 1 nM [³H]-8-hydroxy-DPAT (196.5 Ci/mmol, 1 mCi/ml, Perkin Elmer NET929250UC; K_d_=1 nM), and the studied compounds in a 96-well polypropylene plate. Non-specific binding was determined in the presence of 10 µM 5-HT (Sigma H9523). The reaction mixture (250 μl/well) was incubated at 37°C for 120 min. Then, 200 μL were transferred to a Multiscreen GF/C 96-well plate (Millipore, Madrid, Spain) pretreated with 0.5% PEI and binding buffer (50 mM Tris-HCl, 5 mM MgSO₄, pH 7.4). The solution was filtered and washed four times with 250 μl wash buffer (50 mM Tris-HCl, pH 7.4). Radioactivity was measured in a beta scintillation counter (Microbeta Trilux, PerkinElmer, Madrid, Spain). Ultra-high affinity ligand 5-carboxytryptamine was included as a reference compound in all the assays obtaining a Ki value of 0.2 nM.

### Construct design and molecular cloning

All mutagenesis and molecular cloning procedures were performed using the in vivo DNA assembly method^78,79^ and using the IVA Prime server^80^. The cDNAs of the human GPR32 (HASS-FLAG-EGFP-3Cprotease-GPR32) and human dominant-negative Gα_i1_ subunit^81^ were obtained through gene synthesis (Gene Fragments, Twist Bioscience) and cloned into the pBacPak8. Rat His8-Gβ_1_ (pBacPak8), human Gγ_2_ (pBacPak8) and two baculovirus expressing the scFv16 with a C-terminal His8-tag, one with a gp67 secretion signal and one without secretion signal for intracellular expression were used. For NanoBit assays in HEK293T cells the human HASS-FLAG-EGFP-3Cprotease-GPR32-SmBiT construct was subcloned into the pcDNA4/TO vector, upon which all mutants were made.

### GPR32:Gαβγ:scFv16 production and purification

The scFv16 was produced by infecting Trichoplusia ni (TnI) cells grown in ESF921 media (Expression Systems) at a density of 2-3×10^6^ cells/ml and incubated for 48h at 29 °C. The supernatant was clarified by centrifugation, dialysed to 20 mM Tris-base pH 8, 500 mM NaCl and 20 mM imidazole and loaded onto a pre-equilibrated HisTrap excel column (Cytiva). The scFv16 was eluted with an imidazole linear gradient, concentrated and loaded onto a Superdex 200 10/300 GL increase column (Cytiva) equilibrated in 20 mM HEPES pH 7.5 and 100 mM NaCl. Pure protein was concentrated to 4.2 mg/ml, flash-frozen and stored at −80 °C until further use.

For the production of the GPR32:Gα_i_βγ protein complex, recombinant baculoviruses expressing GPR32, Gα_i1_, Gβ_1_ and Gγ_2_ were prepared using the FlashBAC ULTRA® system (Oxford Expression Technologies). Tni cells were grown in suspension in ESF921 media to a density of 2-3×10^6^ cells/ml, co-infected with GPR32, Gα_i_, Gβ_1_ and Gγ_2_ baculoviruses (1:1:1:1 ratio) and shaked at 29 °C for 48 h. Cells were harvested in 20 mM HEPES pH 7.5, 150 mM NaCl, 10% glycerol and protease inhibitors cocktail (10 µM E-64, 0.05 µg/ml aprotinin, 0.02 µg/ml leupeptin, 10 µM benzamidine HCL, 0.01 µg/ml pepstatin, 10 µM bestatin and 10 µM PMSF). Cells were then solubilized with 0.5% (w/v) lauryl maltose neopentyl glycol (LMNG) supplemented with 0.071% (w/v) cholesterol hemisuccinate (CHS, MP Biomedicals ™) at 4 °C for 1 h. The sample was clarified by centrifugation and the supernatant was incubated with Talon Superflow (GE Healthcare Life Sciences) resin overnight at 4°C. The resin was then washed with 20 column volumes of 20 mM HEPES pH 7.5, 150 mM NaCl, 5% glycerol, 0.007:0.001% LMNG/CHS and 10 mM imidazole followed by 20 CV of the same buffer with 20 mM imidazole. The sample was eluted with 20 mM HEPES pH 7.5, 150 mM NaCl, LMNG:CHS 0.003% and 250 mM imidazole. scFv16 was subsequently added in a 1:1.1 ratio (complex GPR32Gαβγ:scFv16) and incubated for 30min. The complex was then incubated with anti-FLAG M2 resin equilibrated in 20 mM HEPES pH 7.5, 0.00075% LMNG/CHS (7:1 LMNG:CHS) for 1 h. The resin was washed twice with 10 CV of the equilibration buffer. Finally, the complex was eluted using washing buffer supplemented with 0.15 mg/ml FLAG peptide. Pure protein was concentrated to 3.6 mg/ml for vitrification.

### Cryo-grid vitrification and data collection

3 µl of GPR32:Gα_i_βγ:scFv16 at 3.6 mg/ml were applied to 300 mesh Quantifoil 0.6/1 Au grids previously glow discharged with a Leica EM Ace200 Vacuum Coater at 15 mA for 60 s and vitrified with ethane using a Vitrobot Mark IV (FEI Company). Data collection was carried out in a Titan Krios at 300 kV using a K3 detector at BREM (Bilbao). A total of 6,007 movies were recorded at a magnification yielding 0.82 Å/pixel and a defocus range between −1 to −3 µm using the Smart EPU Software (ThermoFisher Scientific). Movies were split into 50 frames each and exposed to a total dose of 50 e^-^/Å^2^ (1e^-^/Å^2^ per frame) using a total exposure time of 2 s.

### Cryo-EM Data processing

RELION-5^82^ was used for all data processing unless otherwise specified. Drift and beam-induced motion correction (5 x 6 patches) were performed using MotionCor2^83^ along with dose weighting. Contrast transfer function (CTF) estimation and determination of defocus range were performed with CTFFIND-4.1^84^. Automated particle picking was carried out with Topaz^85^ followed by four rounds of reference-free 2D classifications to remove false positives, yielding 1,031,294 particles. Using an ab initio 3D model, particles were subjected to 3D classification with alignment. The model with most GPCR-like features was refined and subjected to 3D classification without alignment, selecting the model with highest resolution features for refinement and postprocessing using homogeneous and then non-uniform refinement in CryoSPARC v4.3.1^86^. This resulted in 132,690 particles that produced a cryo-EM map at 3.31 Å according to the gold-standard FSC of 0.143. Local resolution was calculated using CryoSPARC.

### Model Building

Model building and refinement was carried out using the CCP-EM software^87^ and Phenix^88^. The GPR32 starting coordinates were taken from AlphaFold2 database while Gα_i_, Gβ_1_, Gγ_2_ starting coordinates were taken from the Gα_i_-coupled D_3_R structure (PDB ID: 7CMV)^89^. The scFv16 was not observed in the final cryo-EM map and hence it was not modelled. GPR32 was modelled from residue G33 to A197 and from V209 to F339. Gα_i_ was modelled from T4 to K57, T182 to A235 and E239 to F354. Jelly-body refinement was performed in REFMAC5^90^ followed by manual modification and restraint real space refinement in Coot^91^ and Phenix. B factors were reset to 40 Å^2^ prior to refinement. The final model achieved good geometry (Supplementary Table 5) with validation performed in Coot, EMRinger^92^ and Molprobity^93^. The goodness of fit of the model to the map was carried out using Phenix, using a global model-vs-map FSC correlation (Supplementary Table 5).

### Cellular NanoBit assays

The NanoBiT assay was performed as previously described^94^. HEK293T cells were plated in previously poly-lysined 96-well white plates (50,000 cells/well) (Corning 96-Well, Cell Culture-Treated, Flat-Bottom microplate; 80,000 cells/cm^2^) and transfected the next day with GPR32-SmBiT:miniG_i_-LgBiT, GPR32-SmBiT:βArr1-LgBiT or GPR32-SmBiT:βArr2-LgBiT in WT or mutant form at a 9:1 ratio. After 36 h, cells were harvested in 1× Hank’s balanced salt solution. Subsequently, 10 μL of a 10 μM coelenterazine 400a solution was added to each well. Luminescence was determined using a CLARIOstar plate-reader. Data analysis was performed using GraphPad Prism 8.0.1. For the profiling of the WT receptor with different pathways data was normalized to HEK293T cells transfected with GPR32-SmBiT and unfused LgBiT. For mutants, data was normalized to HEK293T cells transfected with the WT receptor. Results are presented as mean ± SEM from at least four independent experiments, each performed in triplicate. Statistical analysis was performed in GraphPad Prism 8.0.1 using a one-way ANOVA followed by a Dunnett’s test.

### Surface expression quantification

Surface expression quantification was performed as previously described^95^. In summary, HEK293T cells were plated in previously poly-lysined 96-well white plates (50,000 cells/well) and transfected the next day with GPR32 variants using PEI MAX® at a 6:1 ratio (PEI:DNA). After 48h, cells were washed twice with 1X Phosphate Buffered Saline (PBS) and fixed with 4% paraformaldehyde for 20 minutes at RT. Cells were then washed twice with PBS for 5 minutes after which, 100 µl of 1X PBS with 5% BSA (w/v) was added to each well and incubated at RT for 30 minutes. Subsequently, media was replaced with 1X PBS-5% BSA with an anti-Flag HRP conjugate (1:10,000) and incubated at RT for 30 minutes. Cells were then rinsed twice with PBS and incubated with 50 µl of HRP substrate (Clarity Max™ Western ECL Substrate) for 5 minutes prior to chemiluminescence detection using a CLARIOstar (BMG Labtech). Data analysis was performed using GraphPad Prism 8.0.1. Chemiluminescence values were normalized to that of GPR32 WT. Data are presented as mean ± SEM of seven independent experiments performed in technical triplicate.

### Competition Binding in Human 5-HT1A receptor and its mutants

Serotonin 5-HT1A receptor competition binding experiments were carried out in a polypropylene 96-well plate. Each well contained 20 μg of membranes from HEK-5-HT1A, 20 μg of Y^2.64^A, W^6.48^A and Y^7.43^A membranes, all prepared in our laboratory. The membranes were incubated with 1.61, 3.24, 2.04 and 2.6 nM [^3^H]-8-hydroxy-DPAT (196.5 Ci/mmol, 1 mCi/ml, Perkin Elmer NET929250UC), respectively, in the presence of the compounds under study or the appropriate standard. Non-specific binding was determined in the presence of 5-HT 10μM (Sigma H9523). The reaction mixture (Vt: 250 μl/well) was incubated at 37°C for 120 min, 200 μL was transferred to GF/B 96-well plate (Millipore, Madrid, Spain) pretreated with 0.5% of PEI and treated with binding buffer (50mM Tris-HCl, 5 mM MgSO4, pH=7.4), after was filtered and washed six times with 250 μl wash buffer (50 mM Tris-HCl, pH=7.4), before measuring in a microplate beta scintillation counter (Microbeta Trilux, PerkinElmer, Madrid, Spain).

## Acknowledgments

A.P.-G acknowledges support from the Spanish Ministerio de Universidades FPU program (FPU20/03069). T.G. acknowledges financial support from the Spoke 7 of the National Centre for HPC, Big Data and Quantum Computing (Centro Nazionale 01 – CN0000013), funded by the European Union -- NextGenerationEU, Mission 4, Component 2, Investment line 1.4, CUP B93C22000620006; from the PRIN 2022 (BioCat4BioPol) from the Ministero dell’Università e Ricerca, funded by the European Union -- NextGenerationEU, Mission 4 Component C2, CUP B53D23015140006; from the Spoke 5 “Next-Gen Therapeutics” of PNRR M4C2 Investment 1.3 “HEAL ITALIA” PE_00000019, CUP H43C22000830006 project “PROPHECY-GlycoRARE”; from the project InvAt-Invecchiamento Attivo e in Salute (FOE 2022) CUP B53C22010140001. Views and opinions expressed are however those of the author(s) only and do not necessarily reflect those of the European Union or the European Commission. Neither the European Union nor the granting authority can be held responsible for them. We acknowledge ISCRA for awarding this project access to the Leonardo supercomputer, owned by the EuroHPC Joint Undertaking, hosted by CINECA (Italy). The authors thankfully acknowledge the computer resources at MareNostrum5 and the technical support provided by BSC (BCV-2024-2-0030). JG-N acknowledges funding from the Ministerio de Ciencia, Innovación y Universidades (CNS2022-135877) and the European Union by ERC grant (ReSolVer, 101170811). Views and opinions expressed are however those of the author(s) only and do not necessarily reflect those of the European Union or the European Research Council Executive Agency. Neither the European Union nor the granting authority can be held responsible for them. I.V.-G. acknowledges financial support from the PhD fellowship of the Diputación General de Aragón. Authors would also like to acknowledge the use of the Servicio General de Apoyo a la Investigación-SAI, Universidad de Zaragoza. We thank the Basque Resource for EM (BREM) supported by the IKUR 2023 strategy of the Department of Science, Universities and Innovation and the Innovation Fund of the Basque Government, with additional support from MCIN (Recovery, Transformation and Resilience Plan) and the Basque Government ‘Biotechnology Complementary Plan Applied to Health’ with funding from European Union NextGenerationEU (PRTR-C17.I1; PRTR-C17.I01.P01.S13; AAAA_ACG_AY_2539/22_05).

We thank D. Gil and K. Barragan for assistance during cryo-EM data collection at BREM. We thank Dr. Pablo Guerra from the IBMB-CSIC CryoEM Platform for assistance during microscope data acquisition. The authors acknowledge funding from Project, IU16-014045 (CRYO-TEM) from Generalitat de Catalunya. We thank R. Núñez from the CIB Microscopy facility. M.J.V, J.B. and M.I.L. acknowledge support from Agencia Estatal de Investigación (PID2023-146870OB-I00) and Xunta de Galicia (ED431C 2022/20) and European Regional Development Fund (ERDF). J.S. acknowledges funding from the Horizon Europe project OBELISK under Grant Agreement No. 101080465, from the project PID2022-137161OB-I00 funded by MICIU/AEI/10.13039/501100011033 and by FEDER, EU, and the project PCI2025-163165 funded by MICIU/AEI/10.13039/501100011033 and co-funded by the European Union. J.S. thankfully acknowledge the Red Española de Supercomputación (RES) for the computational resources provided by the Barcelona Supercomputing Center (BSC) on the MareNostrum 5 supercomputer under activity BCV-2024-2-0030 and BCV-2026-1-0079.

## Data availability

All simulation data are available free for academic non-commercial use on GPCRmd (www.gpcrmd.org). The cryo-EM structure of the orphan GPR32 will be made available via the Protein Data Bank. Supplementary Information and Source Data 1 to 16 are available with this manuscript.

## Supplementary Information

## Supplementary Notes

### Supplementary Note 1 - Structure selection, curation, coverage, and validation

#### 1.1 Structure selection

Structure models were obtained from GPCRdb^1^ (download date: February 2023) following the January 2023 update, which introduced state-specific GPCR models generated using the AlphaFold-MultiState protocol based on AlphaFold2 (AF2)^2^. Models were manually inspected, and those displaying structural anomalies or misfolding were excluded. A final set of 402 receptors, each in both active and inactive states, was selected for analysis. During the project evolution, a new AlphaFold version was released - AlphaFold3 (AF3). Large benchmarking shows that global model quality between AF2 and AF3 is statistically not significant^3^. In addition, the methodological advances introduced in AlphaFold3^4^ are primarily aimed at improving the prediction of protein–protein complexes and protein–small-molecule interactions. As the present study focuses exclusively on apo GPCR structures, these developments are not directly applicable to our modelling framework.

#### 1.2 Structure curation

AlphaFold generated with consistently high confidence scores the transmembrane cores (pLDDT > 90) and favorable confidence for most loop regions (pLDDT > 70 for ECL1–ECL3 and ICL1–ICL2) (**Supplementary Figure 4**). As expected, lower but still acceptable confidence is observed for the intracellular loop 3 (ICL3) (mean pLDDT = 66), a region known for pronounced conformational heterogeneity. Beyond these regions, certain domains remain inherently problematic for both experimental structure determination and AF prediction, most notably extended N- and C-terminal segments that frequently lack stable secondary structure. This includes the large extracellular domains, such as those of adhesion GPCRs or protease-activated receptors (PARs). To mitigate potential artifacts, intrinsically disordered regions were systematically excluded.

To address this, an automated trimming protocol was developed. The procedure relies on three criteria: (1) per-residue pLDDT confidence scores stored in the temperature factor field of the PDB files, (2) sequence adjacency to retained or discarded regions, and (3) proximity to high-confidence residues. In detail, residues are initially classified in “retained” (structured regions) or “discarded” (unstructured regions). The initially “discarded” segments are re-evaluated based on segment length and confidence score: Overall unstructured segments are retained if pLDDT > 70. In addition, we retain longer segments (> 5 residues) when the pLDDT score reaches > 50, allowing preservation of structured loop regions such as extracellular (ECLs) and intracellular (ICLs) loops. Finally, segment classifications are iteratively refined again.

#### 1.3 Structure coverage

Following structure curation and the inclusion of experimentally unresolved regions with high AF confidence scores, we achieved a structural coverage of loop regions in 95.3% of mAF models. Specifically, shorter loops averaging fewer than 10 amino acids (ECL1, ECL3, ICL1, ICL2) are fully resolved in the mAF models (**Supplementary Figure 4, Source Data 2, 3**). Even the longer and highly flexible ECL2 (∼20 amino acids) and ICL3 (∼10 amino acids), which are often incomplete in experimentally resolved structures, are preserved in almost all mAF models with 99.8% and 96.3%, respectively. In contrast, due to low confidence scores, N- (20.0%) and C-terminal ends (21.5%) are only partially maintained in our models.

#### 1.4 Structure validation

The overall predictive performance of AF has been extensively benchmarked across diverse protein classes^5^ including challenging structural domains (e.g., loops^6^). However, despite favorable AF confidence scores for the modeled regions (**Supplementary Figure 4, Source Data 4**), local deviations in helix positioning, sidechain orientations, and flexible loop conformations are inevitable and should be expected for any predictive modeling approach. This is confirmed by comparisons between the obtained mAF structures and available experimentally resolved GPCR structures. As anticipated, the transmembrane core, structurally conserved, as well as ECL1, ECL2, ICL1, and ICL2, display low structural deviations, with median RMSD_CA_ values below 2 Å, comparable to the intrinsic variability observed among experimental GPCR structures. ECL3 shows a slightly higher median deviation (approximately 2 Å). As expected given its length and flexibility, ICL3 exhibits larger deviations, with median RMSD_CA_ values below 4 Å. (**Supplementary Figure 5**). Importantly, these variations, whether reflecting model uncertainty or rather alternative conformations within the conformational landscape, do not constitute a fundamental limitation of the present study. The mAF models are used exclusively as starting conformations for extensive MD simulations (6 μs per receptor), which drive the systems toward physically realistic regions of conformational space.

Furthermore, we validated mAF’s ability to predict inactive and active receptor states across class A GPCRs. We first examined intracellular core opening, which clearly separates inactive from active receptor models (**Supplementary Figure 16**). Finally, a more detailed analysis of the state-defining inter-residue network geometries across all four canonical microswitches (ionic lock, toggle switch, NPxxY motif, and PIF motif) in the receptor core (**Supplementary Figure 6**) shows that the mAF models reproduce the characteristic interaction geometries associated with the corresponding receptor states. This is evidenced by the consistent state-dependent shifts in inter-residue distances between inactive (red) and active (blue) conformations across all four motifs, together with the close agreement between the mean distances observed in the mAF models (model mean) and those measured in experimental PDB structures (PDB mean).

#### 1.5 Validation of receptor dynamics

The extent of conformational sampling for individual receptor segments of mAF models was assessed by calculating the root-mean-square fluctuation (RMSF) (**Supplementary Figure 7a, Source Data 5**). For most loop regions, the mean RMSF is approximately 2 Å, with individual cases reaching 5 Å or more which is consistent with increased loop length. As expected, the largest fluctuations are observed for ICL3, which shows a median RMSF of ∼3.5 Å and maximum values exceeding 8 Å.

To evaluate whether the pattern and degree of conformational sampling are an artefact of mAF models, we compared them to control simulations initiated from experimentally resolved structures (49 systems of 45 different receptors, **Supplementary Figure 7b, Supplementary Table 2, Source Data 6**). Differences in conformational flexibility were quantified as: RMSF_difference_ = RMSF_mAF_ - RMSF_PDB_. Importantly, our results reveal no systematic differences in fluctuation tendencies between mAF models and experimentally resolved structures across the dataset. Both model types can display either higher or lower flexibility depending on the specific region analyzed. Most observed differences in fluctuations fall within a very narrow range (±1 Å), indicating no substantial divergence in overall flexibility between mAF models and experimentally resolved structures. As expected, slightly increased variability is observed in loop regions, such as ICL1, ECL1, and ICL2, as well as at the more fluctuating N-terminal end of TM1 and the C-terminal region encompassing H8. In summary, these results demonstrate that receptor dynamics are well preserved in AI-seeded simulations compared to those obtained from simulations of experimentally resolved structures.

We also analyzed the dynamic behavior of the four canonical microswitches in simulations of the largest Class A receptor set (**Supplementary Figure 8**). First, the characteristic separation between inactive (red-filled violins) and active (blue-filled violins) microswitch states remains clearly apparent. Second, simulations initiated from active-state models (blue violins) show a systematic shift toward more inactive-like inter-residue distances across all four microswitches, consistent with their overall tendency to transition toward inactive conformations during the simulations.

#### 1.6 Validation of the sampled conformational space

To assess whether the conformational diversity observed across the simulations reflects genuine dynamical exploration rather than a strong dependence on the initial mAF coordinates, we compared the starting structures with the conformational space sampled during the trajectories. We focused on the intracellular-opening landscape defined by the TM2–TM6 and TM6–TM7 distances, which provides a direct measure of activation-associated rearrangements on the cytoplasmic side of the receptor.

First, to determine where the initial coordinates lie relative to the sampled ensemble, we plot the intracellular-opening conformational landscape (TM2–TM6 vs. TM6–TM7 distances) and overlaid the opening values of every initial model used to seed the simulations, colored by their starting state (active: blue; inactive: red) (**Supplementary Figure 9**). Two main observations emerge. (i) The initial active and inactive models occupy a comparatively narrow and largely overlapping region of the landscape, whereas the simulation density extends substantially beyond this region in all directions. Thus, the breadth of conformational sampling is neither dictated by nor confined to the starting coordinates, and the trajectories readily explore conformations far from their initial states. (ii) Because the active and inactive starting structures are closely positioned in this projection, the broad sampled density cannot simply arise from the models being initialized in distinct conformational basins. Instead, it reflects genuine relaxation and exploration during the simulations.

Second, to illustrate the extent of conformational transitions at the level of individual receptors, we provide representative trajectory traces in the same intracellular-opening coordinates (**Supplementary Figure 9**). Three example trajectories are colored by simulation time, with the starting and end points indicated by a circle and a star, respectively. These traces show receptors departing from the active-core region in which they were initialized and progressing toward the closed-core region within the simulated timescale (lgr4_human, gpr84_human) or vice versa (galr1_human), demonstrating that transitions between conformational states can occur spontaneously during the simulations rather than being imposed by the initial coordinates.

Third, we compared the intracellular-opening conformational space sampled by mAF-seeded simulations with that sampled by PDB-seeded simulations. For this comparison, we used MD trajectories initiated from experimentally resolved PDB structures deposited in GPCRmd for all receptors with at least one available crystal structure in both active and inactive states. We then projected both simulation sets (i.e., mAF- and PDB-seeded MD simulations) onto the same geometric descriptor used throughout the manuscript: the Cα–Cα distances between TM2 and TM6 and between TM6 and TM7, which capture the degree of intracellular core opening. The comparison was restricted to matched (receptor, state) pairs present in both the mAF-GPCR and GPCRmd datasets (n = 37 distinct receptors, comprising 39 total receptor-state pairs across GPCR classes A, B1, C, and F; two receptors were represented in both active and inactive states, while the remaining 35 were present in a single state).

As shown in **Supplementary Figure 10**, both mAF-seeded and PDB-seeded MD simulations sample broadly similar conformational space around the inactive state (label 1). The predominance of inactive-like conformations is expected, as most of the reference structures selected from the GPCRmd repository correspond to inactive-state receptors. Importantly, however, both mAF- and PDB-seeded simulations extend beyond this basin and sample intermediate conformations (label 2), as well as active-like states (label 3).

Together, these results indicate that MD simulations initiated from AI-generated models and experimentally determined structures explore comparable regions of conformational space. The PDB-seeded simulations nevertheless appear to sample a slightly broader ensemble. One possible explanation is that experimental structures often lack unresolved extracellular and intracellular loop regions, whereas these regions are fully modeled in the mAF structures, which may introduce additional structural constraints and modestly reduce conformational flexibility. Thus, mAF-seeded simulations may require somewhat longer simulation times to access a similarly broad conformational space.

#### 1.7 Additional validation approaches

Of note, the majority of the conformational space sampled across 402 GPCRs has not yet been experimentally observed, and current structural biology approaches are unlikely to access this dynamic landscape for the druggable GPCRome in the foreseeable future. This highlights the unique capability of large-scale atomistic simulations to uncover biologically relevant receptor states beyond the reach of static experimental methods.

Nevertheless, to further validate the functional relevance of this previously unexplored conformational space, we performed two complementary validation strategies. First, we experimentally determined the structure of the orphan receptor GPR32, demonstrating that MD simulations initiated from mAF models can sample conformations closely matching the solved experimental structures (**Figure 2**, main manuscript). Second, virtual screening campaigns on the β2AR and the 5-HT1A receptor show that simulation-derived receptor conformations, despite not yet being experimentally resolved, successfully retrieve known ligands that are not accessible when screening experimentally resolved structures (**Figure 4** and **5**, main manuscript).

Altogether, these results demonstrate that the sampled conformational space extends beyond experimentally characterized states while capturing functionally relevant regions of the GPCR conformational landscape.

### Supplementary Note 2. Experimental evidence for TM6 flexibility and ultra-open receptor cores

Experimental data on GPCR conformations with a TM6 outward movement beyond that of G protein-bound states are scarce, because such large core openings are rarely resolved and current techniques have limited coverage. Formation of the active state requires TM6 to disengage from the helical bundle and move outward. This weakens stabilizing intramolecular contacts (an enthalpic penalty) while increasing conformational freedom at the intracellular receptor core (a compensating entropic gain), consistent with early evidence for a substantial entropic contribution to rhodopsin activation ^7^. This trade-off allows TM6 to fluctuate about its predominant active-state position observed in high-resolution structures, sampling larger core openings around this dominant state. There are several lines of evidence that support their existence: (A) cryo-EM and DEER as well as (B) single-molecule FRET (smFRET)

**(A) Evidence from cryo-EM and DEER.** The mAF-MD sampled space around the active state of the AT1R reveals substantial TM6 flexibility yielding a broad conformational landscape encompassing two populations. The left population overlaps with the G protein-bound AT1R state (PDB 7F6G), which has a TM1–TM6 distance of 30.5 Å (**Supplementary Figure 13a**, **Supplementary Table 3**). The second population corresponds to a conformation with an even larger core opening (TM1–TM6 distance of 33.4 Å). Of note, the existence of such a large core opening is supported by the experimentally resolved structure of the AT1R bound to a nanobody, which shows a TM6 displacement reaching 33.5 Å (PDB 6DO1), approximately 3 Å greater than in the G protein-bound state (**Supplementary Figure 13a, Supplementary Table 3**). Remarkably, such a conformation can also be stabilized by a small allosteric modulator (Cmpd 23) that intercalates between TM6 and TM7^8^ (**Supplementary Figure 13a,b)**. DEER measurements further confirm that activating the AT1R with the endogenous AngII agonist in the presence of the allosteric modulator Cmpd 23 stabilises a receptor conformation with a core opening that is larger than the canonical G protein-bound structure ^8^ (**Supplementary Figure 13c)**.
**(B) Evidence from smFRET.** The mAF-MD simulations of the active μOR sample a broad range of conformations, including intracellular core openings larger than those observed in the Gi-bound structure (PDB 9PY2) (**Supplementary Figure 13d**). Single-molecule FRET (smFRET) provides access to the real-time conformational dynamics of the μOR ^9^. Cumulative FRET profiles reveal inactive μOR conformations (high FRET, ∼0.9, corresponding to a shorter TM4–TM6 distance and a closed receptor core) and G protein-bound states (lower FRET, ∼0.5-0.6, corresponding to a larger TM4–TM6 distance and an open receptor core) (**Supplementary Figure 13e**). Importantly, these profiles also reveal conformations with substantially lower FRET efficiencies than the Gi-bound state (black arrows, ∼0.1-0.2). This observation supports the existence of receptor conformations with even larger TM6 outward tilts than those observed in the G protein-bound state (i.e., ultra-open conformations, grey area). The existence of low-FRET conformations (i.e., large receptor core openings) is also evident in individual smFRET traces of the μOR, which show rare, transient excursions to very low-FRET states (highlighted by grey areas) (**Supplementary Figure 13f**).

### Supplementary Note 3 - Mapping receptor transitions in the largest GPCR class A

To uncover how GPCRs navigate their dynamic activation landscape, we mapped the transitions of the full conformational space for the largest GPCR class A (312 receptors) using hundreds of AI-seeded molecular simulations. For this, we categorized class A GPCRs into states with a closed (i.e., ’inactive-like’), intermediate, and open (i.e., ’active-like’) receptor core based on distance thresholds derived from experimentally resolved structures (**Supplementary Figure 15**)^10^. Applying these thresholds, we confirm that most of the initial inactive mAF models correspond to closed-to-intermediate states, whereas active models reflect open-to-intermediate (**Supplementary Figure 16a**, **Source Data 7**).

Simulation sets started from inactive and active mAF models totaling 6 μs per receptor subtype (30,000 snapshots at 0.2 ns resolution) reveal significant flexibility in the intracellular receptor core. An overview is obtained by depicting the full conformational space measured as a percentage of simulation time spent in closed, intermediate, and open receptor core states (**Supplementary Figure 17a-b**). On average, inactive mAF models predominantly occupied the closed state (58.4%), with 27.4% in intermediate and 14.2% in open states (**Supplementary Figure 17a**). In contrast, active models favored the open state (67.1%), followed by intermediate (24.7%) and closed (8.2%) states (**Supplementary Figure 17b**).

An interesting question that arises is how many of the starting systems end up visiting the intermediate and opposite states within the sampled timescales (**Supplementary Figure 17c-d**). When analyzing the transitions starting from closed receptor core states (**Supplementary Figure 17c**), 33.2% of the simulation systems (3 replicates per receptor) remained in that initial state, while 57.1% transitioned to intermediate conformations. Notably, 9.7% even reached an open receptor core state, thus exploring all three states at least once during the simulation. A similar transition trend was observed when starting from open receptor cores (**Supplementary Figure 17d)**. In this case, 35.2 % of receptors remained exclusively in the open state, 56.2% transitioned to intermediate conformations, and 8.6% sampled all three states: open, intermediate, and closed.

To gain a more detailed understanding of conformational transitions over time, we analyzed the receptor conformation at the beginning (0 μs), midpoint (0.5 μs) and end (1 μs) of the simulations. For inactive mAF structures (**Supplementary Figure 17e**), the population of closed states gradually decreases over time, accompanied by a slight increase in the open state, while the intermediate state remains relatively stable. An inverse, though otherwise similar, trend is observed for the active mAF structures (**Supplementary Figure 17f**). Importantly, our data indicates that states can interchange with each other, supporting a bidirectional transition behavior (**Supplementary Figure 17e-f**).

The above data show that the majority of receptors can transit to intermediate states, independent of their initial conformation (inactive or active mAF) and can even visit the “opposite” state. This is exemplified for GPR183 (**Supplementary Figure 17g-h**), a GPCR that plays a role in autoimmunity and inflammatory diseases^11,12^, where a 1 μs simulation captures four transitions between open and closed states, passing through intermediate ones. Some shifts are dramatic, with changes of ∼5 Å occurring within just a few nanoseconds, while others are more gradual, with the receptor remaining in an intermediate state for over 200 ns. Throughout the simulation, TM2-TM6 distances range from values as wide as ∼19 Å (early on) to as narrow as ∼11.5 Å (towards the end) (**Supplementary Figure 17h**). Such properties are frequently seen for other GPCRs including orphan receptors such as GPR31 and GPR45 but also non-orphan such as FPR1, CCR6, ADRA1D, CXCR3 and PAR1 (**Supplementary Table 4**, **Source Data 8**).

In summary, GPCRs exhibit remarkable flexibility at their intracellular core - the key site for recognizing and binding intracellular partners to transmit physiological signals into the cell. Most importantly, by combining the sampled dynamics data from inactive and active mAF structures - each sampled with 30,000 conformations per system (5,000 conformations × 3 replicates × 2 states, active and inactive)—our study captures the extensive conformational landscape of class A GPCRs. Our dataset encompasses 3.12 million (33%) closed, 2.44 million (26%) intermediate, and 3.81 million (41%) open core conformations (**Supplementary Figure 18, Source Data 9**). These conformations are freely accessible via a dedicated download tool on GPCRmd (**Supplementary Figure 17i**).

### Supplementary Note 4. Hydration pattern and structural determinants

Variations in pocket plasticity and ASA are closely related to the hydration pattern (water occupancy and H-bond connectivity) of the ligand-binding cavity (**Supplementary Figure 26**). We further show that the hydration pattern can serve as a readout of receptor activation state (e.g., the dopamine D2 receptor, **Supplementary Figure 27**) and of deep lipid penetration that reduces pocket hydration almost to zero (GABA_B and FFA4 receptors**, Supplementary Figure 28**).

**A)** Overall hydration pattern profile

To characterize pocket hydration, we quantified both the number of pocket waters and their hydrogen bond connectivity (H-bonds) for all conformational clusters across the druggable GPCRome. Of note, we observe substantial variation in mean pocket water across receptor types, ranging from ∼20 to 80 waters (mean = 43; **Supplementary Figure 26a, inset**). Likewise, we find substantial variation across the different conformational clusters within a given receptor (**Supplementary Figure 26a**) with −22% to 27% variation for 80% of clusters. This large variation in water occupancy indicates high variability in pocket volume which is consistent with our results in **Figure 3i**. This variation is also reflected in the water-mediated H-bond connectivity in the ligand binding pocket with −22% to 27% variation for 80% of clusters (**Supplementary Figure 26b**). Together, these results show that receptor dynamics can substantially alter both the water occupancy and the water-mediated H-bond connectivity in the pocket across conformational substates.

To this end, we also studied what type of pocket descriptors correlate and potentially drive the pocket’s hydration pattern (water occupancy and H-bond network, **Supplementary Figure 26c** and **d**). For this, we computed different descriptors using Fpocket^13^. Overall we find that the majority of descriptors show no or only weak correlations (spearman correlation < ±0.5). Among the descriptors showing the strongest correlations were pocket volume and accessible solvent area (ASA and ASA22), calculated using the two different probe sizes implemented in Fpocket, and the polarity of the accessible solvent area (Pol_asa and Pol_asa22). These results confirm that the pocket volume and accessible solvent area are the strongest predictors for pocket hydration in our study.

B) Mechanistic insights into structural determinants of pocket hydration.

***Movements of transmembrane (TM) helices can impact pocket volume and hydration pattern***

Large fluctuation in pocket hydration can also be attributed to receptor dynamics including movements of TM domains. The dopamine D2 receptor (D2R) provides a representative example of how receptor conformational changes influence pocket hydration and the appearance of distinct pockets and subpockets. Two distinct hydration clusters were identified, with markedly different numbers of water molecules. Cluster 0 (blue), derived exclusively from simulations initiated from active-state structures, contains an average of 46 water molecules in the orthosteric pocket, whereas cluster 1 (red), derived from simulations initiated from inactive-state structures, contains an average of 67 (**Supplementary Figure 27a**). The main structural difference between the clusters is the position of TM5 and TM6 (**Supplementary Figure 27b**). In cluster 1, both helices move outward from the orthosteric site, extending the pocket relative to cluster 0. This more open conformation is linked to higher water occupancy of the orthosteric pocket, as shown by the volumetric water maps (**Supplementary Figure 27c,d**). This case highlights how the water hydration pattern is linked to the activation state in a class A GPCRs.

***Interplay with membrane lipids***

A surprising observation in our study is that in some clusters the pocket hydration dropped to nearly zero, as for the GABA_B and FFA4 receptors. A structural inspection revealed that lipids penetrate into the binding pocket in these clusters (**Supplementary Figure 28a,b and c**). This is consistent with experimental evidence. For instance, lipid penetration into the transmembrane core of the GABA_B has been reported in the same orientation as in our simulations^14^, and the FFA4 receptor is similarly known to allow lipid penetration into its orthosteric site^15^. Together, these cases show that pocket hydration can also serve as a readout of other structural phenomena, such as lipid infiltration.

### Supplementary Note 5 - Detailed description of clustering of the conformational pocket space

Interestingly, the most populated cluster 0 (42.3%) is observed across different replicates of both active and inactive mAF MDs (**Figure 4a**). In contrast, the less sampled clusters 1 to 4 (2%, 6.5%, 3%, and 6%, respectively) are predominantly found in one specific replicate (e.g., cluster 1 only in the active replicate 1). The dominance of cluster 0 across multiple replicates and conditions suggests that this conformation represents a common stable state, while the presence of smaller, more specialized clusters indicates that alternative conformations may play roles in receptor activation and ligand recognition. Notably, the clustering results show a clear distinction between intra-cluster and inter-cluster conformations (**Figure 4b)**. The relatively low intra-cluster RMSD values indicate that frames within each cluster maintain a high degree of structural similarity, whereas the higher inter-cluster RMSD values suggest significant structural differences between clusters.

To confirm that these clustering results are robust rather than an artifact of the chosen distance metric or DBSCAN parameters, we systematically assessed both the RMSD⁴ transformation and the EPS/MIN_SAMPLES values used throughout this study.

#### Rationale for the RMSD⁴ transformation

Pairwise RMSD values between pocket conformations span a relatively narrow range in Å. When raw RMSD is used as the DBSCAN distance metric, even a modest neighborhood radius (EPS) is large enough to group virtually all frames into a single cluster. Re-running the clustering across all 402 receptors with untransformed RMSD confirms this: at the parameters used elsewhere in this study (EPS = 3, MIN_SAMPLES = 16), raw RMSD yields on average only 1.4 clusters and 0.5% noise per receptor, effectively collapsing all conformational diversity into one group (**Supplementary Figure 29b**). Raising RMSD to the 4th power re-scales the distance distribution, amplifying small but structurally meaningful differences between pocket conformations and making them accessible to DBSCAN.

#### Sensitivity to EPS and MIN_SAMPLES

We systematically evaluated all combinations of EPS (1–10 Å⁴) and MIN_SAMPLES (4–32) using the RMSD⁴ metric (**Supplementary Figure 29a**). Cluster count is stable at 4–7 clusters across a broad region of parameter space (EPS 3–10, MIN_SAMPLES 12–24), indicating that the reported results are not sensitive to the precise parameter choice within this regime. An inherent trade-off exists between noise and cluster resolution: increasing EPS or lowering MIN_SAMPLES reduces the noise fraction but merges structurally distinct pocket conformations into fewer, less differentiated clusters. The chosen parameters (EPS = 3, MIN_SAMPLES = 16) balance cluster resolution against noise.

### Supplementary Note 6. Impact of simulation software, membrane composition, or force field on GPCR dynamics and sampling

To assess whether the sampling of ultra-open conformations depends on the simulation software, membrane composition, or force field, we performed additional simulations under different conditions.

First, we evaluated whether simulations performed with ACEMD produced conformational distributions comparable to those obtained with OpenMM. We simulated the well-characterized active β2AR structure using ACEMD and compared its conformational distribution with that obtained using OpenMM. The overall distributions were comparable between the two simulation approaches (**Supplementary Figure 37a**), indicating that the appearance of the observed conformational states was not simply a consequence of the simulation software used.

Second, we addressed how membrane composition affects conformational sampling. Recent work has well documented that membrane lipids act as allosteric modulators of GPCRs^16^. To test this in our study, we mimicked lipid-raft conditions by adding 30% cholesterol to a POPC membrane. Cholesterol promotes lipid-chain condensation and ordering, increases lipid packing density, reduces lateral diffusion and increases bilayer thickness. These effects can increase membrane rigidity and alter the conformational dynamics of membrane proteins^17^. As expected, the presence of cholesterol substantially restricted the conformational sampling of the OR51G2 receptor compared with a 100% POPC membrane; that is, the receptor sampled the ultra-open conformations less frequently (**Supplementary Figure 37b**). These results further support the importance of lipids for GPCR dynamics and function, which should be taken into account when considering receptor function in different cell types or cell compartments.

Third, we tested how a different force field affects conformational sampling. Throughout this study we used the CHARMM36m force field, which yields receptor dynamics and core openings consistent with cryo-EM, DEER and smFRET data (AT1R and μOR; **Supplementary Figure 13a-f**). We also tested the AMBER force field, using the ff19SB, OPC and Lipid21 parameters. As the conformational distributions show, the AMBER simulation sampled a substantially narrower conformational space than the corresponding CHARMM simulation (**Supplementary Figure 37b**). This reduced sampling with AMBER agrees with observations previously reported by Victor et al.^18^. In conclusion, the CHARMM36m force field might be more appropriate for GPCR conformational space sampling.

***Method*:**

*Experimentally resolved structure retrieval*

A comprehensive list of all GPCR experimentally resolved structures available (PDBs) in GPCRdb was obtained (access date: November 2025). All selected structures were subsequently downloaded from the Protein Data Bank (PDB).

*Pairing of structures*

To enable structural comparisons, mAF models and PDBs, as well as PDBs against other PDBs, were paired in a one-to-one fashion based on receptor identity and annotated activation state. Only pairs corresponding to the same receptor and the same functional state were considered for downstream analyses.

*Structure alignment and RMSD calculation*

Structural alignments were performed using UCSF Chimera, aligning the backbone alpha carbon (Cα) atoms of the transmembrane (TM) helices. RMSD calculations for loop regions were then carried out using MDAnalysis (version 2.6.1)^19,20^. Only backbone atoms were considered. Segments with missing residues were excluded from the calculations. Residue annotations defining specific receptor regions, including TM helices and extracellular and intracellular loops, were obtained from GPCRdb^21,22^. PDBs that could not be retrieved, were not annotated or that lacked a given segment region were excluded from the corresponding segment-specific analyses.

## Method

*Simulation selection and comparison protocol.* For each mAF system, a corresponding GPCRmd simulation based on a crystallographic structure was selected in the same functional state, when available. Only GPCRmd systems meeting the following criteria were considered: (1) community-uploaded to GPCRmd, (2) 0.2 ns saving interval, (3) visually verified structural integrity, (4) apo form, (5) single-chain conformation, and (6) absence of mutations or chimeric modifications. Using these criteria, 49 receptors were selected, including 7 active and 42 inactive receptors, each simulated in three replicates, for a total of 147 GPCRmd trajectories.

*RMSF analysis.* Per-residue RMSF values were computed over the full simulation and averaged within each structural segment. ECL2, ECL3, and ICL3 were excluded due to incomplete representation in simulations based on experimentally resolved structures.

RMSF differences were calculated by pairing each of the three mAF replicates with each of the three GPCRmd replicates, yielding nine pairwise comparisons per receptor.

## Methods

***Distance measurement***

See methods section “Measuring receptor core opening” in the main manuscript.

***Sustained ultra-open system definition***

To identify key sequence and structural determinants, we investigated receptors that maintained ultra-open conformations for a substantial duration during the simulations, as defined: Trajectories were classified as sustained ultra-open if the inter-helical distance between transmembrane positions TM2 (2.46) and TM6 (6.37) exceeded 21 Å for a cumulative duration of > 200 ns across three 1000 ns replicates (3000 ns total simulation time), corresponding to a frame threshold > 6.67%.

**Sequence alignment and chemical property mapping**

G protein-coupled receptor (GPCR) sequence alignments were generated by mapping primary sequence residues to standardized generic position numbers (e.g., GPCRdb schemes) to build a unified cross-receptor alignment matrix. Columns with < 50% receptor coverage were dropped to exclude poorly annotated positions. Residues at retained positions were classified into distinct functional property groups: hydrophobic ( L, I, V, M, F, W, A, C, P, G); polar ( N, Q, S, T, Y); positively charged ( K, R, H); negatively charged ( D, E).

**Statistical enrichment analysis**

To identify statistically significant positional differences in sustained ultra-open systems, position-wide residue distribution shifts were evaluated using chi² contingency tests of independence (scipy.stats.chi2_contingency). Specific property group enrichment or depletion per position was assessed using two-tailed Fisher’s exact tests (scipy.stats.fisher_exact). All p-values across positions were adjusted for multiple testing using the Benjamini–Hochberg False Discovery Rate (FDR) procedure (statsmodels.stats.multitest.multipletests).

**Mutagenesis and molecular dynamics simulations**

In silico mutagenesis of the β2AR was performed in PyMOL by replacing native residues at positions 6.40 and 6.44 with the most frequent residues identified in the sustained ultra-open profiles. Prior to system assembly, internal water networks were incorporated using the HomolWat protocol^23^. Molecular dynamics (MD) simulations were conducted in ACEMD (version 4.0.17) using the CHARMM36m force field^24^, TIP3P water model^25^, pure POPC lipid bilayers^26^, and physiological ion concentrations. Production runs consisted of three independent 1 μs replicates per system.

## Method

*Distance thresholds for state classification*

To classify the mAF models state along the simulations, we established thresholds based on the inter-helix distances between TM2 (residue 2.46) and TM6 (residue 6.37) using experimentally resolved structures already classified as active, intermediate or inactive state^10^. Thresholds were calculated for each class (i.e., A, B1, B2, C), though only class A had enough experimentally resolved structures to establish consistent thresholds. Consequently, our subsequent analysis focused exclusively on class A receptors.

*Trajectory analysis*

To reduce computational load and facilitate efficient analysis, simulation trajectories were downsampled using a stride of 10, resulting in a final dataset of 500 frames per simulation. The TM6-TM2 inter-helix distance was measured for each frame to classify the receptor’s conformational state. This distance was then compared to the established cutoffs to categorize the receptor into active-, inactive-like, or intermediate at each time point.

*Furthest state reached per receptor system*

The percentages shown in the circular plot represent the furthest conformational state reached by each receptor system. Systems that do not start in the “correct” state (i.e., open for active and closed for inactive) are excluded from this analysis.

**Detailed method:** The ligand set combines the 60 efficacy-classified β2AR ligands that Costanzi and Vilar^27^ used to test state-selective retrieval with additional compounds curated from literature and databases. Compounds were placed on an efficacy scale, with the 15% of isoproterenol maximum cut separating agonists from blockers. 123 ligands from both sources were scaffold clustered (Butina, Morgan r = 2, Tanimoto 0.65) to 86 non-redundant compounds, with classes balanced by bootstrap resampling (35 + 35) so that AUC = 0.5 is exactly chance. Ligands were docked with Glide SP (flexible ligand, rigid receptor) replicating the approach of Constanzi and Vilar.

**Explanation:** To investigate whether the functional profiles of retrieved ligands correlate with the activation states of the corresponding receptor clusters, we focused on the retrospective β2AR benchmark (Figure 4). However, we found that a substantial fraction of the known binders lacked reliable functional annotations. Therefore, we compiled a dataset of non-redundant ligands with experimentally established functional profiles (86 ligands, see Supplementary Table 7 and Detailed Methods). Following the approach described by Costanzi and Vilar^27^, we evaluated the ability of specific β2AR receptor states to preferentially retrieve agonists or blockers (antagonists and inverse agonists) in virtual screening. Specifically, we ranked the ligands according to their docking scores and calculated the area under the receiver operating characteristic curve (ROC-AUC), which represents the probability that a randomly selected agonist is ranked above a randomly selected blocker, or vice versa, depending on the classification direction.

Our ligand dataset was docked against experimental structures representing the inactive (2RH1, 3NY8) and active (3P0G) states, as well as representative structures from our inactive (c0, c3) and active-like (c1, c2) mAF-MD clusters. Neither the experimental inactive structures (2RH1 and 3NY8) nor the inactive mAF-MD clusters showed statistically significant preferential enrichment of blockers. Similarly, the active-like mAF-MD clusters (c1 and c2) did not exhibit significant preferential enrichment of agonists. Among all structures evaluated, only one experimentally determined active-state structure (3P0G) showed statistically significant enrichment of agonists. Taken together, these results suggest that the receptor activation state alone might not necessarily predict its ability to preferentially enrich agonists over antagonists or inverse agonists, consistent with previous reports (citations).

Several factors may explain this lack of a clear relationship between receptor activation state and ligand pharmacological activity: First, ligand mechanisms of action are inherently complex and cannot always be directly inferred from the receptor conformation to which a ligand binds. For instance, agonists may act through conformational selection, preferentially binding to pre-existing active states, but they may also bind to intermediate or even inactive conformations and subsequently promote receptor activation through induced conformational changes. Consequently, the ability of molecular docking to discriminate between agonists and antagonists may be intrinsically limited, depending on the receptor, ligand, and underlying activation mechanism. Second, the pharmacological classification of compounds is not always consistent across studies, as ligand efficacy and functional annotations can vary depending on the experimental assay, cellular context, and functional readout used.

In conclusion, given that even experimentally determined structures with ligand-preorganized binding pockets may retrieve both agonists and antagonists without a clear preference, we would not necessarily expect our mAF-MD conformations to exhibit greater discriminatory power. This is consistent with the findings of Lyu et al.^28^, who docked a billion-scale compound library against an active-state cryo-EM structure and an inactive-like AlphaFold2 model of the 5-HT2A receptor. Both screening campaigns yielded agonists and antagonists, with the most potent agonists emerging from the inactive-like model. We also acknowledge that previous studies on the β2AR reported successful enrichment of agonists, antagonists, or inverse agonists depending on the activation state of the receptor structure used for screening^29^.

## Supplementary Figures

**Supplementary Figure 1.**
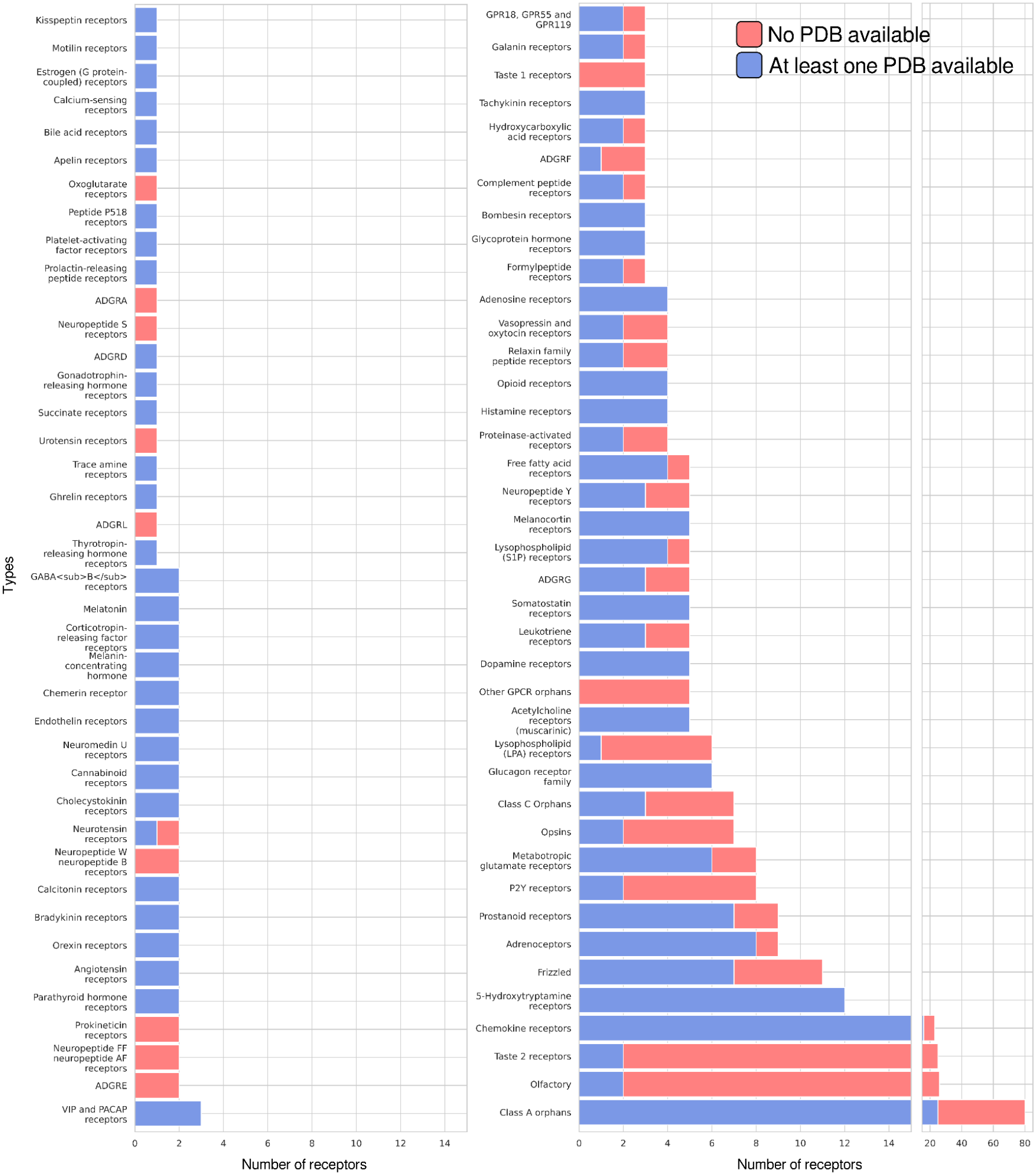
Distribution of receptors across GPCR types. Class A orphans form the largest group, with 80 receptors (31% resolved). This is followed by olfactory receptors (n = 26, 8% resolved), Taste 2 receptors (n = 25, 8% resolved), and chemokine receptors (n = 23, 70% resolved). All other types contain 12 or fewer receptors.

**Supplementary Figure 2.**
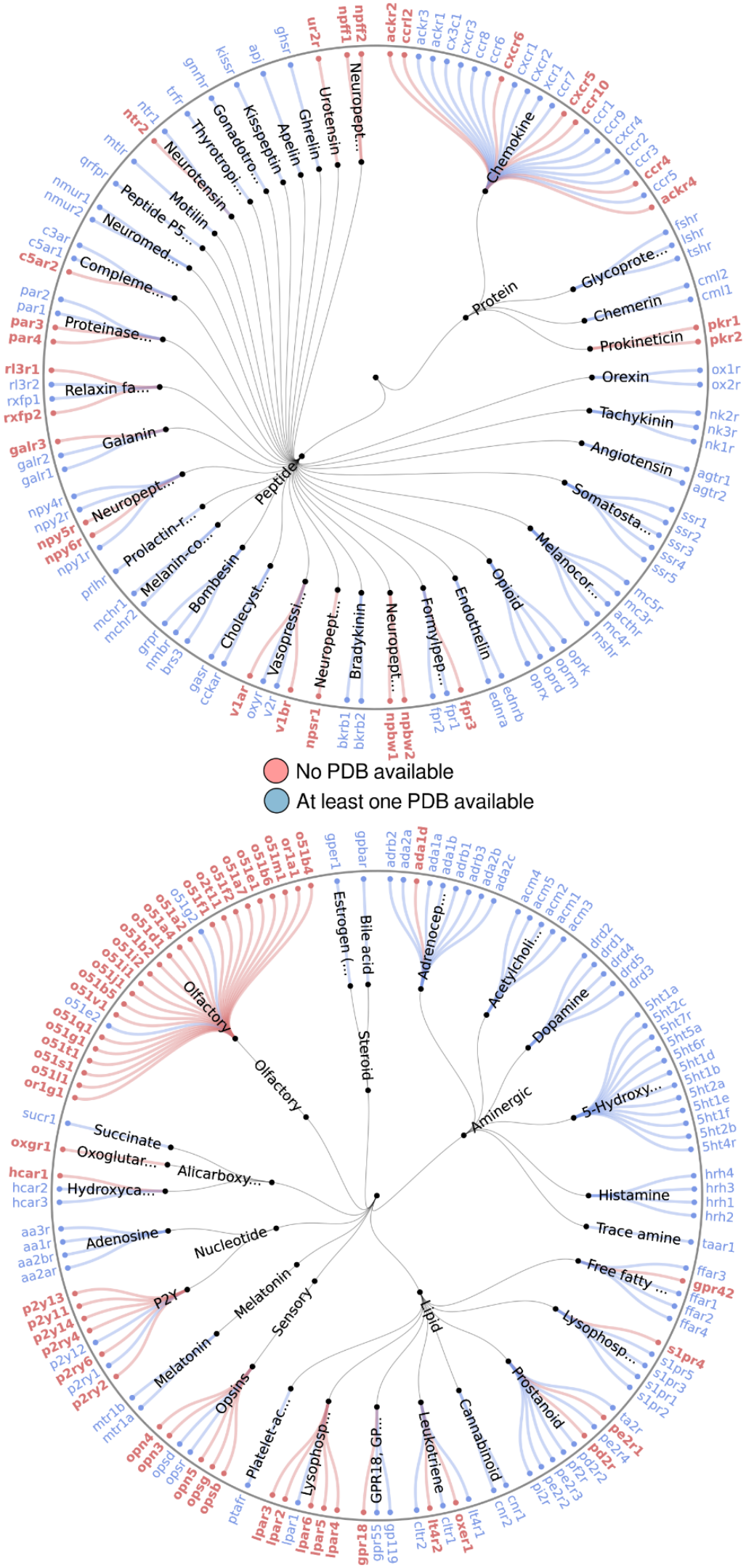
Phylogenetic representation of non-orphan Class A GPCRs. 33.2% of them remain unresolved.

**Supplementary Figure 3.**
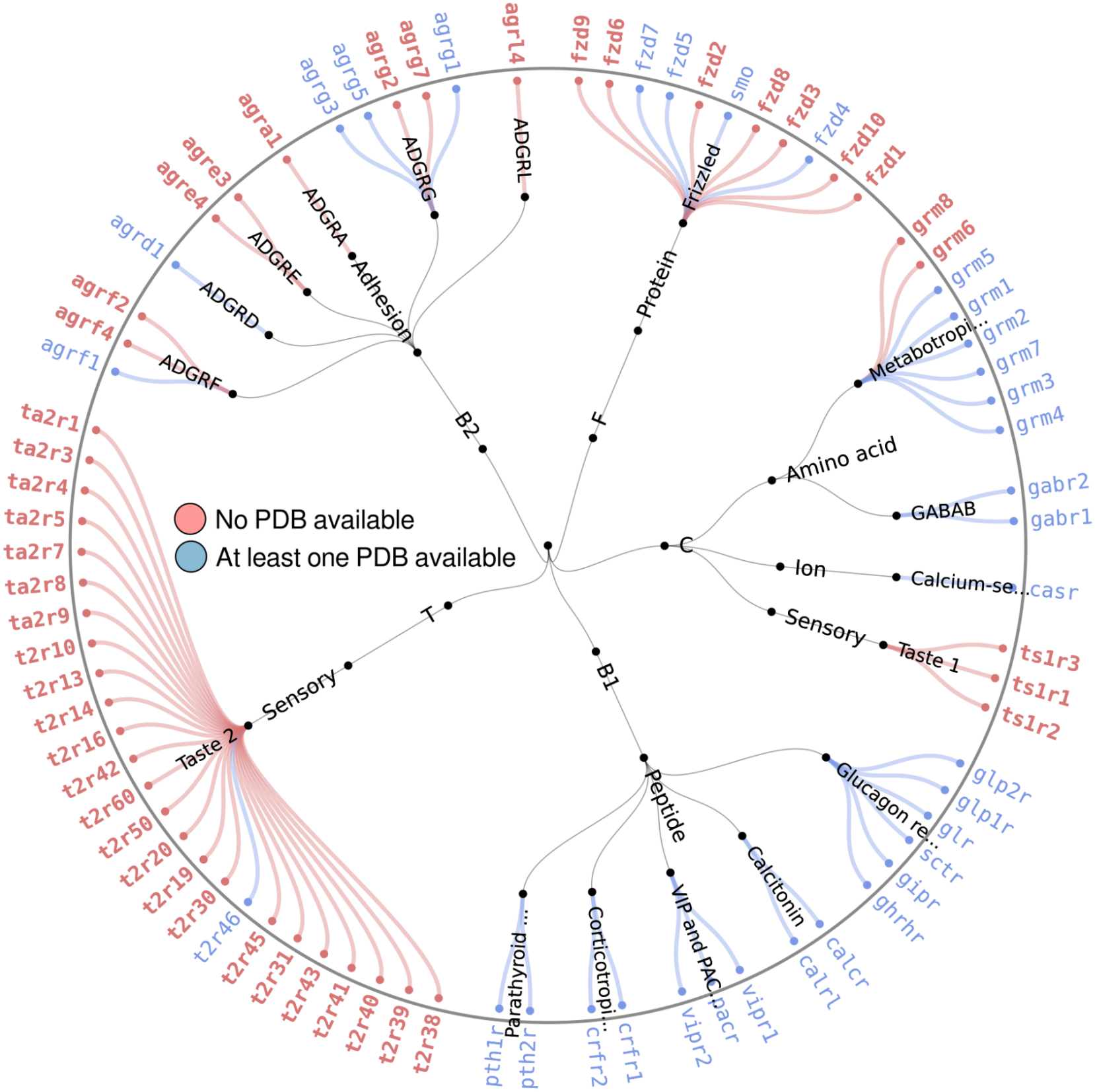
**Phylogenetic representation of classes B1, B2, C, T and F GPCRs**. 44 of these receptors remain unresolved.

**Supplementary Figure 4.**
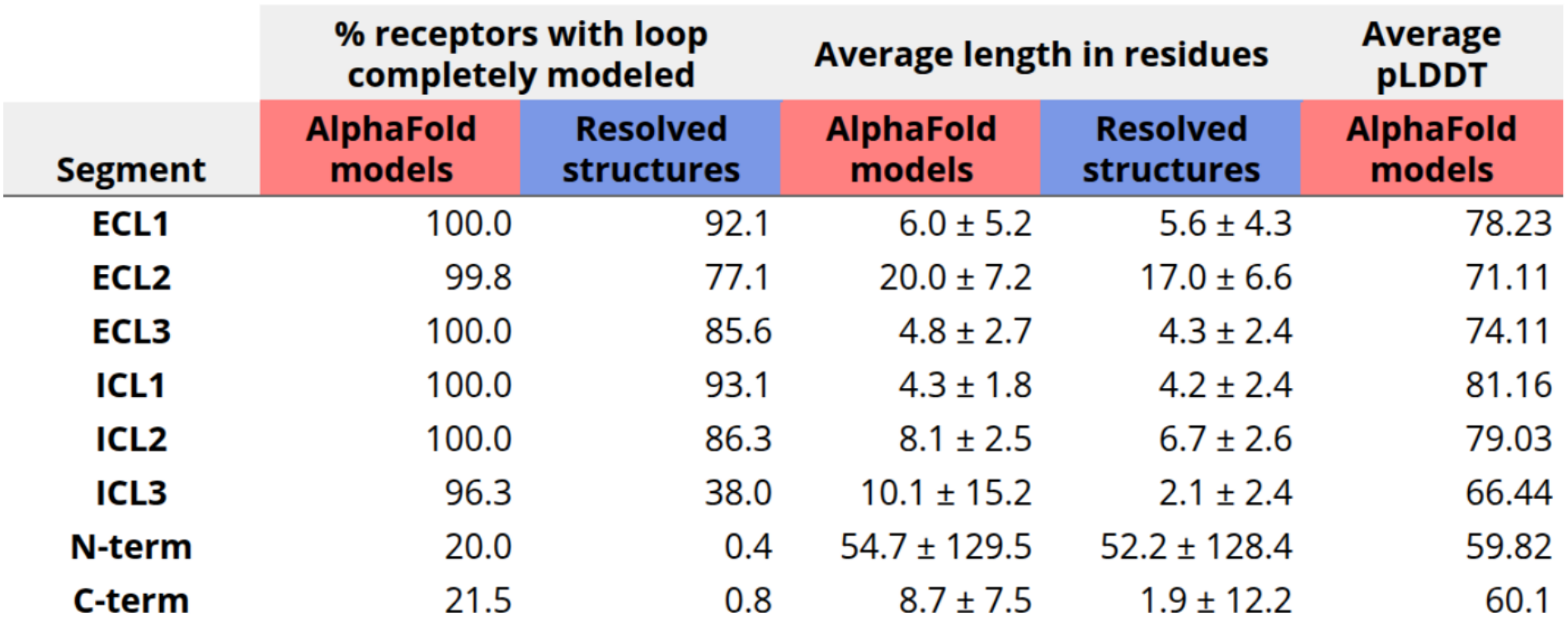
Coverage, length, and confidence of intracellular (ICL) and extracellular (ECL) loops, as well as N- and C-terminal regions, in mAF models compared to experimentally resolved structures. Nearly all mAF models retain complete loop structures, including functionally critical regions that are often missing in experimentally resolved structures due to limitations in experimental resolution. Short loops (<10 residues), such as ECL1, ECL3, ICL1, and ICL2, are fully retained in mAF models. Longer and more flexible loops, including ECL2 (∼20 residues) and ICL3 (∼10 residues), are also well represented, with 99.8% and 96.3% of models retaining them, respectively. In contrast, the N- (20%) and C-terminal (21.5%) regions are frequently incomplete, reflecting their greater length and largely unstructured nature.

**Supplementary Figure 5.**
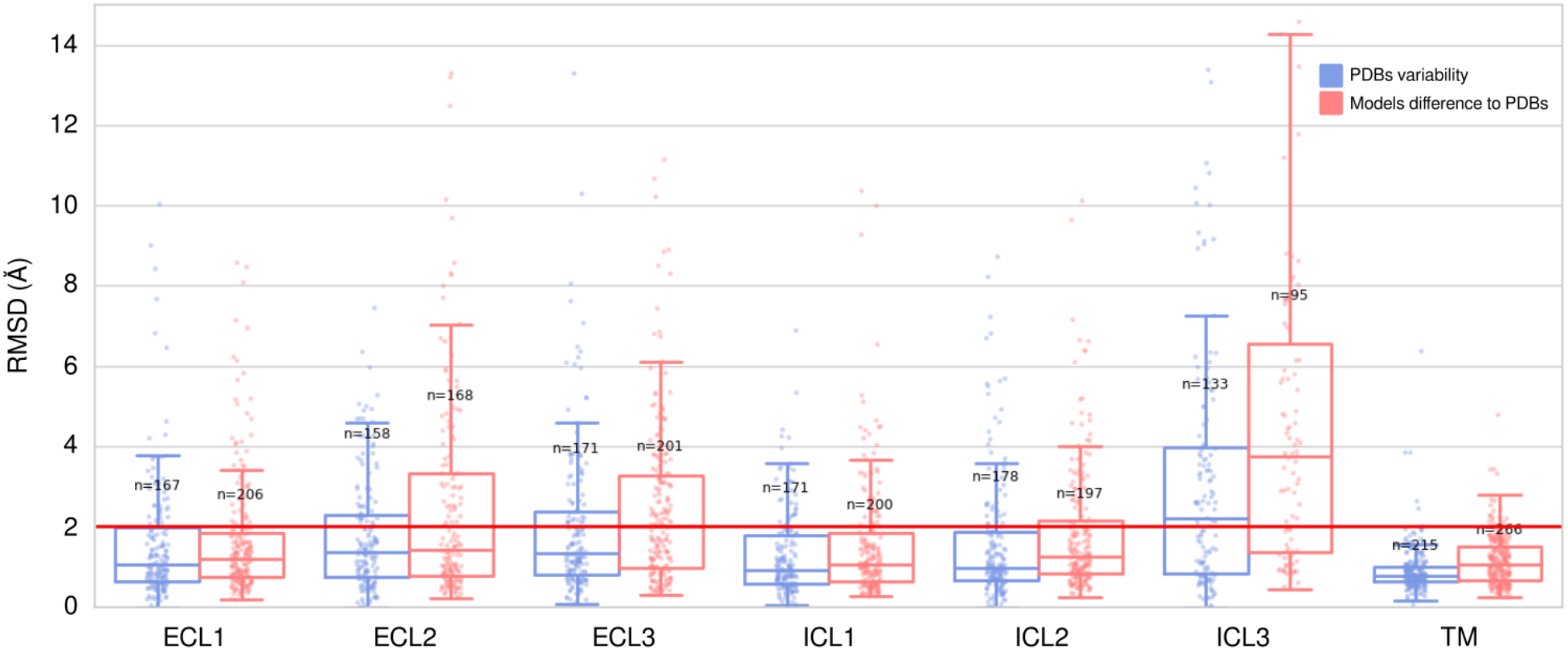
Performance of MultiState-AlphaFold (mAF) models against experimentally resolved structures (PDB). For structures sharing the same annotation state, root-mean-square deviation (RMSD) values were computed for each receptor segment by comparing: (i) mAF models to experimentally resolved structures, to assess model performance (models difference to PDBs, salmon); and (ii) PDBs to other PDBs, providing a baseline measure of intrinsic structural variability across receptor segments (PDBs variability, blue). The centre line in boxplots represents the median while the box boundaries extend from the first (25%) and third (75%) quartile, representing the interquartile range (IQR). Boxplot whiskers extend to 1.5 × IQR.

**Supplementary Figure 6.**
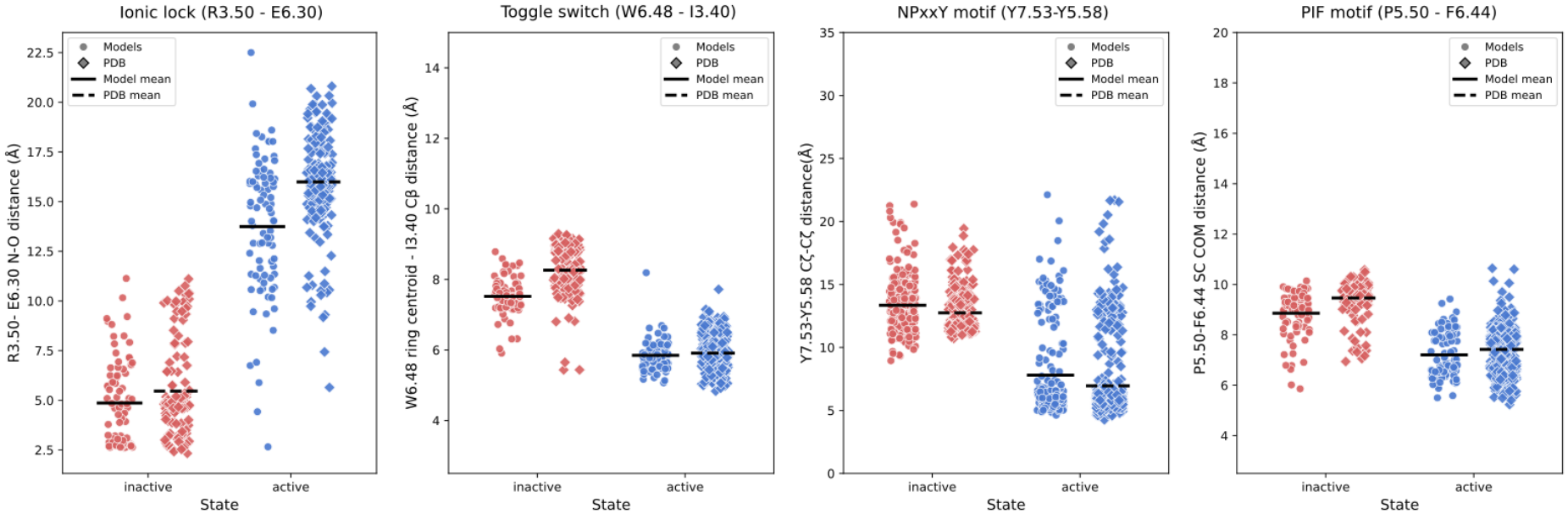
mAF starting models reproduce the experimental microswitch states of the class A GPCRome. Comparison of the four canonical activation microswitches between the multistate AlphaFold (mAF) starting structures used to seed the simulations and experimentally determined PDB structures (inactive state in red, active state in blue). Within each state, mAF model values are shown on the left (circles, solid mean line) and PDB values on the right (diamonds, dashed mean line); each point is a single measurement from one class A receptor that possesses the required residues, taken from the corresponding starting structure (one value per receptor and state) or experimental structure. **a)** Ionic lock. Minimum distance between the guanidinium nitrogen atoms of R3.50 and the carboxylate oxygen atoms of E/D6.30 (N–O distance, Å). The inactive mAF models form the ionic lock (short N–O distances), whereas the active mAF models adopt the broken-lock distances characteristic of G protein–coupled conformations, matching the inactive and active PDB references. **b)** Toggle switch. Distance between the aromatic ring centroid of W6.48 (5-membered indole ring) and the Cβ atom of I3.40 (Å), reporting on the rotational state of the CWxP motif in TM6. The mAF models recover the state-dependent W6.48–I3.40 contact, with closer packing in active-state models, in agreement with PDB structures. **c)** NPxxY motif. Cζ–Cζ distance between Y7.53 and Y5.58 (Å), a measure of the YY-network geometry at the cytoplasmic ends of TM7 and TM5. The mAF models reproduce the compact active-state and extended inactive-state contacts seen in the corresponding PDB structures. **d)** PIF motif. Side-chain centre-of-mass (COM) distance between P5.50 and F6.44 (Å), one of the three pairwise contacts within the hydrophobic PIF connector triad (P5.50/I3.40/F6.44). Active-state mAF models show the decreased P5.50–F6.44 COM distance associated with inward packing of the PIF triad upon activation, consistent with PDB structures. *List of simulated receptors and PDBs plotted is found in **Supplementary Table 10**.

**Supplementary Figure 7.**
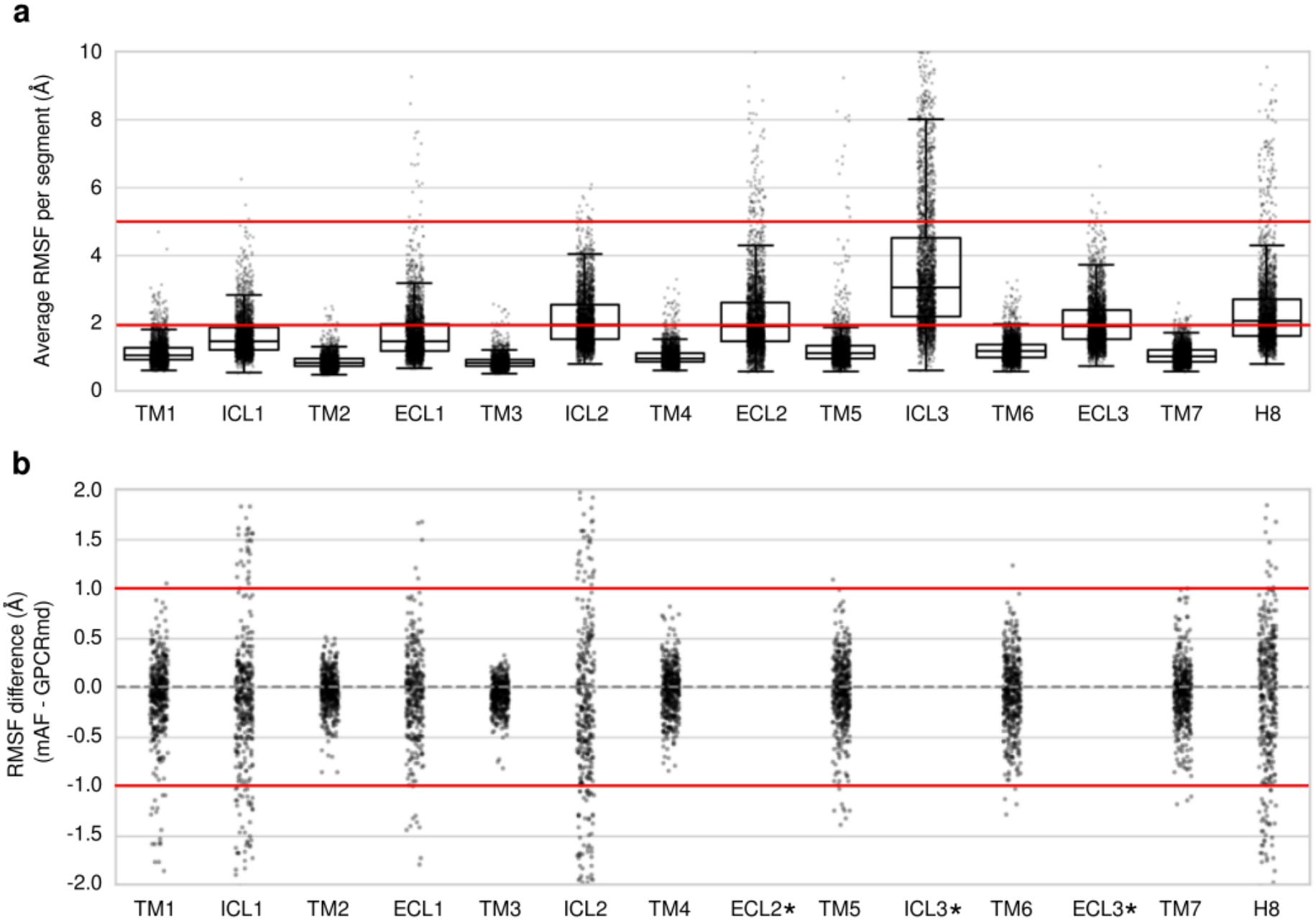
Validation of receptor dynamics. **a)** Conformational variability of GPCR segments in mAF-derived systems. Each point represents the average root-mean-square fluctuation (RMSF) of the segment residues for a single trajectory. The centre line in boxplots represents the median while the box boundaries extend from the first (25%) and third (75%) quartile, representing the interquartile range (IQR). Boxplot whiskers extend to 1.5 × IQR. **b)** Comparison of receptor dynamics between mAF GPCR systems and experimentally resolved structures. Differences in RMSF were computed between mAF models and simulations initiated from experimental structures for 49 different systems. (**\***) ECL2, ECL3, and ICL3 are not shown because these regions are frequently unresolved in experimental structures, precluding a fair comparison.

**Supplementary Figure 8.**
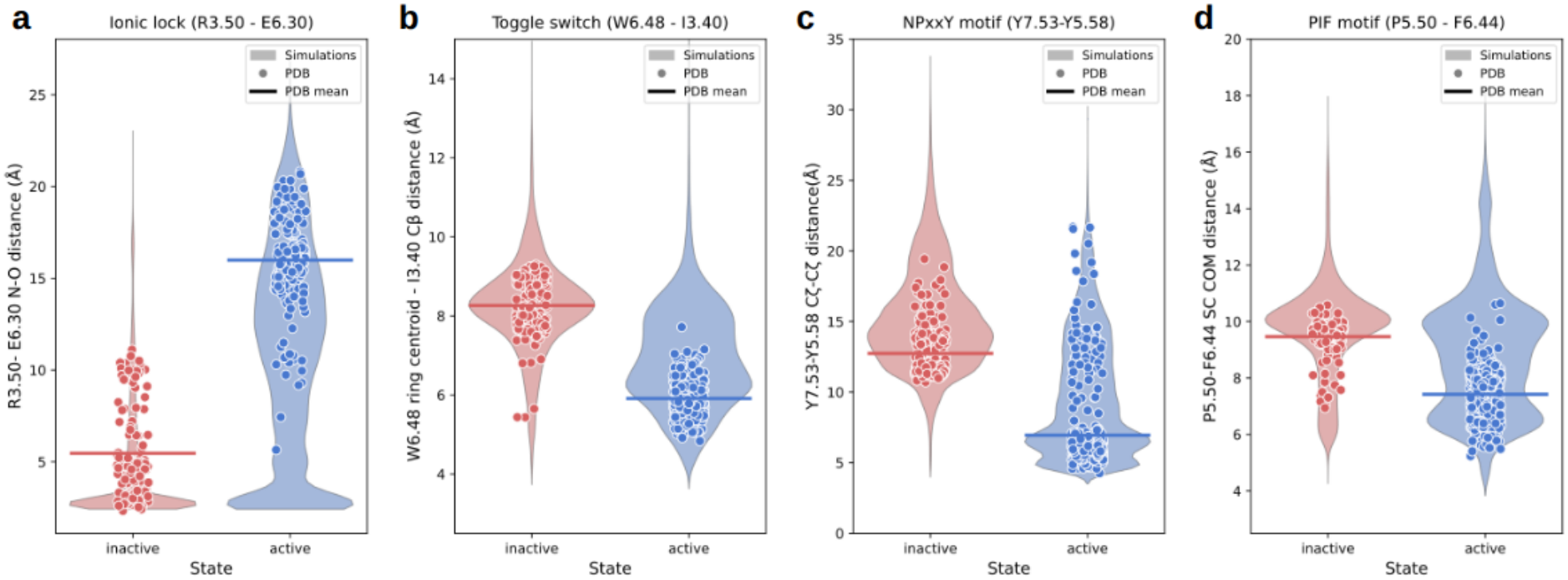
Sampling the microswitch space in the class A GPCRome. Violin plots show the distribution of microswitch distances sampled across mAF–MD simulations (inactive state in red, active state in blue), with individual PDB reference values overlaid as dots and PDB means indicated by horizontal lines. Each panel aggregates measurements from all class A receptors that possess the required residues, sampled at every 10th frame across three independent replicates per state. **a) Ionic lock**. Minimum distance between the guanidinium nitrogen atoms of R3.50 and the carboxylate oxygen atoms of E/D6.30 (N–O distance, Å). Formation of the ionic lock, a hallmark of the inactive receptor state, is reflected by short N–O distances in the inactive distribution, whereas active-state simulations recover the broken-lock distances characteristic of G protein-coupled conformations, consistent with experimentally resolved PDB structures. **b) Toggle switch**. Distance between the aromatic ring centroid of W6.48 (5-membered indole ring) and the Cβ atom of I3.40 (Å). The toggle switch reports on the rotational state of the CWxP motif in TM6; closer W6.48–I3.40 contacts are associated with receptor activation as TM6 undergoes its outward displacement. **c) NPxxY motif.** Cζ–Cζ distance between Y7.53 and Y5.58 (Å), a measure of the YY-network geometry at the cytoplasmic ends of TM7 and TM5. Rearrangement of this inter-helix contact upon activation is a conserved readout of the NPxxY conformational switch. **d) PIF motif.** Side-chain centre-of-mass (COM) distance between P5.50 and F6.44 (Å), one of the three pairwise contacts within the hydrophobic PIF connector triad (P5.50/I3.40/F6.44). Decreased P5.50–F6.44 COM distance in active-state simulations reflects the inward packing of the PIF triad associated with TM6 rotation upon receptor activation. *List of simulated receptors and PDBs plotted is found in **Supplementary Table 10**.

**Supplementary Figure 9.**
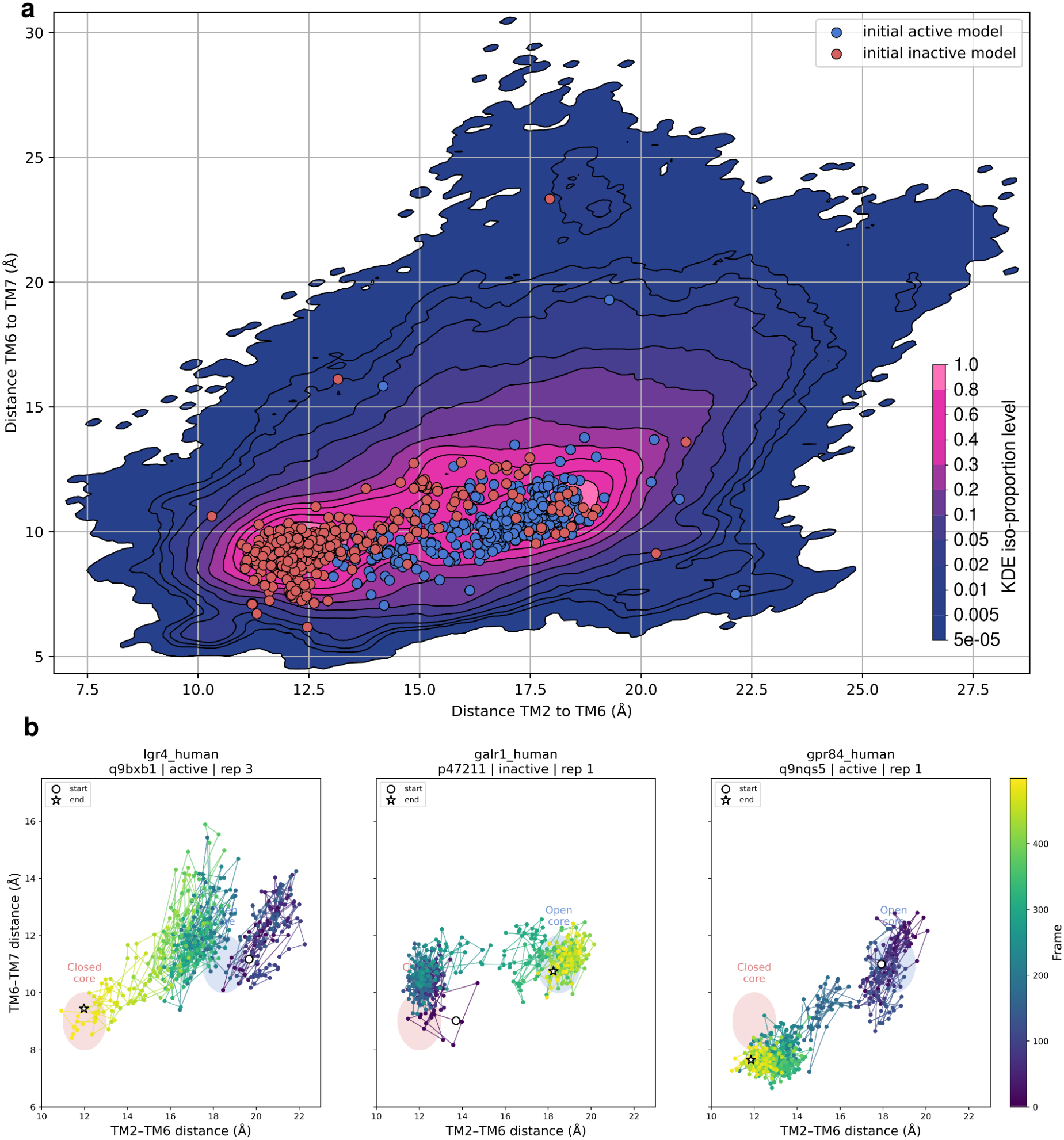
Initial coordinates and state transitions in the conformational landscape of intracellular opening. **a)** Conformational landscape of all simulated trajectories, shown as a kernel density estimate over the two intracellular-opening coordinates (TM2–TM6 distance, x-axis; TM6–TM7 distance, y-axis; Cα–Cα distances at the generic numbering positions defined in Methods). Warmer colors indicate higher sampling density. Overlaid points mark the opening values of the initial models used to seed the simulations, colored by starting state (blue, initial active models; red, initial inactive models). The initial coordinates occupy a narrow, mutually overlapping region, whereas the sampled density extends well beyond it, indicating that the spread of conformational sampling is not constrained by the starting coordinates. **b)** Example trajectories illustrating spontaneous transitions between states, plotted on the same opening coordinates. Three representative simulations are shown (receptor name, UniProt ID, starting state and replicate indicated above each panel). Each point is one frame, colored by simulation time (color bar, frame index; circle, start; star, end). Shaded reference regions denote the closed-core (red) and open-core (blue) conformations. These traces show receptors departing from the active-core region in which they were initialized and progressing toward the closed-core region within the simulated timescale (lgr4_human, gpr84_human) or vice versa (galr1_human)

**Supplementary Figure 10.**
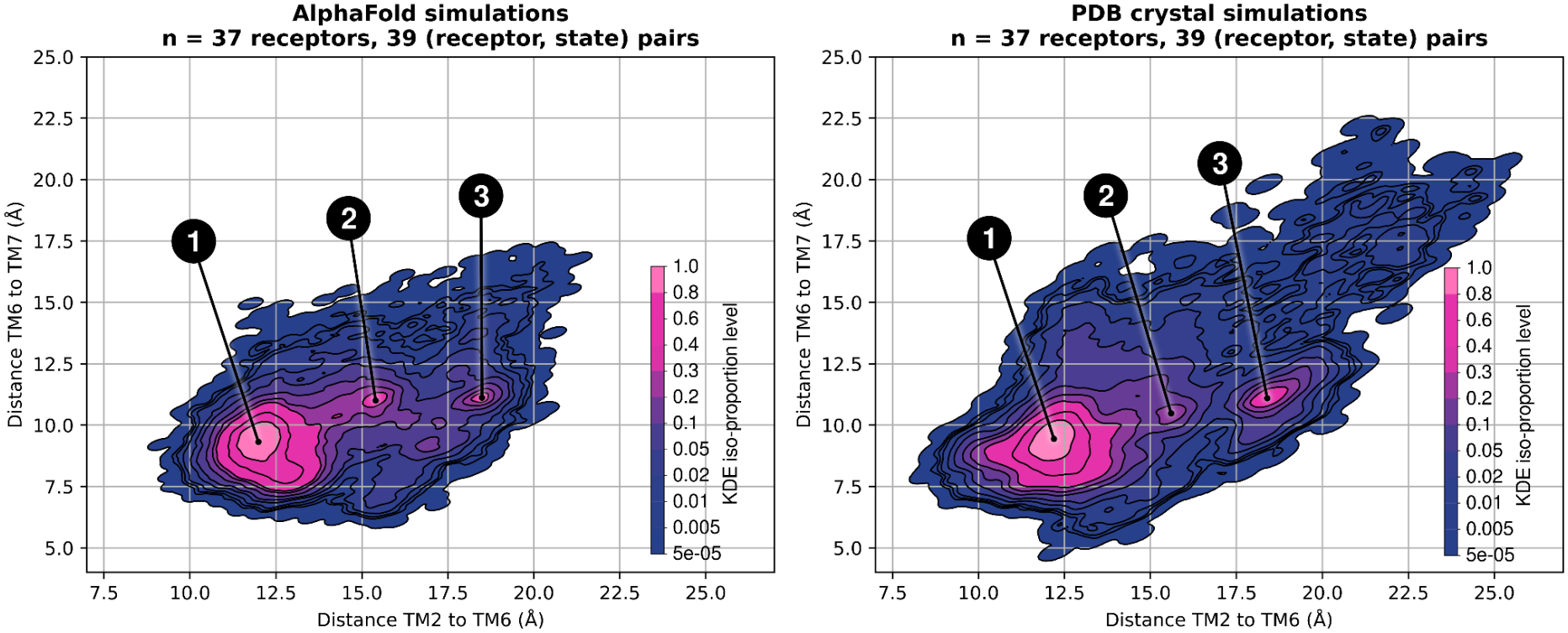
Comparison of intracellular opening conformational landscapes between AI-seeded and crystal structure-seeded MD simulations. a, **b)** Two-dimensional kernel density estimates (KDE) of the conformational space sampled by **(a)** AI-seeded MD simulations starting from multistate AlphaFold (mAF) models and **(b)** MD simulations starting from experimentally resolved PDB crystal structures deposited in GPCRmd. The conformational landscape is projected onto the Cα–Cα distance between TM2 and TM6 (x-axis) and between TM6 and TM7 (y-axis), which together measure the degree of intracellular core opening, a key geometric feature for engaging intracellular signaling partners. Only matched (receptor, state) pairs for which both datasets contain valid distance measurements are included (n = 37 receptors, 39 (receptor, state) pairs, spanning GPCR classes A, B1, C, and F). Both AI-seeded and crystal structure-seeded MD simulations sample overlapping conformational distributions, demonstrating that mAF-seeded trajectories recapitulate the conformational landscape observed in simulations initialized from experimentally determined structures. Inactive, intermediate, and active states are labeled 1, 2, and 3, respectively.

**Supplementary Figure 11.**
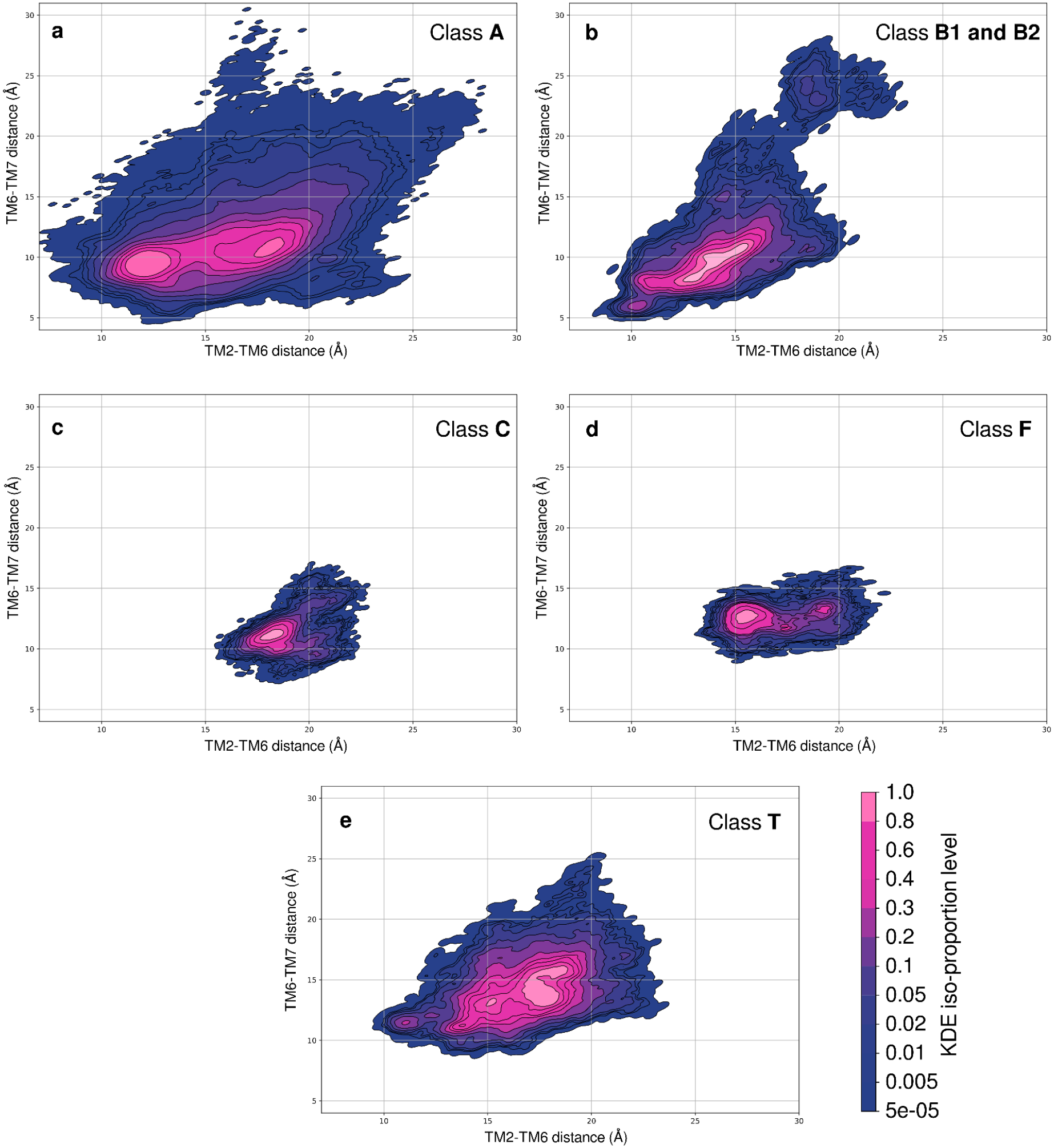
Class-specific conformational landscape based on the degree of core opening. Kernel density estimates of all simulation frames for **a)** class A, **b)** classes B1 and B2, **c)** class C, **d)** class F and **e)** class T, plotted over the TM2–TM6 (x axis) and TM6–TM7 (y axis) Cα–Cα distances at the Generic numbering positions defined in Methods (class-specific positions from Supplementary Table 9). Warmer colors indicate higher sampling density. Class A samples the broadest range of core openings; classes B1/B2 additionally reach a separated population at large TM6–TM7 distances; classes C and F sample more restricted core conformations.

**Supplementary Figure 12.**
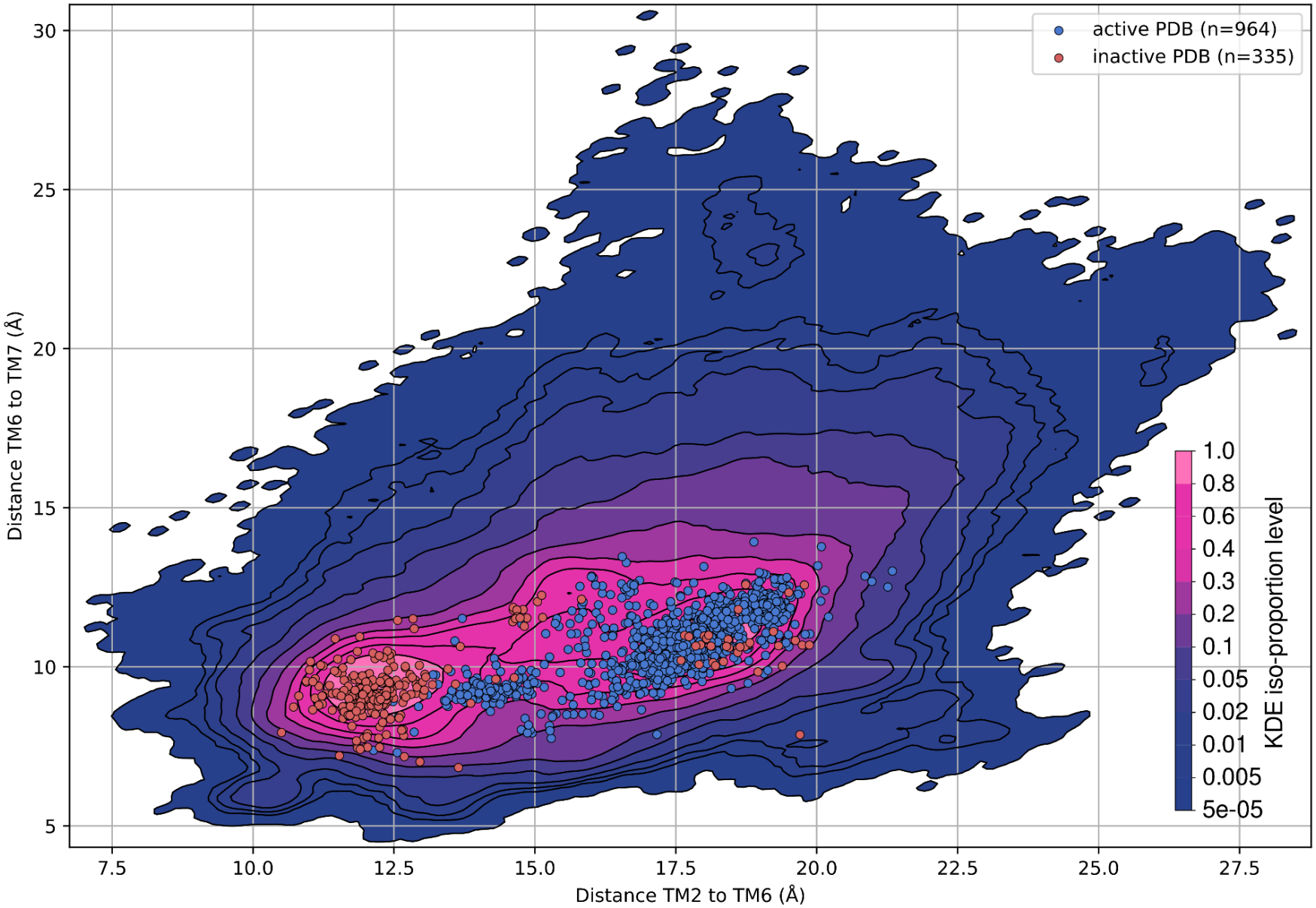
Experimental structure coverage of the sampled conformational landscape. Conformational landscape of all simulated trajectories, shown as a kernel density estimate over the two intracellular-opening coordinates (TM2–TM6 distance, x-axis; TM6–TM7 distance, y-axis; Cα–Cα distances at the Generic numbering positions defined in Methods). Warmer colors indicate higher sampling density. Overlaid points mark the values of experimental structures, colored by activation state as annotated in GPCRdb. The “dark conformational space” refers to regions of the sampled receptor-core landscape that is rarely seen in experimentally solved structures, including alternative closed, intermediate and open states.

**Supplementary Figure 13.**
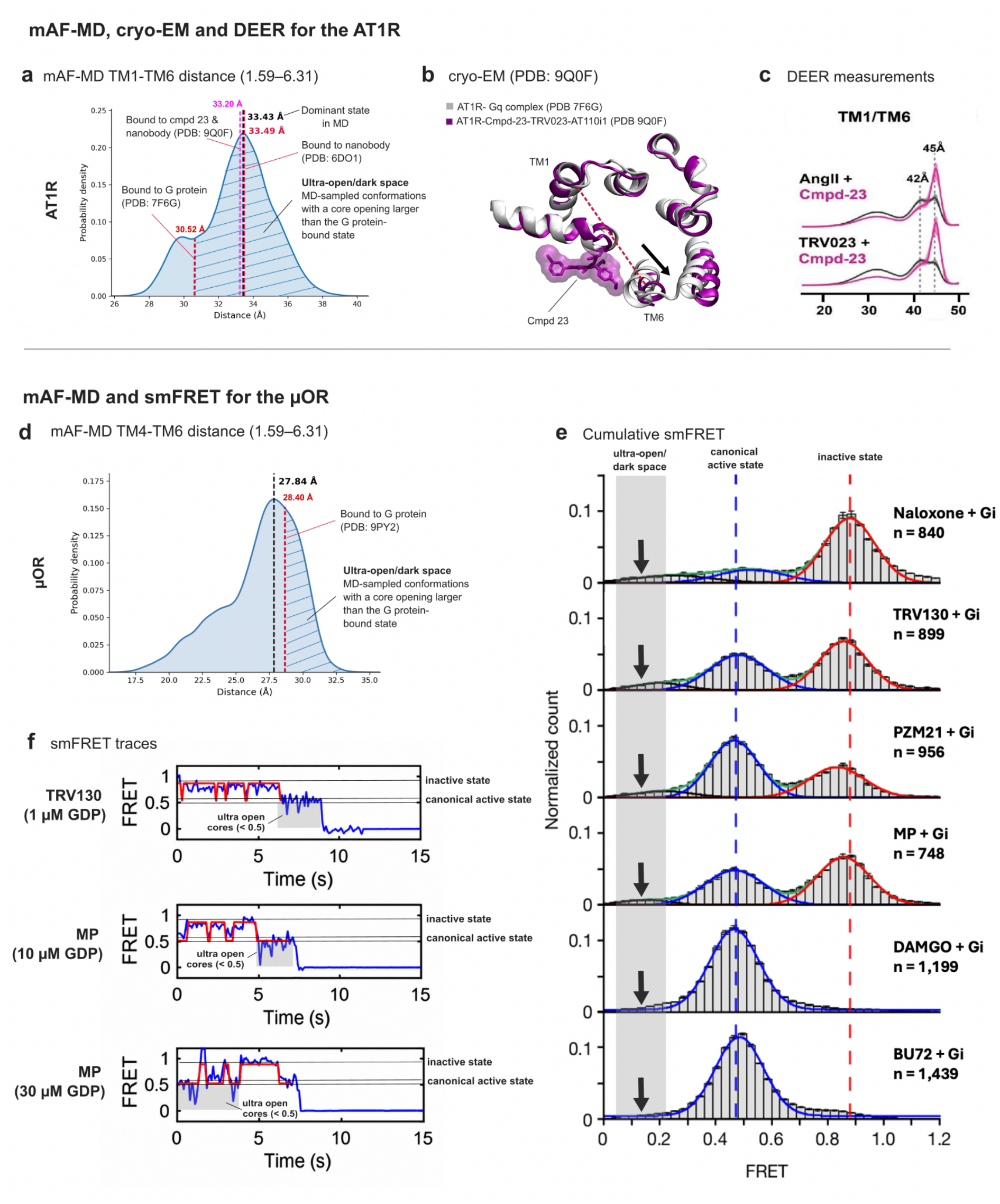
TM6 flexibility results in intracellular core openings larger than the dominant state. **a)** The distribution of intracellular core opening sampled by mAF-MD for the AT1R (TM1–TM6 distance, residues 1.59–6.31) reveals that conformations with larger openings than those observed in the G protein-bound state (hatched region) are accessible due to TM6 flexibility. **b)** Superimposition of the AT1R in complex with Gq (white, PDB 7F6G) with AT1R in complex with cmpd 23 (PDB 9Q0F). Cmpd 23 shifts TM6 to larger TM1-TM6 distances. **c)** DEER measurements show that in the presence of cmpd-23 a second peak with larger TM1-TM6 distances is stabilized in the AT1R (image adapted from Liu et al ^8^, Figure 4b). **d)** The distribution of intracellular core opening sampled by mAF-MD for the μOR (TM4–TM6 distance, residues 4.38–6.26) reveals that conformations with larger openings than those observed in the G protein-bound state (hatched region) are accessible due to TM6 flexibility. **e)** Cumulative FRET profiles show lower-than-Gi bound FRET efficiencies (black arrows), which are depleted at higher ligand efficacies (Naloxone < TRV130 < PZM21 < MP < DAMGO < BU72). Image adapted from Zhao et al. ^9^, Fig. 4. This data is in accordance with the existence of receptor conformations with TM6 outward tilts larger than the G protein bound state (i.e., ultra-open conformations). The canonical active state is represented by FRET level of ∼0.5-0.6, inactive μOR as a FRET level of ∼0.9. **f)** Examples of smFRET traces for the μOR showing rare transient excursions to very low FRET states (highlighted by grey boxes), indicating conformations with intracellular core opening larger than the G protein bound state. The canonical active state is represented by FRET level of ∼0.5-0.6, inactive μOR as a FRET level of ∼0.9. Importantly, FRET efficiency recovers from these levels ruling out loss of intensity due to photobleaching. Image adapted from Zhao et al. ^9^, Supplementary Figure 5.

**Supplementary Figure 14.**
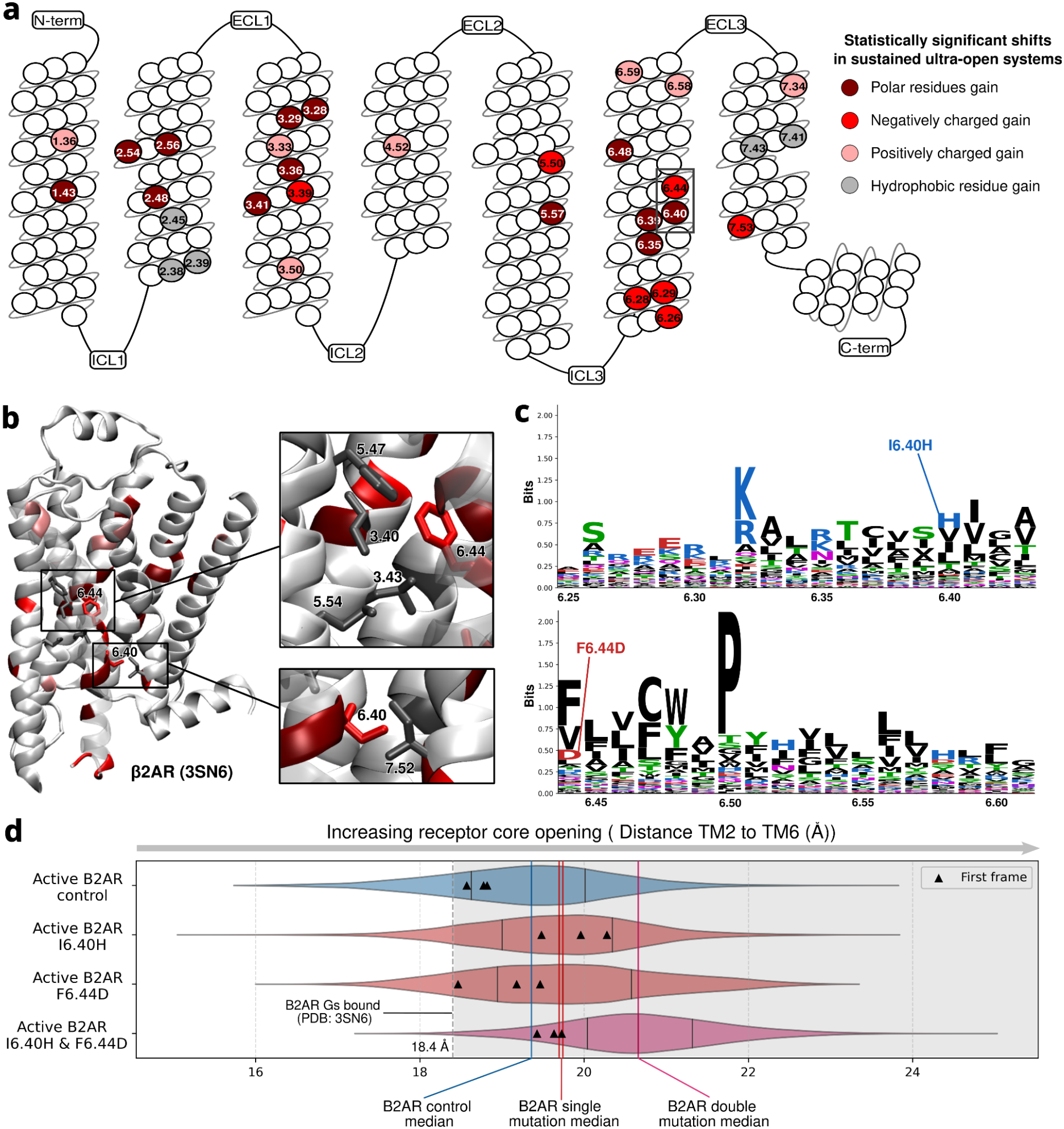
Sequence signatures in sustained ultra-open receptor states. **a)** Structural mapping of residues that differ significantly in sequence between sustained ultra-open and control systems. Residues associated with increased hydrophobicity are shown in gray, whereas residues associated with increased polarity or positive or negative charge are shown in different shades of red. **b)** Mapping of sequence differences between sustained ultra-open and control systems onto the active β2AR structure (PDB: 3SN6), using the same color scheme as in (a). Close-up views highlight residue 6.44, which forms hydrophobic contacts with residues 3.40 and 3.43 in TM3 and residues 5.47 and 5.54 in TM5, and residue 6.40, which forms a hydrophobic contact with residue 7.52 in TM7. **c)** Sequence alignment showing highly occurring residues for the group of receptors with sustained ultra-open conformations, highlighting mutations I6.40H in blue and F6.44D in red. **d)** Mutation impact on β2AR core opening, shown as distributions of TM2–TM6 distances. From top to bottom: control β2AR (blue), the single mutants I6.40H and F6.44D (red), and the double mutant I6.40H/F6.44D (pink). Initial-frame distances are indicated by triangles, with one triangle shown for each of the three replicates. The grey area denotes the space of ultra-open conformations for the β2AR. Median distances are extended across each distribution and colored according to system type. We find that single mutations, and even more so the double mutation, shift the median TM2-TM6 distance to the right, indicating increased sampling of ultra-open receptor core conformations over time compared to the WT receptor.

**Supplementary Figure 15.**
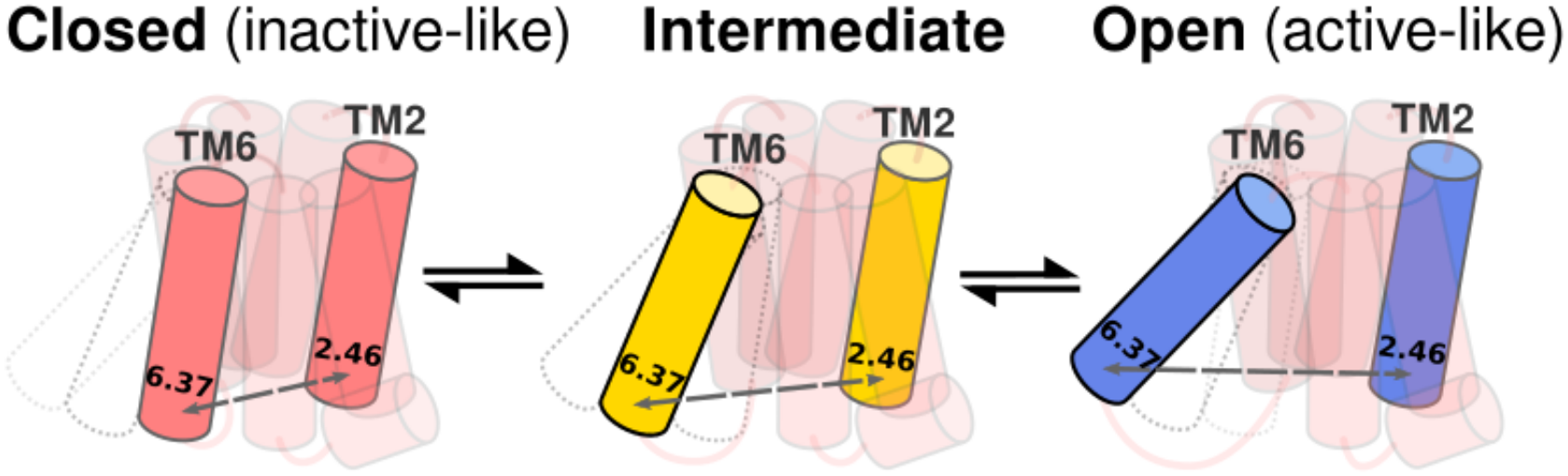
Intracellular core breathing. GPCR activation is characterized by the outward movement of transmembrane helix 6 (TM6) relative to TM2, shifting from a closed (inactive-like) to an intermediate and then an open (active-like) conformation. The TM6-TM2 inter-helix distance (residues 6.37 and 2.46 in class A) is used to determine the receptor core state.

**Supplementary Figure 16.**
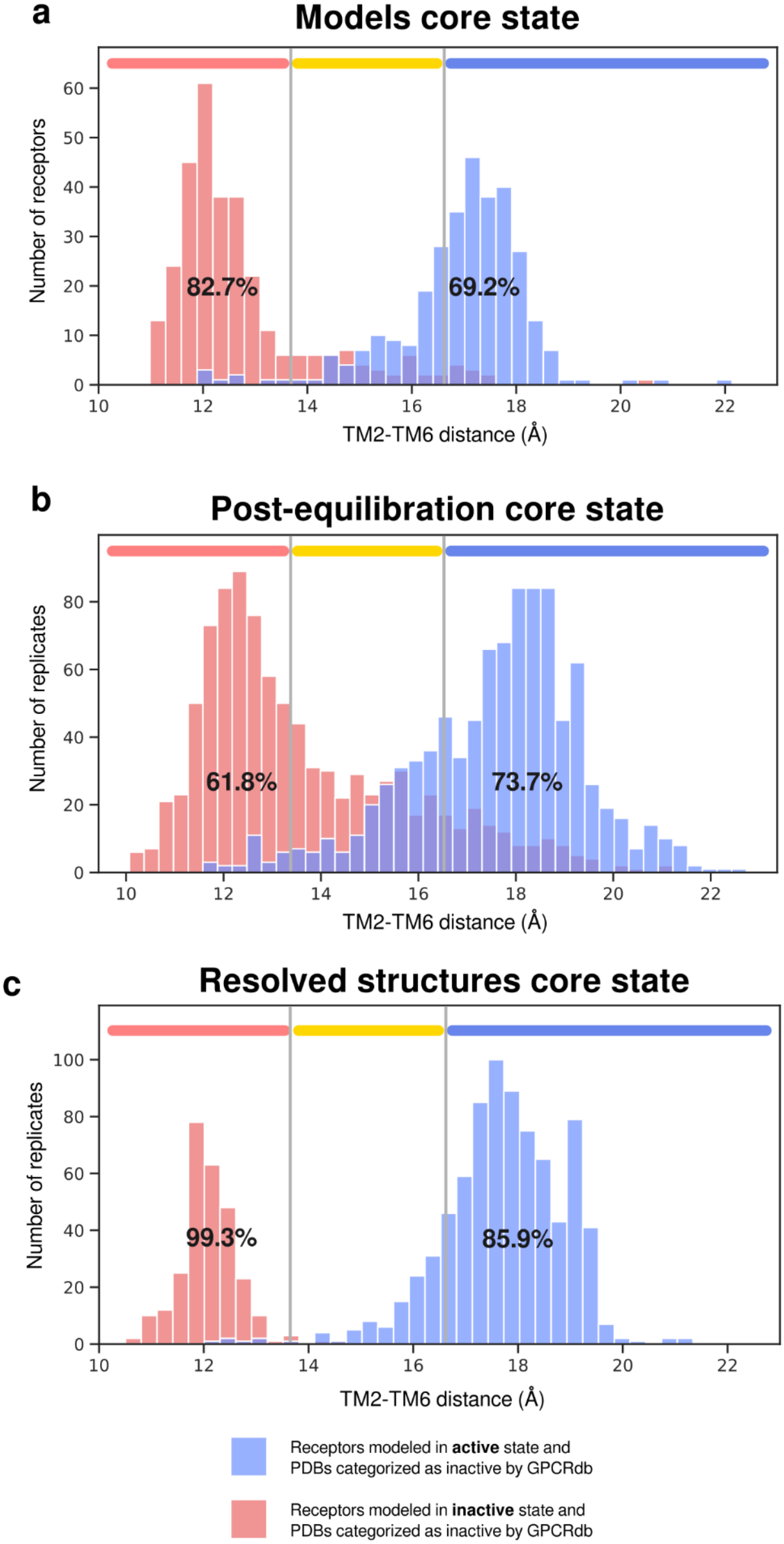
Distribution of the initial receptor core states. The distribution is shown for inactive (red) and active (blue) mAF models, categorized based on the TM6–TM2 inter-helix distance. **a)** Initial receptor core states prior to simulation. Most inactive models are classified as closed (82.7%), whereas the majority of active models are open (69.2%). **b)** Initial receptor core states after equilibration (0.2 ns after simulation start). Following equilibration, the core tends to shift towards an open conformation across both model types. The proportion of inactive models classified as closed decreases to 61.8%, while the proportion of active models classified as open increases to 73.7%. **c)** Receptor core states of experimentally resolved class A GPCR structures (n = 1,074 structures from 168 human receptors), with active and inactive states as annotated in GPCRdb. Experimental structures follow the same trend as the models, with a clearer separation: 99.3% of inactive structures (n = 277) are classified as closed and 85.9% of active structures (n = 797) as open.

**Supplementary Figure 17.**
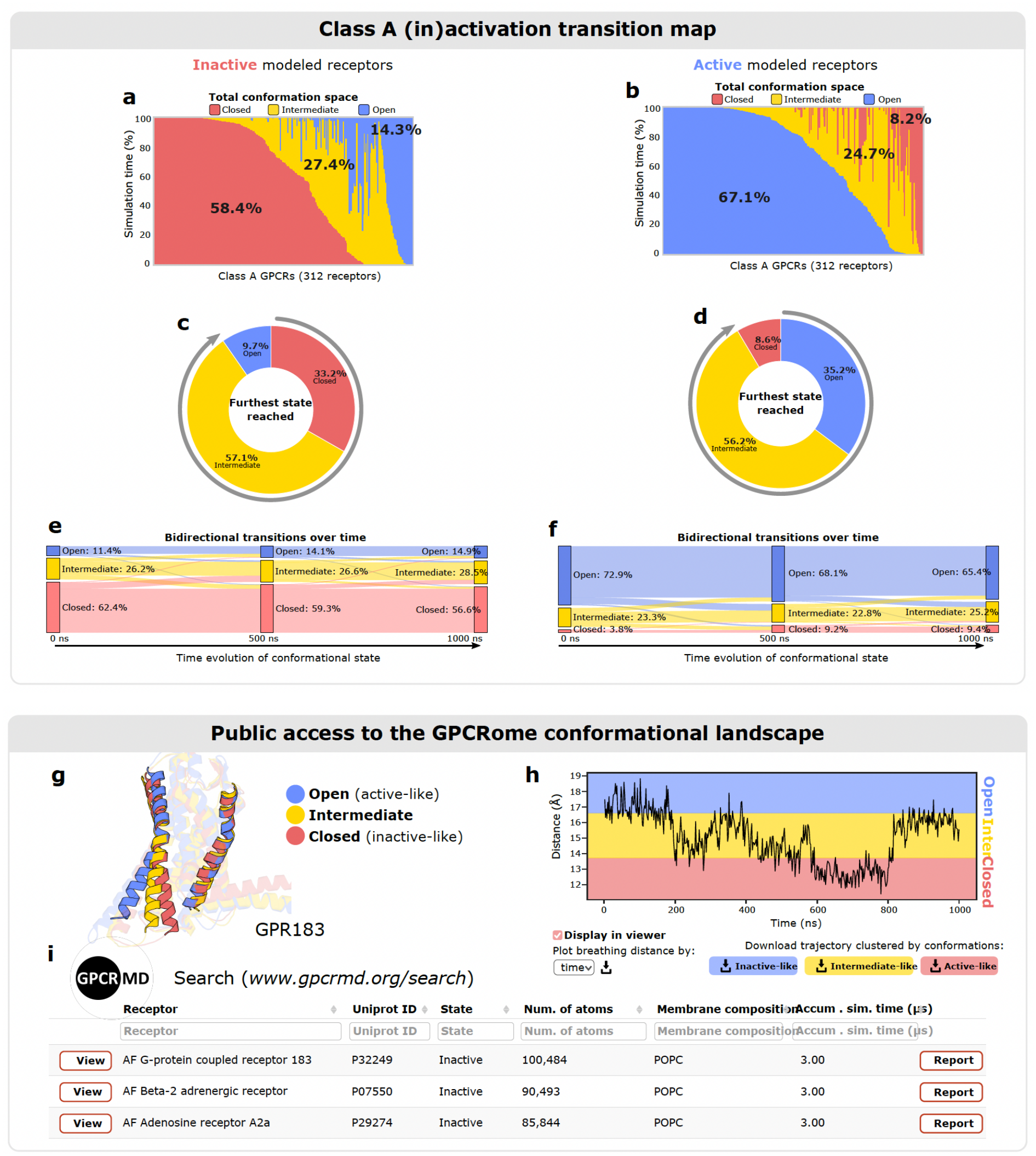
GPCR Class A state transitions. a, **b)** Conformational sampling during AI-seeded MD simulations. Time spent in closed (red), intermediate (yellow), and open (blue) states across the 312 Class A GPCRs starting from inactive **a)** and active **b)** mAF models. Vertical bars represent the total simulation time across three replicates (3 × 1000 ns). Inactive models remain predominantly in the closed state (58.4%), whereas active models spend most of their time in the open state (67.1%), though transitions between states occur frequently. **c, d)** State transitions. Distribution of the furthest receptor core states reached during simulations starting from closed **c)** or open **d)** cores. Notably, 9.7% of inactive modeled receptors start in a closed state and reach an open conformation, while 8.6% of active modeled receptors start in an open state and reach a closed conformation, indicating bidirectional transitions. The plot is generated by removing systems that do not start in the corresponding conformational state (*e.g.*, systems that start from intermediate states instead of closed or open core conformations) (number of replicates used: 578 inactive and 690 active). **e, f**) Time evolution of receptor core states. Changes in the conformational state distribution at different simulation time points (0, 0.5 and 1 µs). GPCRs exhibit progressive shifts, with bidirectional transitions between closed, intermediate, and open states. **g)** Representative structures of GPR183 in open (active-like), intermediate, and closed (inactive-like) states. **h)** TM6–TM2 interhelix distance over the course of a 1 μs molecular dynamics simulation of GPR183. The trajectory shows multiple transitions between states, with distances ranging from ∼11.5 Å to ∼19 Å. **i)** GPCRmd search interface. Users can freely explore and access all simulations and conformational data generated in this study.

**Supplementary Figure 18.**
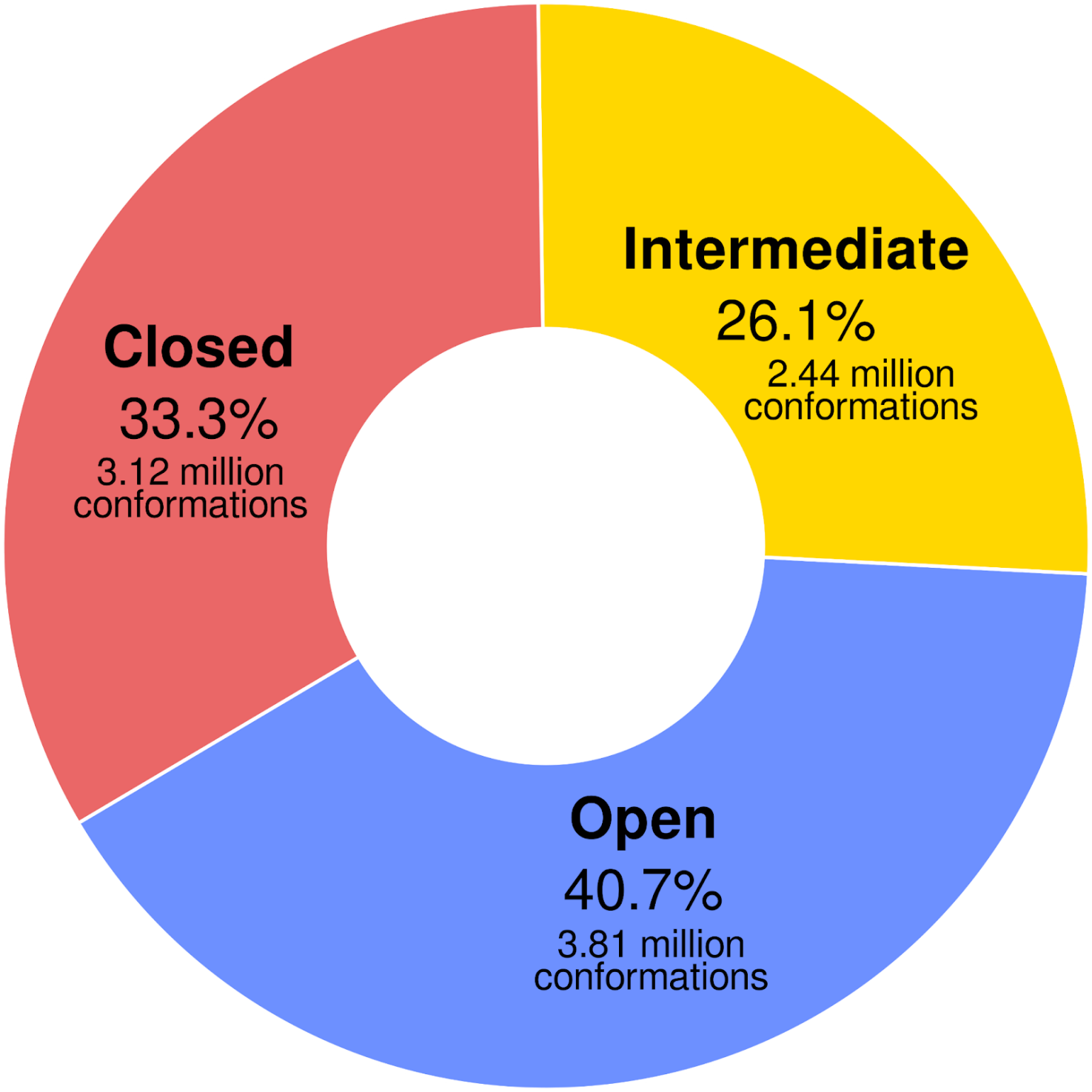
**Complete conformational landscape sampled for class A receptor starting from inactive and active mAF states.**

**Supplementary Figure 19.**
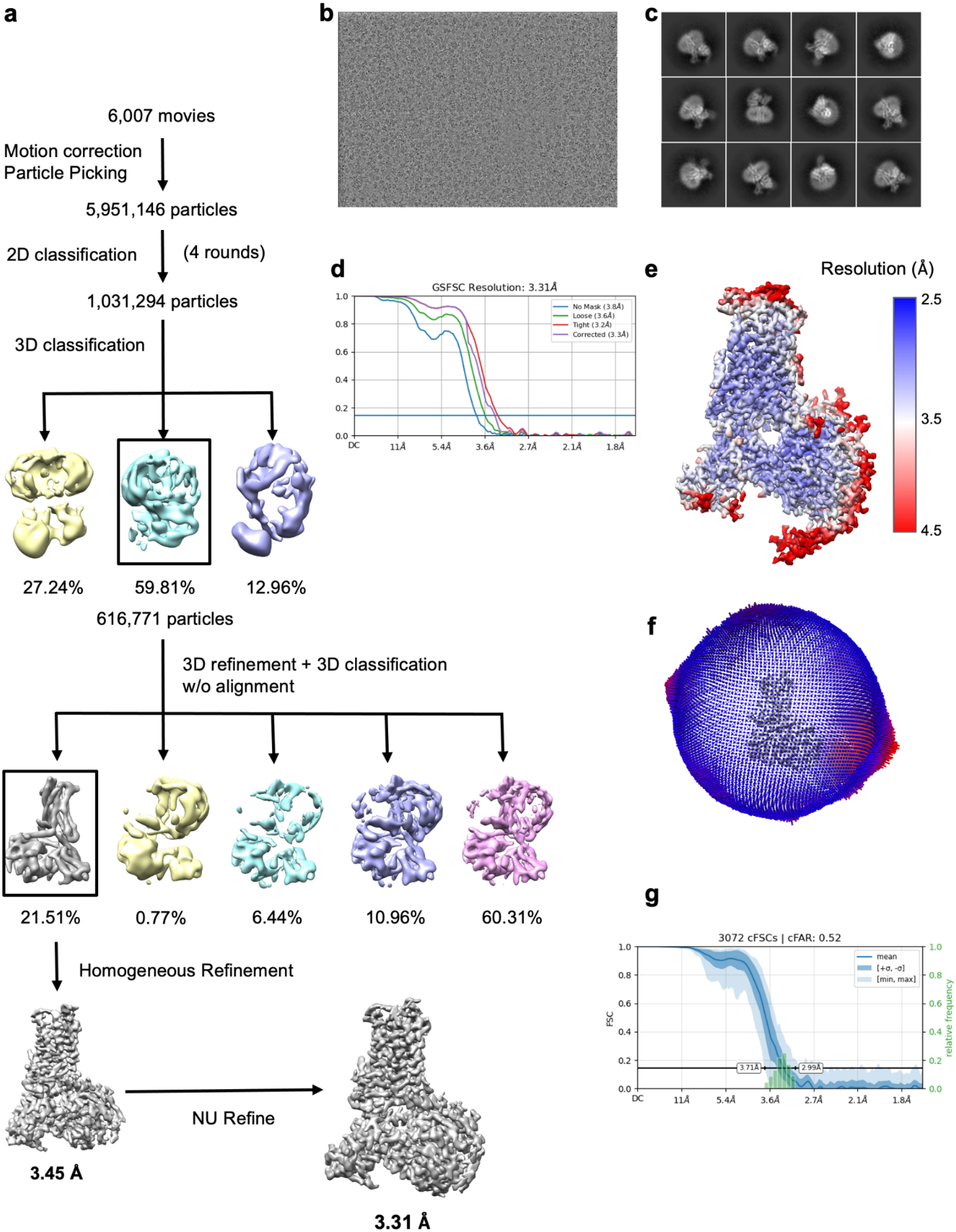
Cryo-EM single particle reconstruction of the GPR32:Gα_i_βγ complex structure. **a)** Flow chart of data processing. **b)** Representative micrograph (0.82Å/pixel) of the GPR32:Gα_i_βγ dataset collected using a Titan Krios with a K3 detector. **c)** Representative 2D class averages of the GPR32: Gα_i_βγ complex. **d)** FSC curve of the final reconstruction showing an overall resolution of 3.31Å. **e)** Local resolution estimation of the GPR32: Gα_i_βγ map as calculated by CryoSPARC. **f)** Angular distribution of all particles used in the final reconstruction. **g)** cFSC of all particles used in the final reconstruction.

**Supplementary Figure 20.**
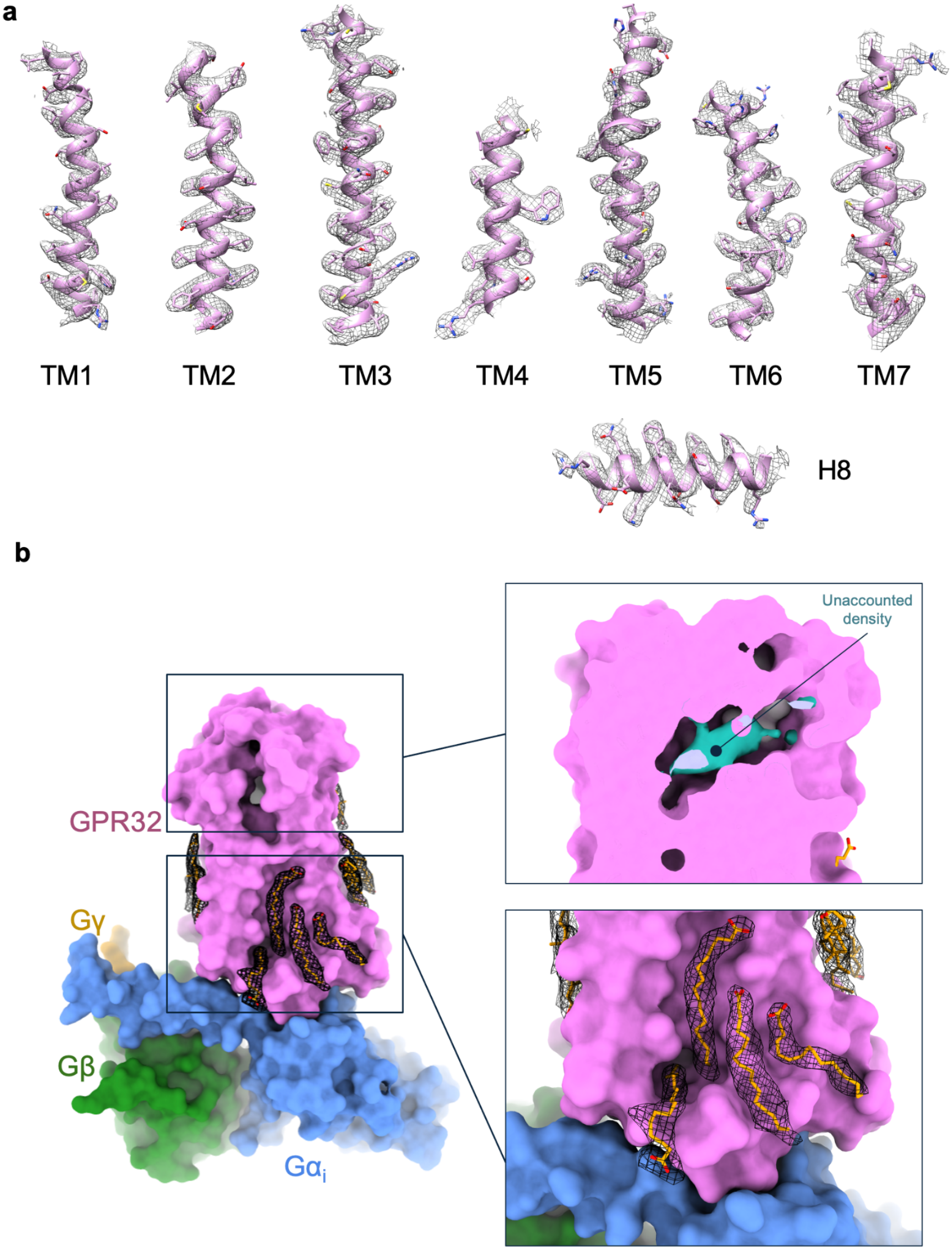
Density fit of the model to the cryo-EM map of the GPR32:Gα_i_βγ complex. **a)** Transmembrane helices of hGPR32 (and H8) fit into the cryo-EM density. Protein shown as cartoons with residues represented as pink sticks and cryo-EM density shown as black mesh. **b)** Lipid cryo-EM density bound to the membrane-facing regions of GPR32 (surface, color-coded by subunit). Lipids are shown as orange sticks (carbons) and cryo-EM density shown as black mesh (left). Insets into the lipid binding region (bottom right) and the unaccounted cryo-EM density at the orthosteric binding pocket of hGPR32 (top right).

**Supplementary Figure 21.**
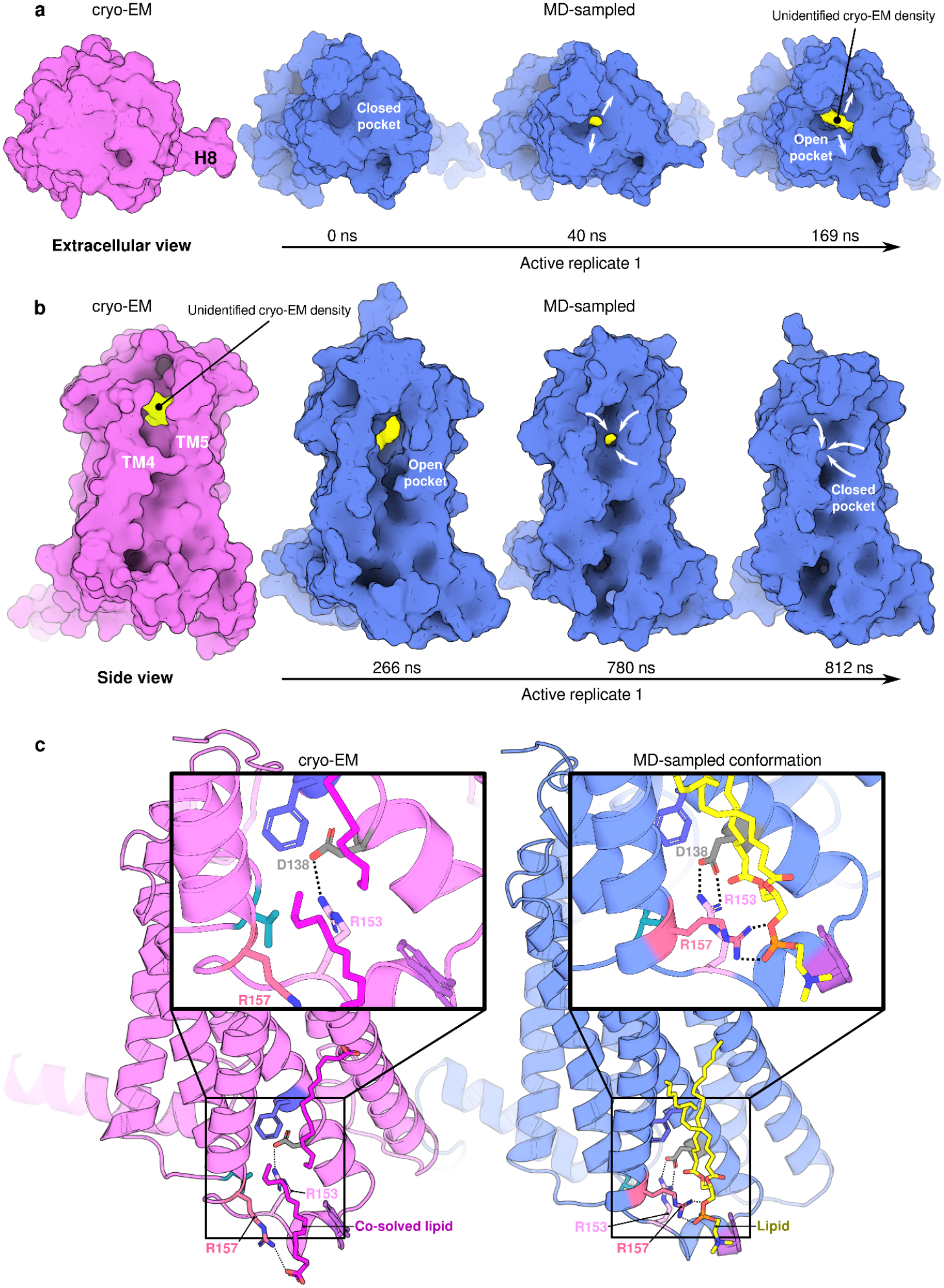
Dynamic insights into pocket dynamics of GPR32. An unidentified orthosteric-pocket density observed in the cryo-EM map is shown as a yellow volume for reference. **a)** AI-seeded MD simulations reveal that the extracellular loops can rearrange to permit pocket opening with access from the extracellular side. **b)** AI-seeded MD simulations indicate that the lateral entrance between TM4 and TM5 observed in the cryo-EM structure can transiently close. **c)** Involvement of charged residues in lipid binding. R153^34.57^ does not establish polar contacts with the bound lipid in cryo-EM (left) nor in MD-derived models (right). Instead, it is oriented towards the inside of the pocket where it forms a salt bridge with D138^3.49^ in the cryo-EM structure. A similar behaviour is observed in MD (right). Additionally, we observe that R157^4.41^ interacts with lipid oxygen atoms in both the cryo-EM structure and the MD simulations.

**Supplementary Figure 22.**
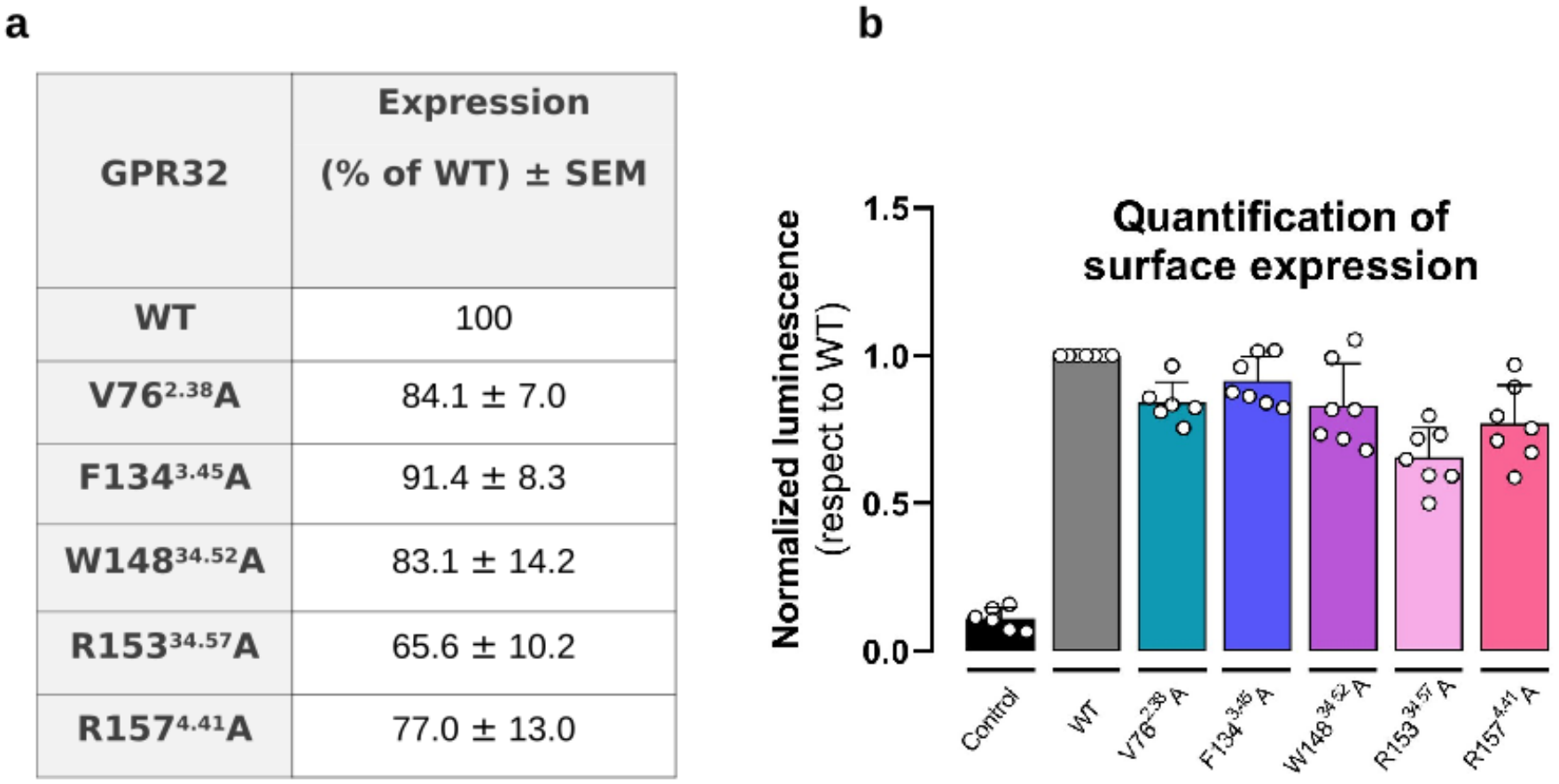
Surface expression quantification for WT and mutant hGPR32. **a)** Table with summary of expression levels and **b)** bar plots with individual biological replicates derived from at least n=6 independent experiments performed in technical triplicates using surface expression quantification as described in methods. The expression levels of mutant GPR32 were normalized to WT GPR32 as 100%. Data is presented as means ± SEM.

**Supplementary Figure 23.**
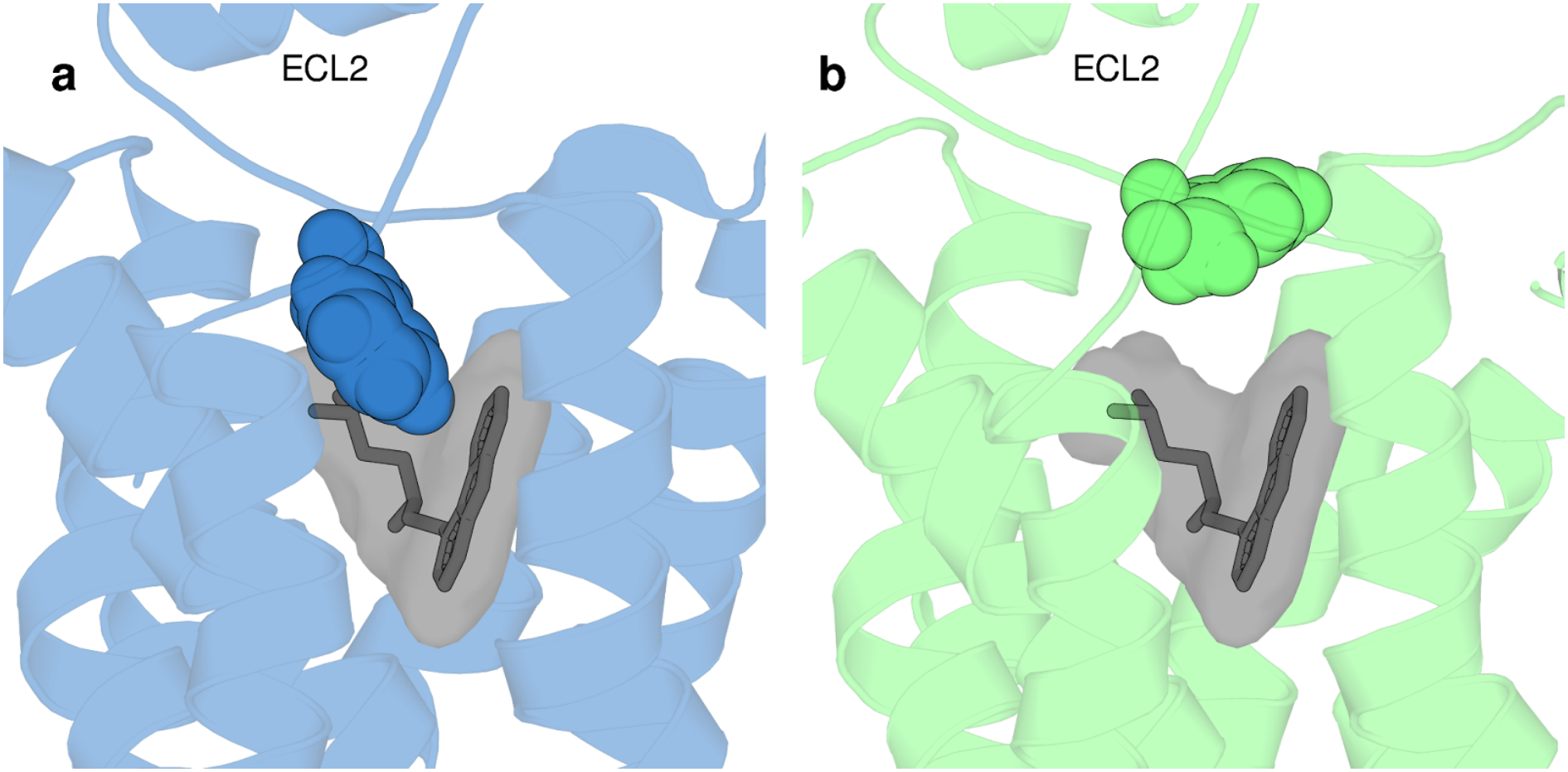
Carazolol (grey) with the PDB 6PS0 (blue) and the most different conformation (green). In the crystal structure the PHE193 (displayed in spheres, in ECL2) makes contact with Carazolol, keeping it in the binding site **a)**, while in the MD conformation the residue is rotated, unable to maintain the interactions to maintain the ligand in place **b)**.

**Supplementary Figure 24.**
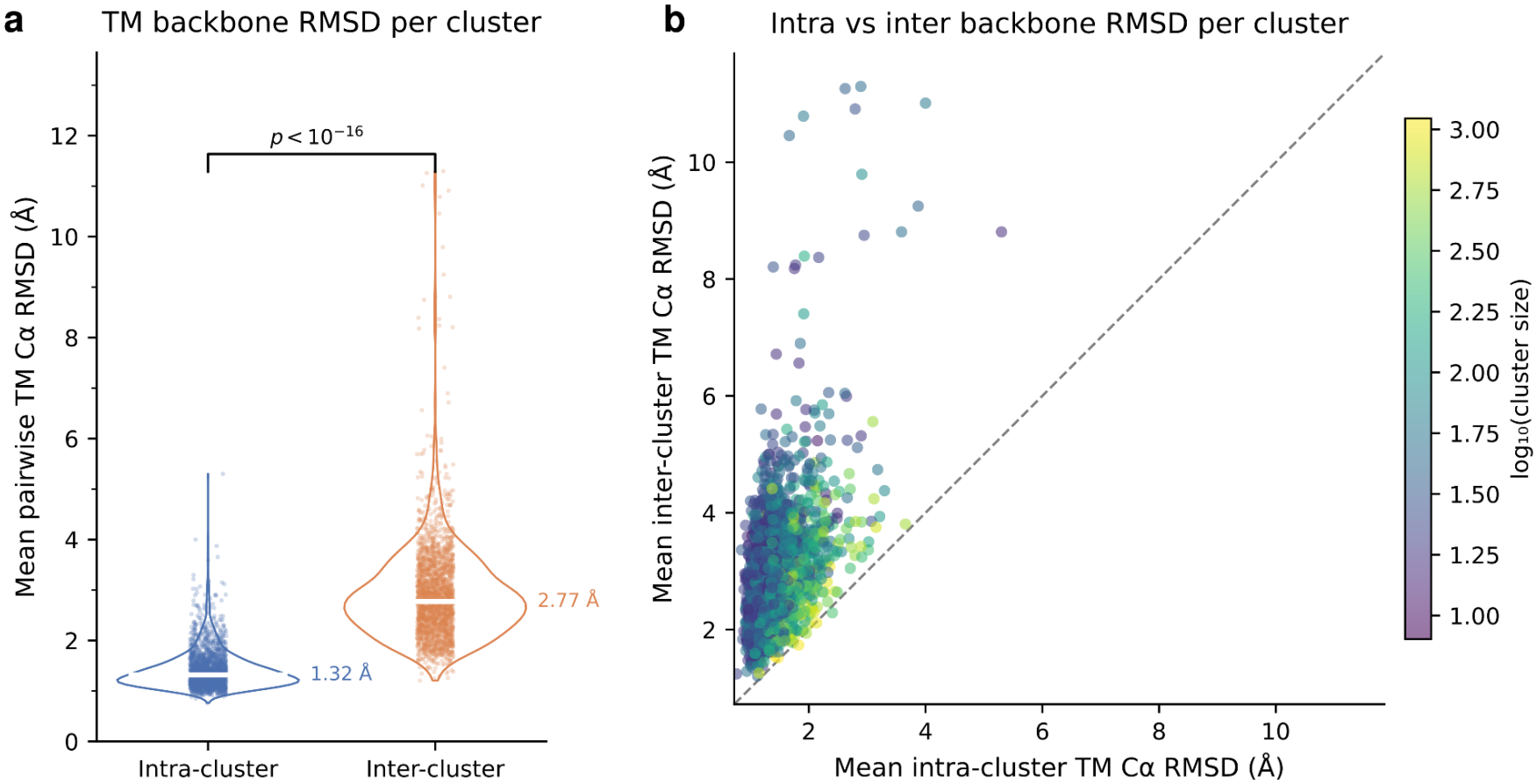
Intra- vs inter-cluster TM backbone RMSD for pocket cluster identified in Figure 3g**. a)** Violin plot showing the distribution of mean pairwise TM Cα RMSD values for intra-cluster (blue) and inter-cluster (orange) comparisons across 2,372 non-noise orthosteric pocket clusters derived from DBSCAN clustering of the whole dataset. For each cluster, intra-cluster RMSD is the mean pairwise TM Cα RMSD between frames within the same cluster, while inter-cluster RMSD is the mean TM Cα RMSD between frames of that cluster and all frames belonging to other clusters of the same receptor. Individual cluster points are shown with jitter; white horizontal lines indicate medians. Inter-cluster RMSD of the TM backbone (median 2.77 Å) is significantly higher than intra-cluster RMSD (median 1.32 Å). This result demonstrates that the identified pocket clusters (Figure 3g, main text) correspond to structurally distinct backbone conformations (Wilcoxon signed-rank test, p < 10^-16^, effect size r = 0.87; 99.8% of clusters have higher inter- than intra-cluster RMSD). **b)** Scatter plot of mean intra-cluster vs mean inter-cluster TM Cα RMSD, with each point representing one cluster (n = 2,372) colored by log₁₀(cluster size). The dashed diagonal line marks the identity (intra = inter); virtually all points fall above it (99.8%), confirming that pocket clusters from Figure 3g in main text are internally coherent and mutually distinct regardless of cluster size.

**Supplementary Figure 25.**
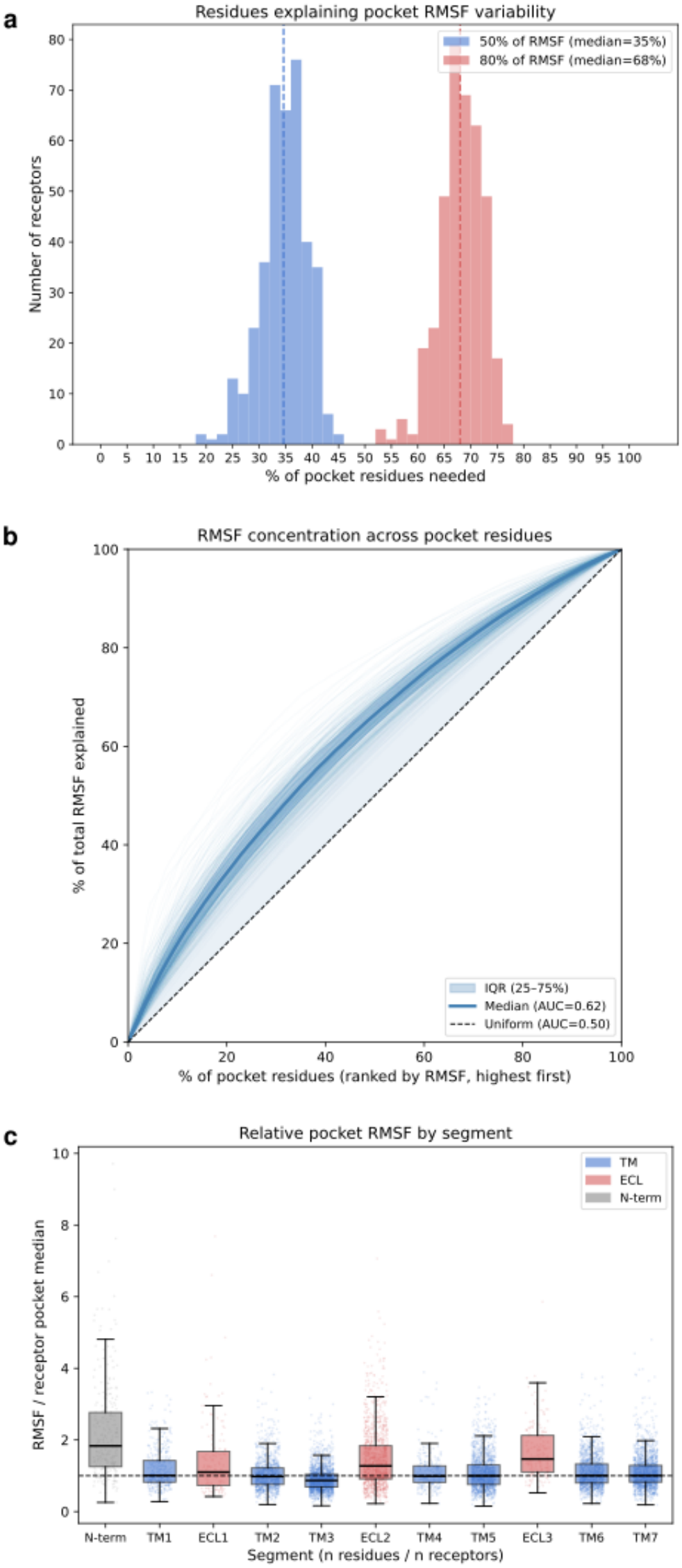
Concentration of sidechain RMSF variability across orthosteric pocket residues in the GPCRome. For each of the receptors with two or more distinct orthosteric pocket clusters, sidechain heavy-atom RMSF was computed per pocket residue using the cluster representative structures as discrete frames. **a)** Distribution of the minimum fraction of pocket residues required to account for 50% (blue) or 80% (red) of the total sidechain RMSF, across all receptors. Pocket residues were ranked by descending RMSF and the count was expressed as a percentage of each receptor’s total pocket residue count. Dashed vertical lines indicate the median values: a median of 35% of pocket residues accounts for 50% of total sidechain RMSF, and 68% accounts for 80%, demonstrating that conformational variability across clusters is concentrated in a subset of residues rather than distributed uniformly across the binding site. **b)** Pocket RMSF concentration curves. Concentration curves showing the cumulative fraction of total RMSF explained as a function of the cumulative fraction of pocket residues, ranked by descending RMSF. Each thin line represents one receptor; the shaded band spans the interquartile range (25th–75th percentile) and the thick line shows the median across all receptors. The diagonal dashed line represents a uniform distribution (AUC = 0.50), where all residues contribute equally. The median AUC of 0.62 (IQR: 0.60–0.64, range: 0.56–0.73) indicates that RMSF is consistently concentrated in a minority of high-mobility residues across the GPCRome. **c)** Relative sidechain RMSF of each pocket residue by segment. Each residue’s RMSF was divided by the median RMSF of its own receptor’s pocket, which removes differences in overall cluster diversity between receptors: a value of 1 (dashed line) corresponds to a typical residue of the same pocket, and a value of 2 to a residue twice as mobile. Boxes show the median and interquartile range and whiskers extend to 1.5×.

**Supplementary Figure 26.**
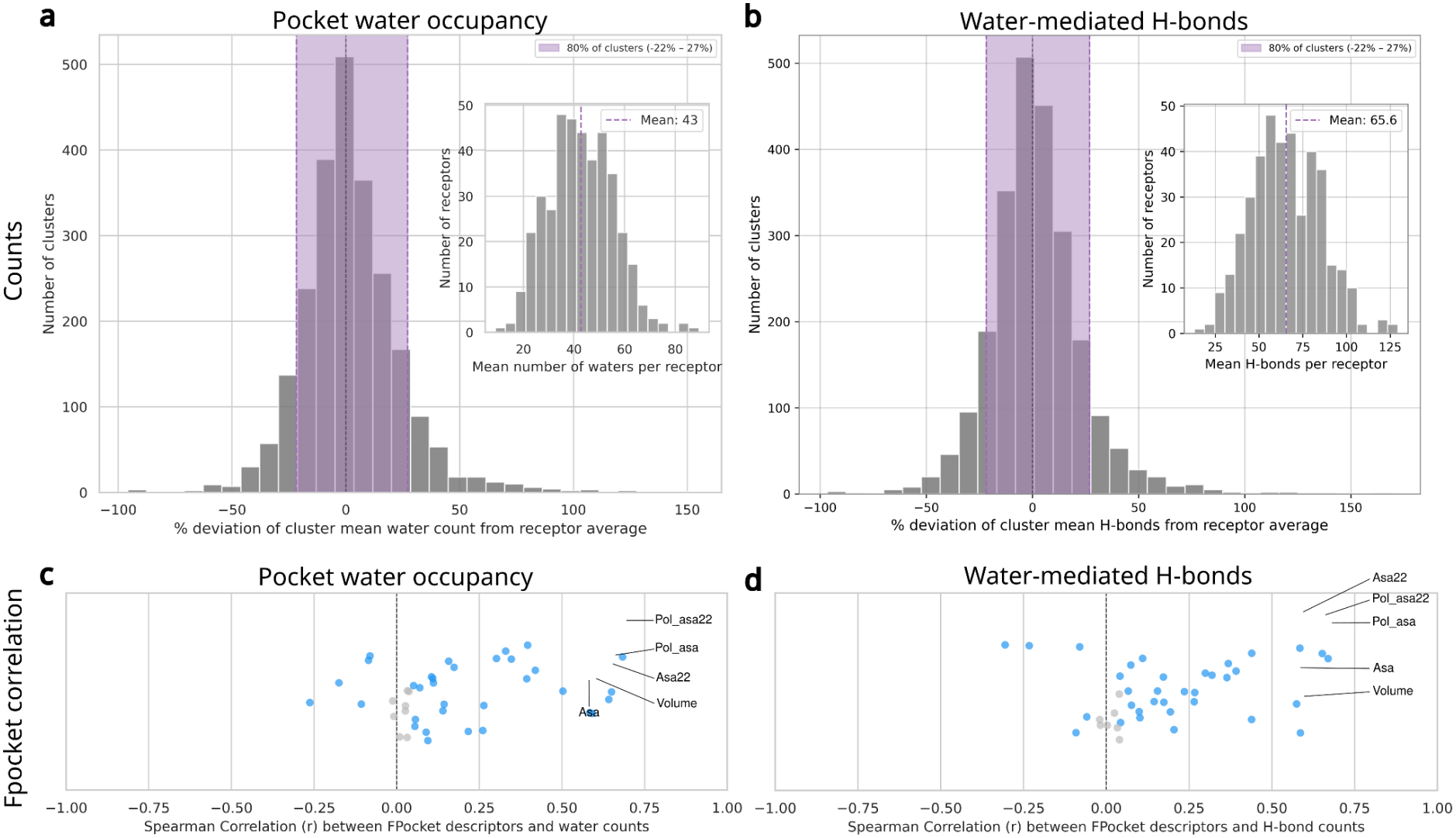
Pocket hydration (Pocket water and hydrogen-bonding) and its relationship to FPocket descriptors. **a)** Distribution of the percentage deviation of each cluster’s mean pocket water count from its receptor’s overall average, across all clusters analyzed. The shaded region marks the interval containing 80% of clusters (−22% to +27%). Inset: distribution of the mean number of pocket waters per receptor across all 383 proteins (mean = 43). **b)** As in (A), for hydrogen bonds. Inset: distribution of the mean number of pocket H-bonds per receptor (mean = 65.6). **c)** Spearman correlation coefficients (r) between each FPocket descriptor and pocket water count. **d)** Spearman correlation coefficients (r) between each FPocket descriptor and H-bond count. In c and d, each point represents one descriptor. Top correlated FPocket descriptors are labeled. Among the descriptors showing the strongest correlations were pocket volume and accessible solvent area (ASA and ASA22), calculated using the two different probe sizes implemented in Fpocket, and the polarity of the accessible solvent area (Pol_asa and Pol_asa22). Method: For each clustered frame, we aligned it to the reference structures used to define the orthosteric pocket, which contains the universal ligand. The orthosteric pocket was defined as the region within 4 Å of the universal ligand’s atoms, as described in the Methods section ("Describing the pocket space – Pocket description with MDpocket"). Alignment and all subsequent geometric analyses were performed with MDAnalysis (version 2.10.0). For water counts, only oxygen atoms within the defined pocket space were considered. HBs were likewise identified with MDAnalysis, using MDAnalysis.analysis.hydrogenbonds.HydrogenBondAnalysis with a donor–acceptor distance cutoff of 3.5 Å and a D–H···A angle cutoff of 150°.

**Supplementary Figure 27.**
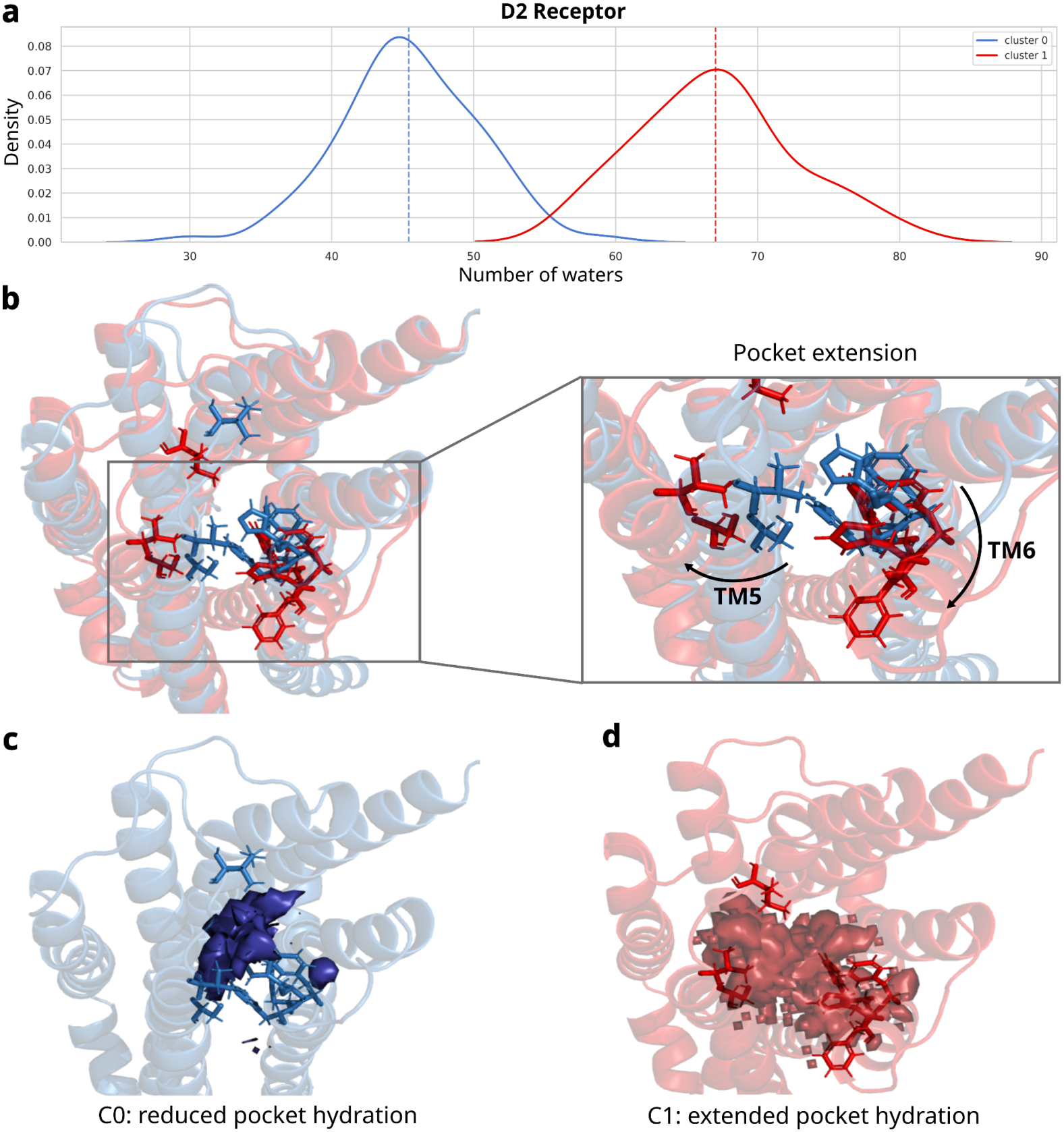
Pocket hydration reflects the conformational state of the dopamine D2 receptor (D2R). **a)** Distribution of the number of water molecules across the two identified clusters. Cluster 0 (blue) is characterized by a lower number of waters, whereas cluster 1 (red) exhibits a higher number. Dashed vertical lines indicate the mean number of waters for each cluster. **b)** Superposition of representative structures from both clusters, viewed from the top, illustrating the conformational differences in the same region. **c)** Top view of the representative structure from cluster 0 (blue), alongside their corresponding water volume maps (volmaps) generated from water positions across all frames within each cluster. **d)** Top view of the representative structure from cluster 1 (red), alongside their corresponding water volume maps (volmaps) generated as in c). The superposition of the structures and volume maps highlights the relationship between receptor conformation and pocket hydration: the more compact pocket in cluster 0 is associated with a reduced accessible volume, limiting the spatial compatibility of its conformation with the water distribution observed in cluster 1.

**Supplementary Figure 28.**
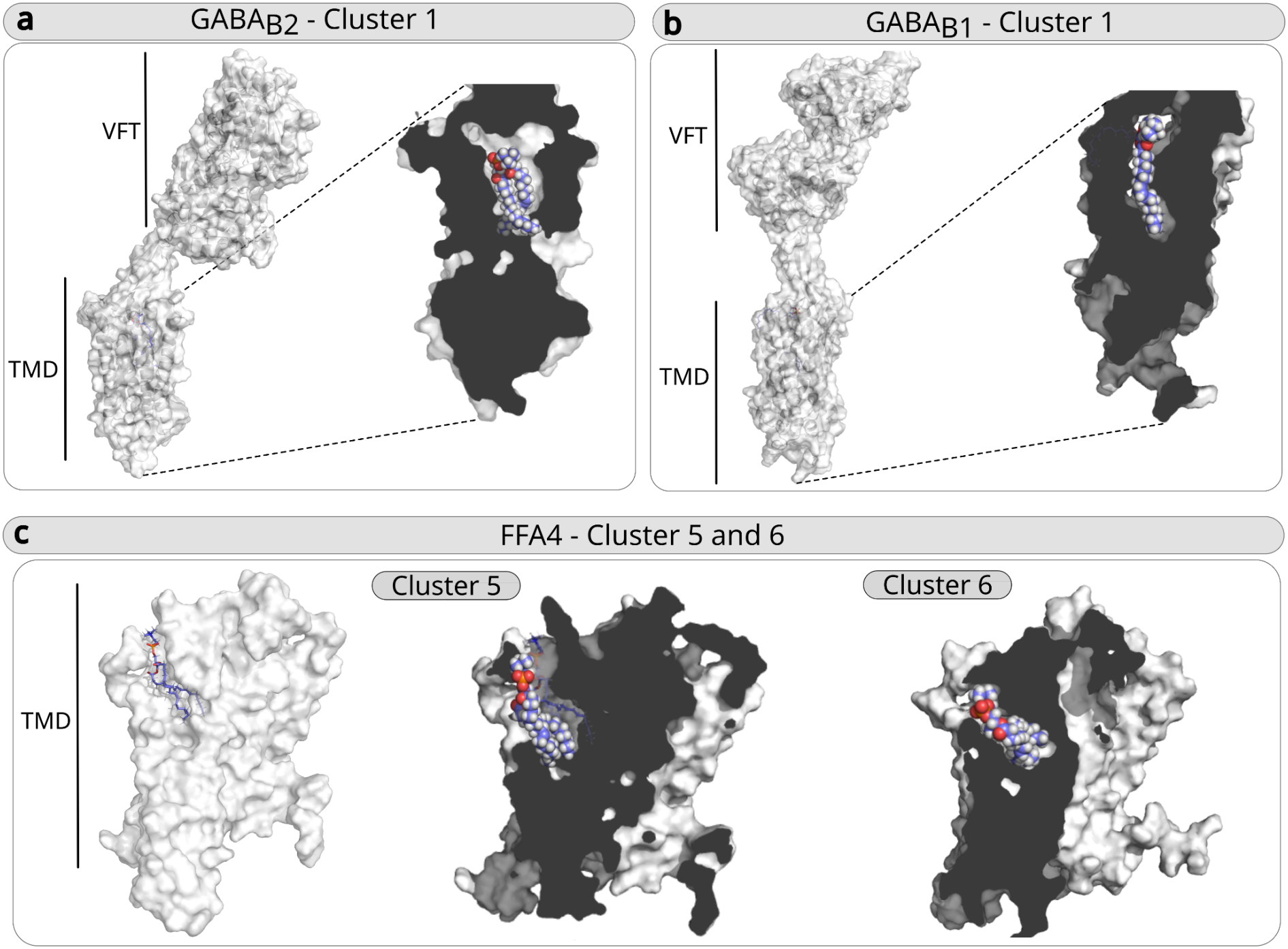
Lipid penetration into the transmembrane domain coincides with near-zero water occupancies. **a)** GABA__B2_ receptor, cluster 1. Surface representation of the full receptor and a cross-sectional view of the transmembrane domain (TMD) through the orthosteric pocket, showing lipid occupying the allosteric ligand-binding cavity. **b)** As in (a), for the GABA__B1_ subunit, cluster 1. **c)** FFA4 receptor, clusters 5 and 6. Surface representation and cross-sectional views for each cluster, showing lipid penetration into the orthosteric site.

**Supplementary Figure 29.**
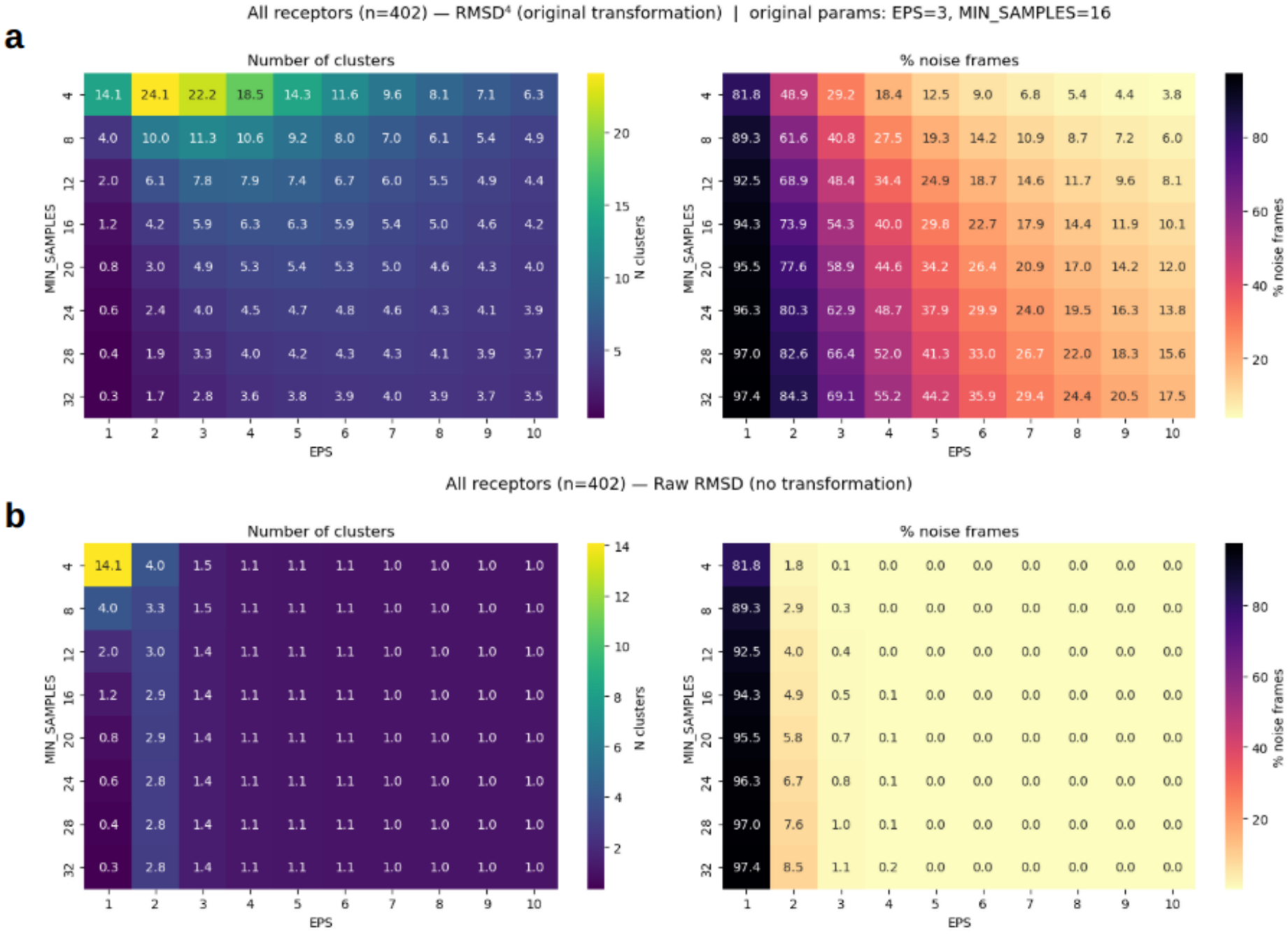
Sensitivity of DBSCAN clustering results to parameter choices and RMSD boosting. **a)** Heatmaps showing the average number of orthosteric pocket clusters (left) and the average percentage of noise (i.e. not assigned to any cluster) frames (right) obtained by DBSCAN across all receptors, as a function of the neighborhood radius (EPS, x-axis; range 1–10 Å⁴) and the minimum cluster size (MIN_SAMPLES, y-axis; range 4–32), using the RMSD⁴ distance matrix applied in the original analysis. The selected parameters (EPS = 3, MIN_SAMPLES = 16) yield on average 5.9 clusters and 54.3% noise frames per receptor. Cluster counts remain stable in the range of 4–7 clusters across a broad region of parameter space (EPS 3–10, MIN_SAMPLES 12–24), and the noise fraction decreases monotonically with increasing EPS, as expected. **b)** Same heatmaps as Figure A but computed on the raw RMSD distance matrix, without the 4th-power transformation. At the selected parameters (EPS = 3, MIN_SAMPLES = 16), the raw RMSD yields on average only 1.4 clusters and 0.5% noise, effectively collapsing all conformational diversity into a single cluster. This behavior persists across nearly the entire parameter grid (EPS ≥ 3): because raw RMSD values span a narrow range in Å, even moderate EPS thresholds merge all frames into one group. Only at EPS = 2 do 2–3 clusters emerge on average, but at the cost of high noise (up to ∼9%).

**Supplementary Figure 30.**
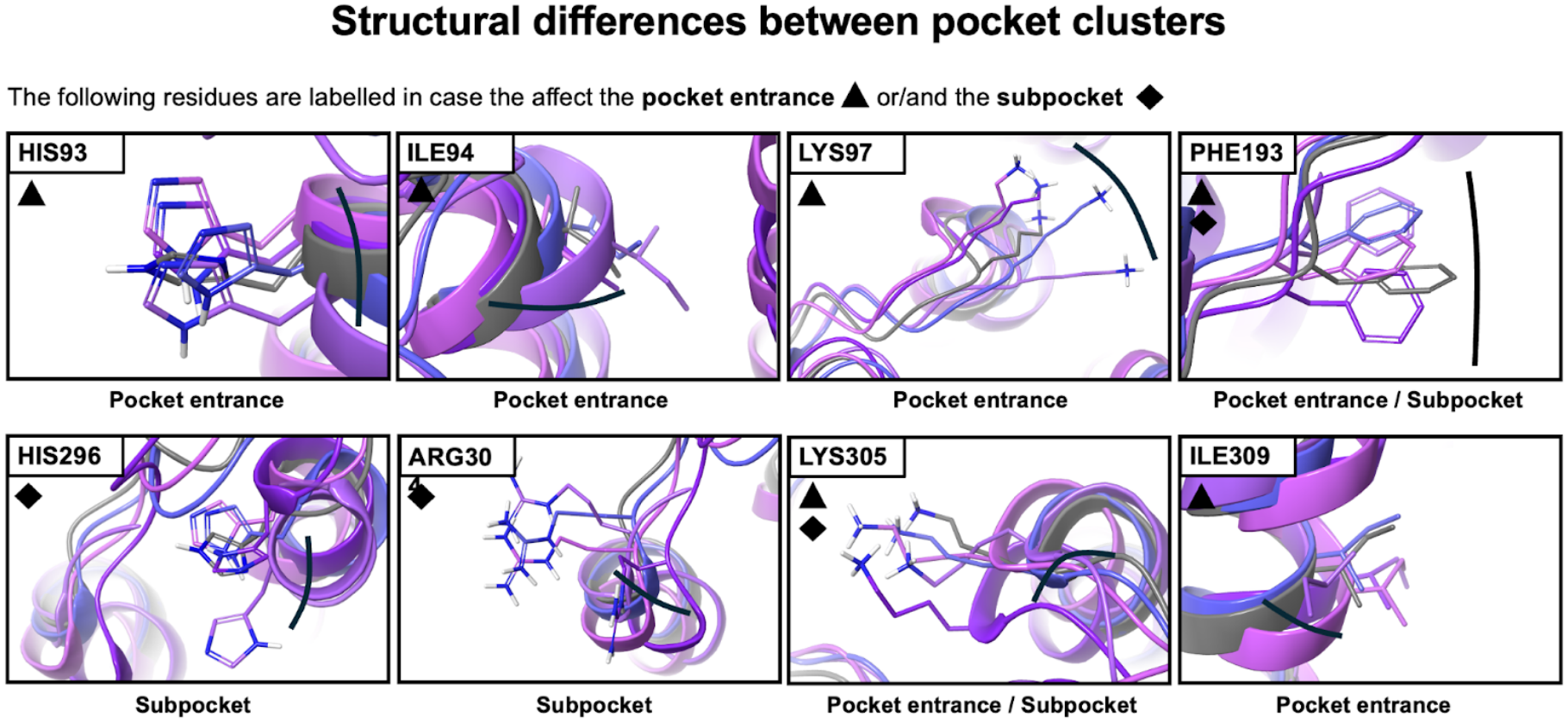
Structural differences between pocket cluster in the pocket entrance (▴) and the subpocket (♦). Distinct sidechain orientations among the clusters and the reference structure (grey) and clusters (gradient from blue to purple); residues such as HIS93, ILE94, LYS97, PHE193, LYS305, and ILE309 affect the extent of solvent exposure at the pocket entrance, while PHE193, HIS296, ARG304, and LYS305 modulate access to the cryptic pocket.

**Supplementary Figure 31.**
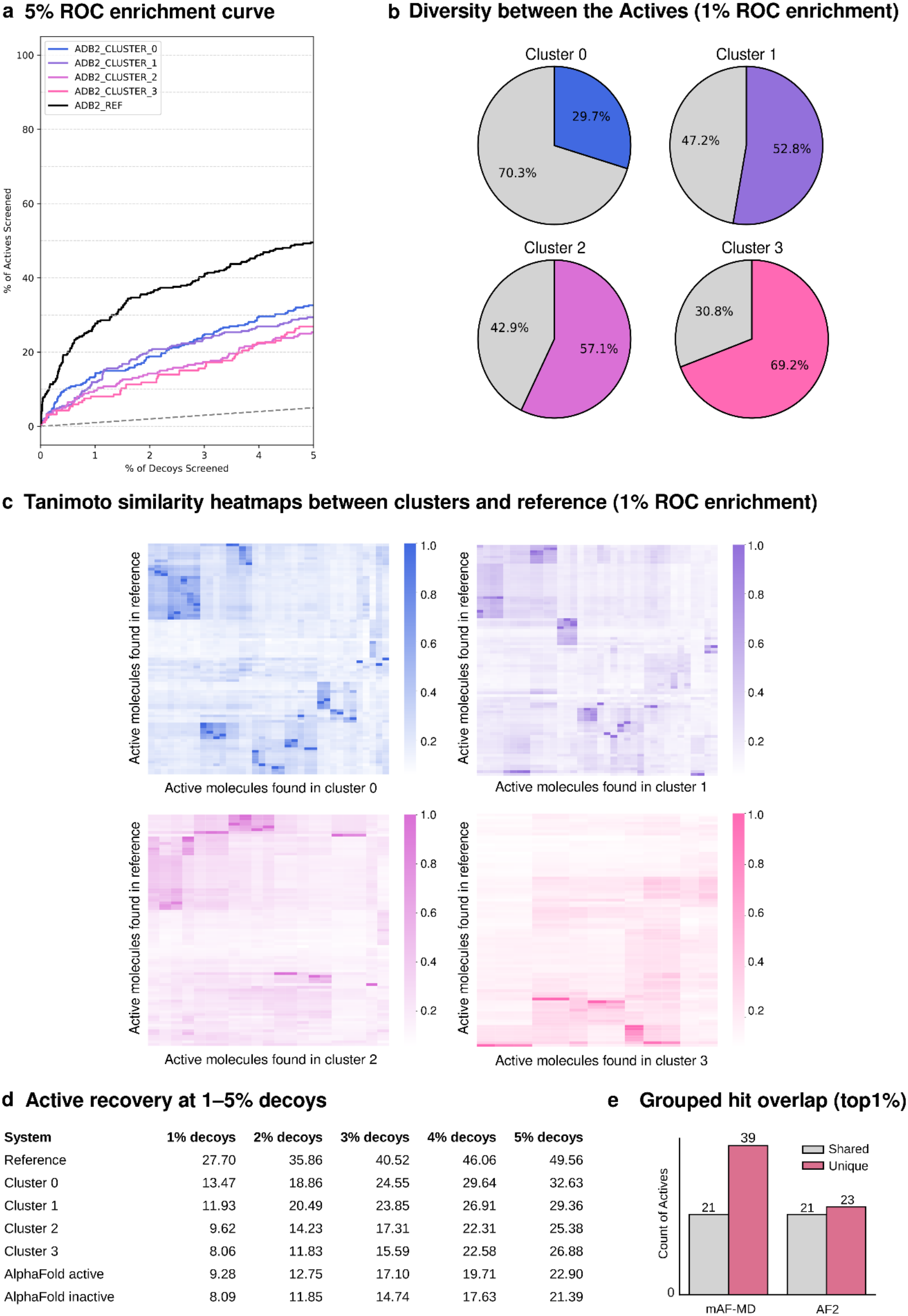
Virtual screening performance of mAF-MD clusters for the β2AR. **a)** ROC enrichment curves at 5% decoys screened for the four identified clusters (blue, purple, magenta, and pink) compared to the reference structure (PDB 3NY8, black). **b)** Pie charts illustrating the chemical diversity of active compounds retrieved from each cluster relative to the reference at 1% ROC enrichment. **c)** Tanimoto similarity heatmaps between active molecules recovered by each MD cluster (columns) and the reference structure (rows) at 1% ROC enrichment. **d)** Percentage of known actives recovered at 1–5% of decoys screened across all systems. **e)** Count of shared and unique active compounds recovered in the top 1% by grouped mAF-MD clusters versus AF2 models.

**Supplementary Figure 32.**
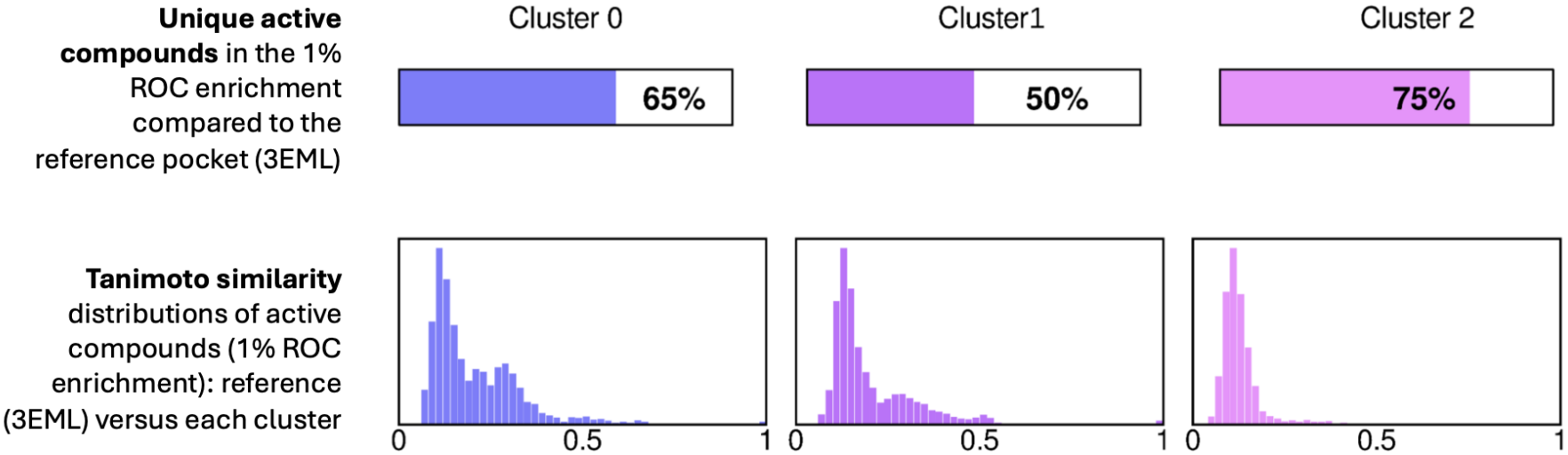
Benchmarking of mAF-MD-derived conformations for virtual screening (VS) against the adenosine A2A receptor (A2AAR). Retrospective docking of the DUD-E A2AAR set (known actives and decoys) into the experimental reference pocket (PDB 3EML) and into three mAF-MD pocket clusters (clusters 0–2). Top: for each cluster, the fraction of active compounds retrieved at 1% ROC enrichment that are not retrieved by the reference pocket (unique actives): 65% (cluster 0), 50% (cluster 1) and 75% (cluster 2). Bottom: distributions of Tanimoto similarity between the actives retrieved at 1% ROC enrichment by the reference pocket and by each cluster (x axis, 0–1). The distributions are concentrated at low similarity (mostly below 0.3, with the main peak at about 0.1–0.2), which indicates that the clusters retrieve chemically distinct actives compared with the reference pocket. The virtual screening was performed with the same protocol described in the Methods of the main manuscript (“Docking the DUD-E database into different conformational pocket states”).

**Supplementary Figure 33.**
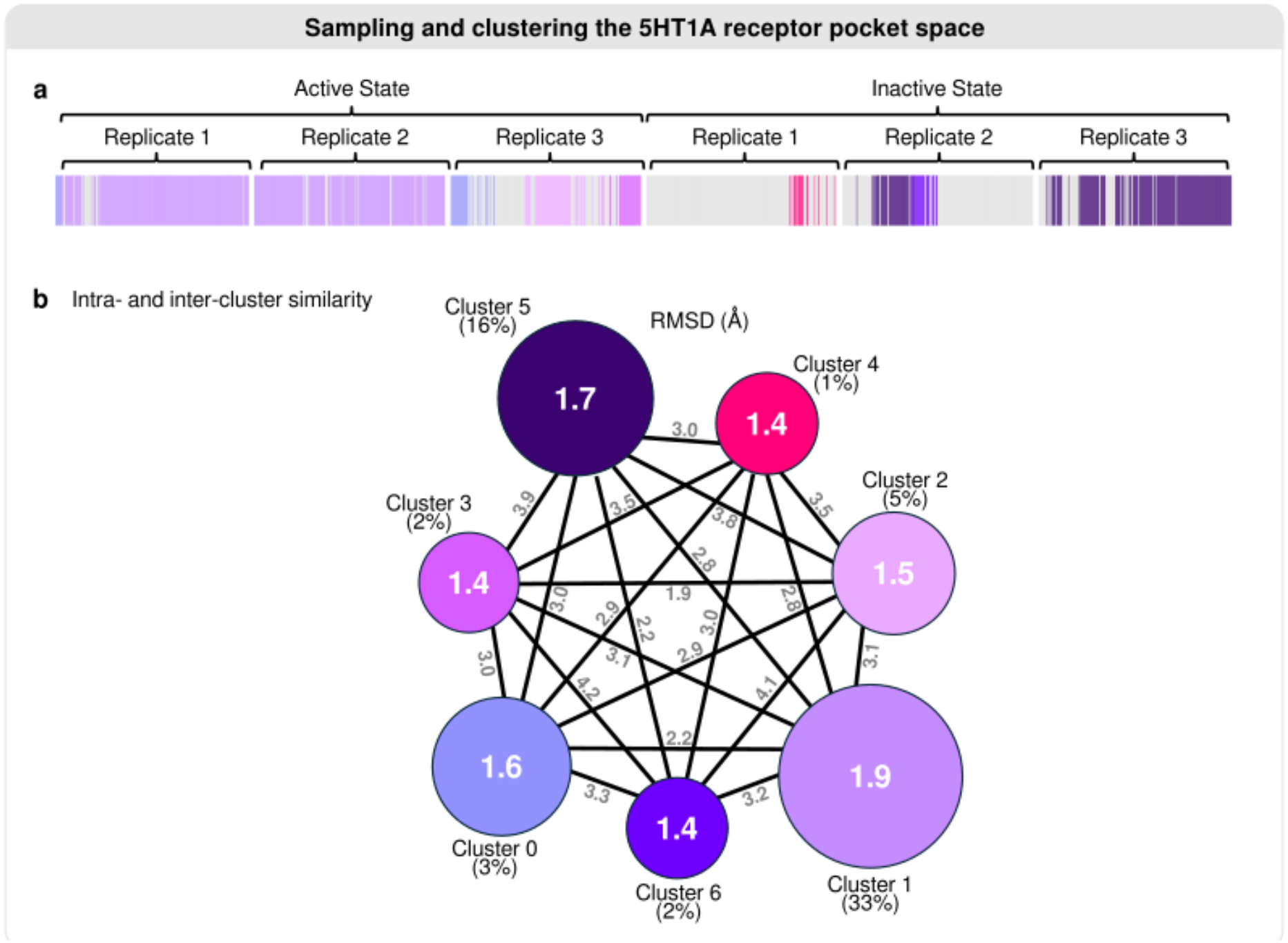
Sampling and clustering the 5HT1A receptor pocket space. **a)** Conformational clustering of the 5HT1A orthosteric binding pocket. This clustering was performed across 6 μs of MD simulations, spanning active and inactive receptor states. The color-coded timeline illustrates the dynamic behavior of the orthosteric pocket across three independent MD replicates per state, revealing seven distinct clusters (with grey indicating unassigned conformations). **b)** Intra- and inter-cluster structural variation, illustrating seven distinct clusters. Cluster 1 (33%) is the most populated, followed by cluster 5 (16%). Intra-cluster RMSD values indicate high structural similarity within clusters, whereas inter-cluster RMSD values highlight structural divergence between pocket conformations.

**Supplementary Figure 34.**
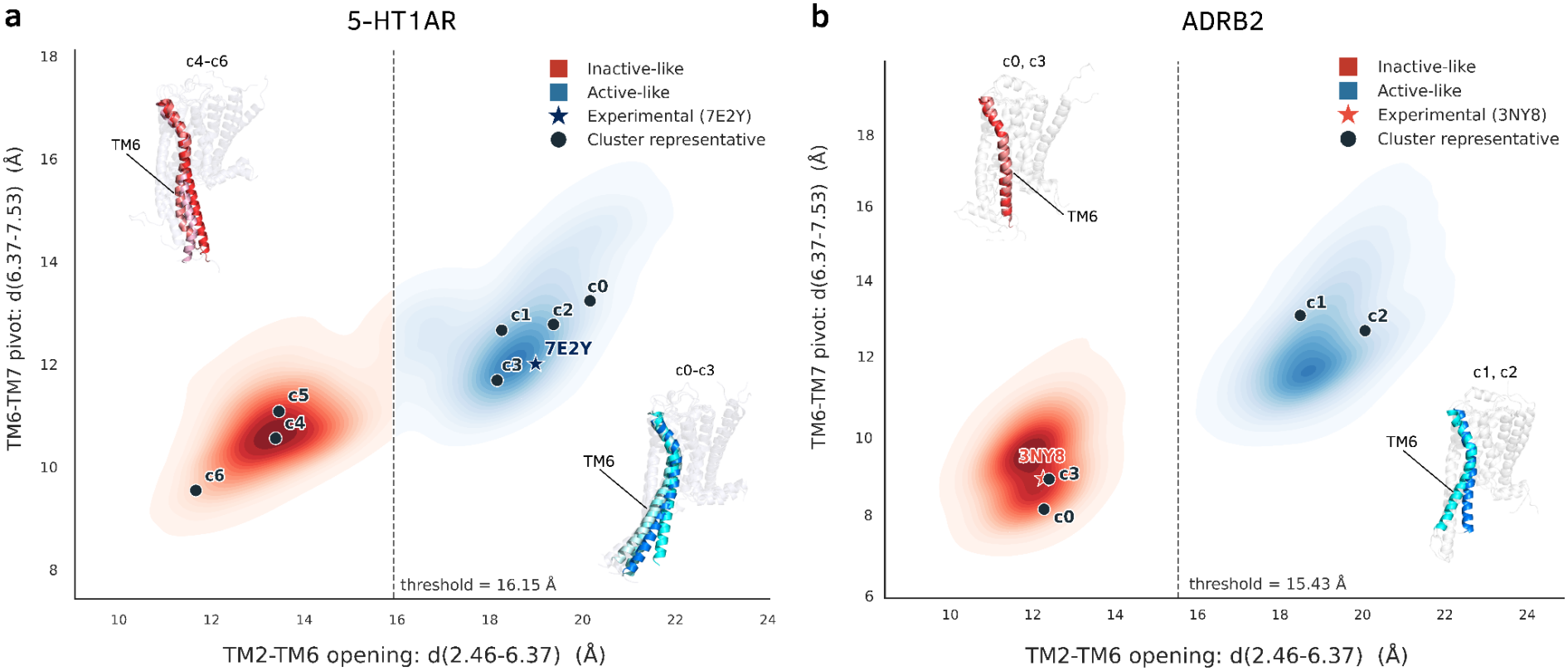
Global conformational state of the pocket clusters used for virtual screening. Conformational activation landscapes of **a)** 5-HT1AR and **b)** β2AR. Shaded areas show the density of MD frames in the TM2-TM6 (d 2.46-6.37) versus TM6-TM7 (d 6.37-7.53) Cα-Cα distance space; red = inactive-like side and blue = active-like side of the activation threshold (dashed line; 16.15 Å for 5-HT1AR, 15.43 Å for β2AR). Stars mark the experimental reference structures (7E2Y; 3NY8); black circles mark cluster representatives. **Detailed Method:** Distances were measured for every frame of the active and inactive MD ensembles and directly on each reference and cluster representative. The activation threshold is the midpoint between the mean TM2-TM6 distances of the active and inactive ensembles, and structures are classified as active-like or inactive-like on that basis.

**Supplementary Figure 35.**
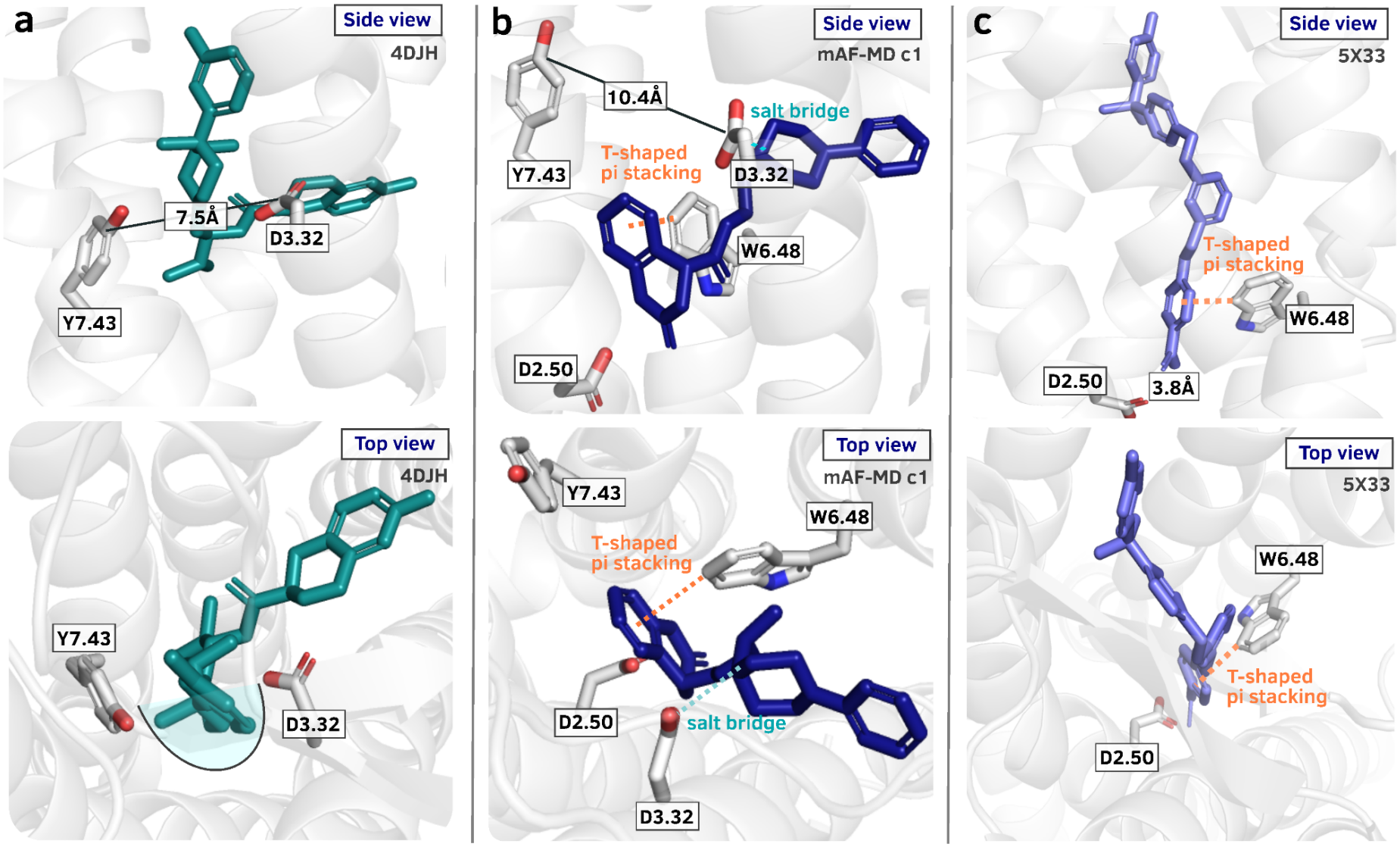
**Experimental structures of Class A GPCRs with ligand access to the subpocket below the D³·³²-Y**⁷**·**⁴**³ switch.** (dashed orange lines: T-shaped π stacking, dashed blue line: salt bridge, thin black line: distance in Å, no contacts are formed) **a)** Human kappa opioid receptor bound to JDTic (PDB 4DJH). Side and top views showing JDTic (cyan sticks) intercalating between D³·³² and Y⁷·⁴³, preventing hydrogen bond formation in the open switch. **b)** Cluster 1 structure showing R2 fragment packing against W⁶·⁴⁸. Side and top views of mAF-MD cluster 1 with Z765944188 (dark purple sticks) showing the R2 rigid fragment extending into the subpocket below D³·³²-Y⁷·⁴³ switch and packing against W⁶·⁴⁸. The T-shaped π-π stacking interaction with W⁶·⁴⁸ is highlighted. The open D³·³²-Y⁷·⁴³ switch enables access to this region. **c)** Leukotriene B4 receptor BLT1 bound to BIIL260 (PDB 5X33). Side and top views showing BIIL260 (light purple sticks) extending from the orthosteric pocket to the subpocket flanked by W⁶·⁴⁸ and D²·⁵⁰. The T-shaped π-π stacking interaction with W⁶·⁴⁸ is highlighted.

**Supplementary Figure 36.**
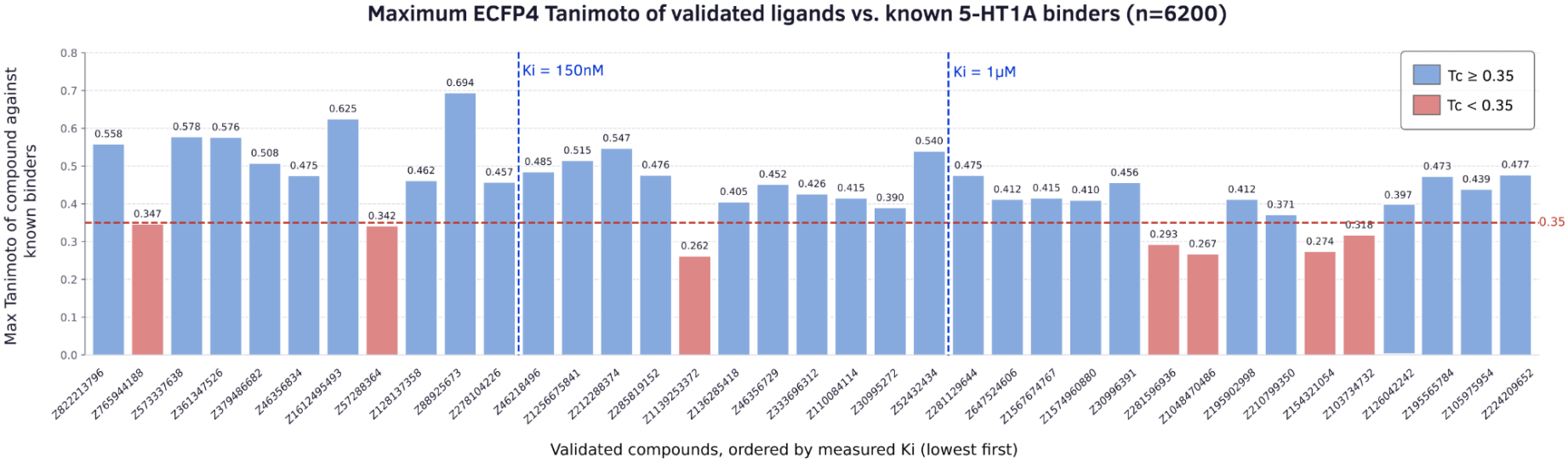
Maximum ECFP4 Tanimoto similarity of the 37 experimentally validated 5-HT1AR actives against known ligands. This figure shows, for each of the 37 experimentally confirmed 5-HT1AR actives from the mAF-MD ensemble screen (Ki < 10 µM), the maximum ECFP4 Tanimoto coefficient (Tc) to the nearest structure in a curated, merged database of 6,200 known human 5-HT1AR (CHEMBL214) ligands. None of these 37 actives were retrieved by docking against the experimental reference structure (by EF1%); Compounds are ordered by measured binding affinity (Ki, lowest first, determined by [³H]-8-OH-DPAT competition binding). Dashed vertical lines mark the 150 nM and 1 µM affinity bins for reference. The dashed horizontal line marks the 0.35 Tc threshold for reference. Bars are colored by similarity to the nearest known ligand: Tc < 0.35 (pink) ; Tc ≥ 0.35 (blue). The known ligand database was compiled from: GPCRdb (5-HT1A ligand annotations with reported pActivity) and ChEMBL (all CHEMBL214 records with pchembl_value ≥ 5, i.e. Ki, Kd, IC50, EC50, or AC50 ≤ 10 µM, curator-flagged entries excluded). All structures were standardized identically (rdMolStandardize Cleanup, largest-fragment selection to strip salts and solvents, charge neutralisation, and removal of explicit hydrogens) before computing Morgan/ECFP4 fingerprints (radius 2, 2,048 bits). Tanimoto similarity was calculated all-vs-all between the 37 tested compounds and the known-ligand database, and the maximum value per compound is reported.

**Supplementary Figure 37:**
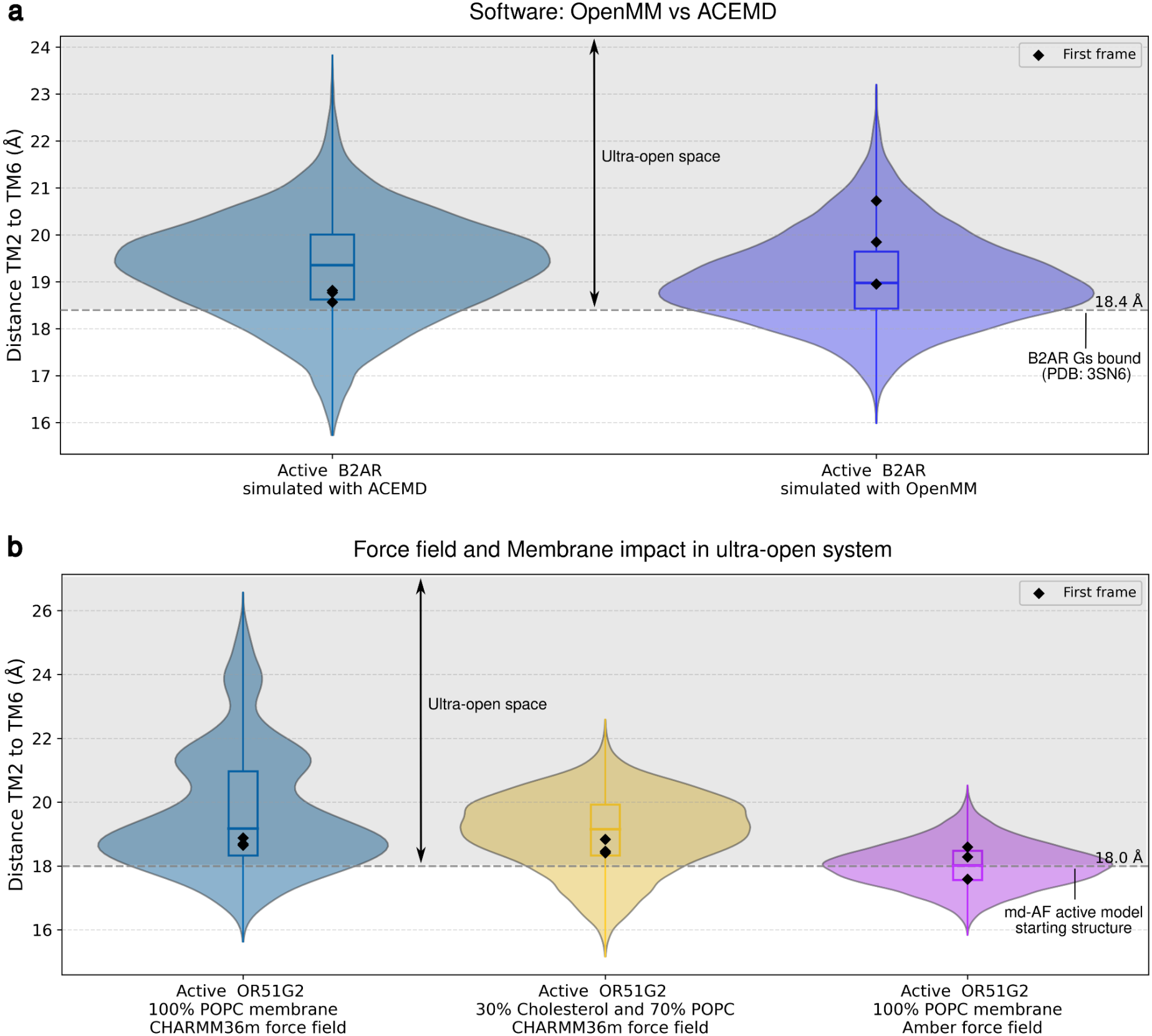
Validation of simulation engine, membrane and force-field effects on receptor core opening. **a)** Comparison of simulation engine: Distribution of the TM2 (2.46)–TM6 (6.37) distance for active β2AR simulations performed using ACEMD and OpenMM. Black points indicate the starting distance of each of the three replicate simulations. The dashed horizontal line denotes the G protein bound state (PDB 3SN6) and the grey area the ultra-open conformational space The results indicate that the simulation engine has no substantial impact on the sampled ultra-open conformations. **b)** Comparison of membrane composition and force fields: Distribution of the TM2 (2.46)–TM6 (6.37) distance for the active OR51G2 system under different simulation conditions. From left to right: the original simulation using a 100% POPC membrane and the CHARMM36m force field; a simulation with a modified membrane composition containing 30% cholesterol and 70% POPC; and a simulation using the AMBER force field with a 100% POPC membrane. Black points indicate the starting distance of each replicate. The dashed horizontal line denotes the mAF active model starting structure and the grey area the ultra-open conformational space. The results indicate that membrane composition and the force field impact the sampling of ultra-open conformations.

## Supplementary Tables

**Supplementary Table 1.** Number of resolved receptors per GPCR family.

| **Class** | **Family** | **N. unresolved** | **N. resolved** | **% resolved** |
|---|---|---|---|---|
| A | Orphan receptors | 55 | 25 | 31.20 |
| A | Peptide receptors | 18 | 58 | 76.30 |
| A | Aminergic receptors | 1 | 35 | 97.20 |
| A | Lipid receptors | 12 | 24 | 66.70 |
| A | Protein receptors | 9 | 21 | 70.00 |
| A | Olfactory receptors | 24 | 2 | 7.70 |
| T | Sensory receptors | 23 | 2 | 8.00 |
| B1 | Peptide receptors | 0 | 15 | 100.00 |
| B2 | Adhesion receptors | 8 | 5 | 38.50 |
| A | Nucleotide receptors | 6 | 6 | 50.00 |
| F | Protein receptors | 4 | 7 | 63.60 |
| C | Amino acid receptors | 2 | 8 | 80.00 |
| C | Orphan receptors | 4 | 3 | 42.90 |
| A | Sensory receptors | 5 | 2 | 28.60 |
| A | Alicarboxylic acid receptors | 2 | 3 | 60.00 |
| Other | Orphan receptors | 5 | 0 | 0.00 |
| C | Sensory receptors | 3 | 0 | 0.00 |
| A | Steroid receptors | 0 | 2 | 100.00 |
| A | Melatonin receptors | 0 | 2 | 100.00 |
| C | Ion receptors | 0 | 1 | 100.00 |

**Supplementary Table 2.**
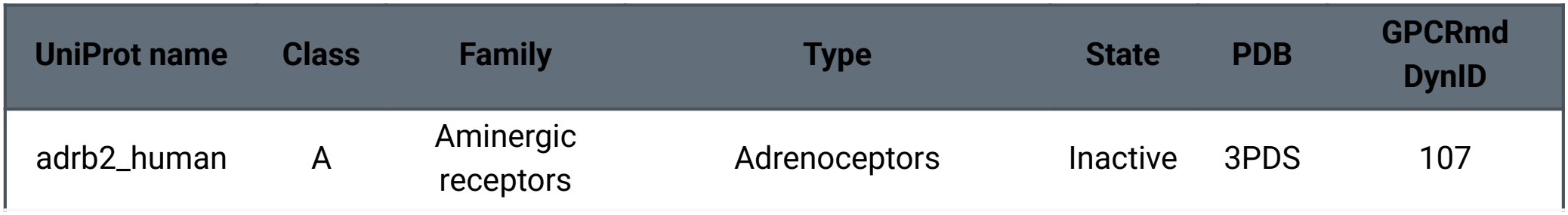
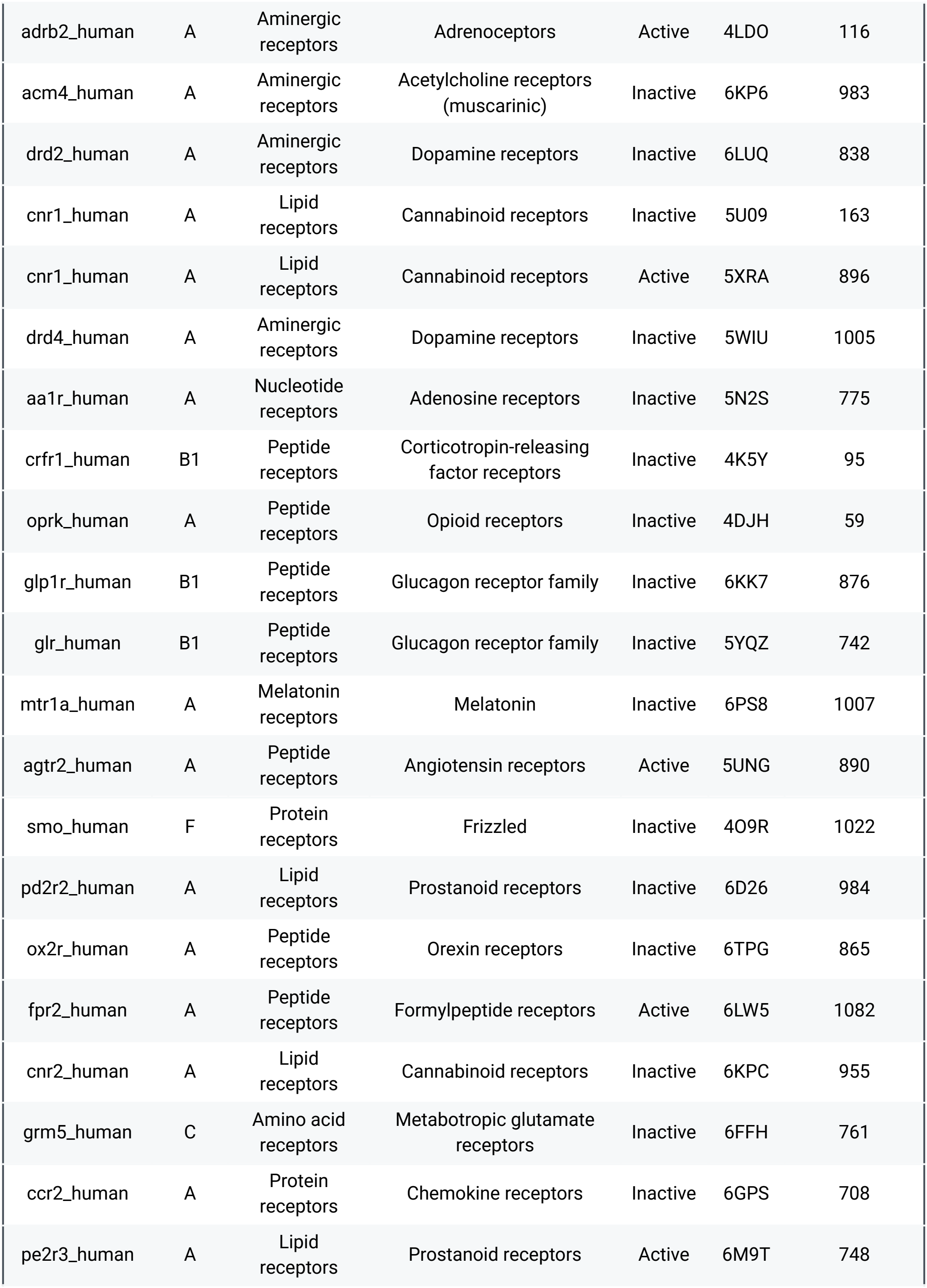
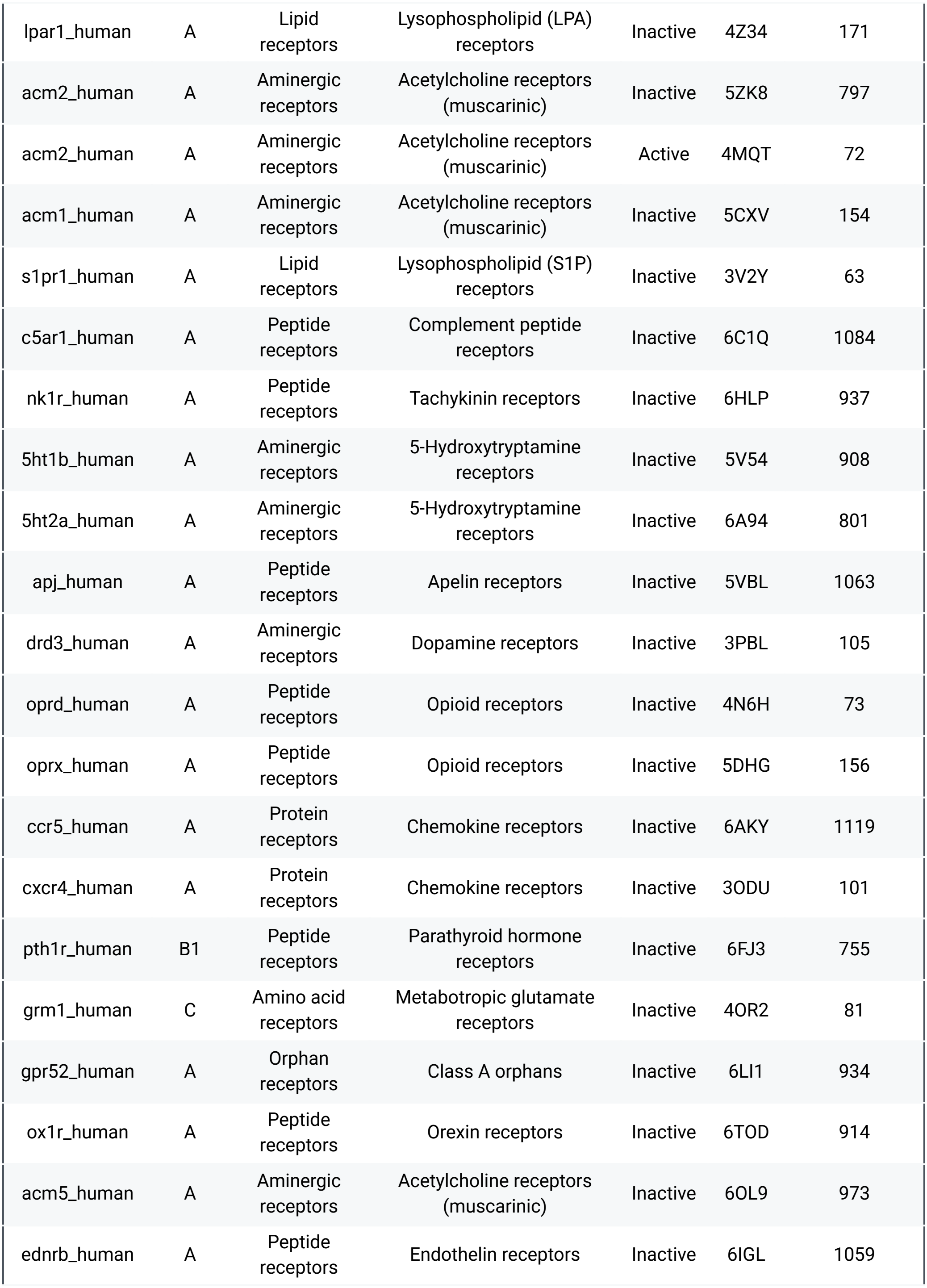
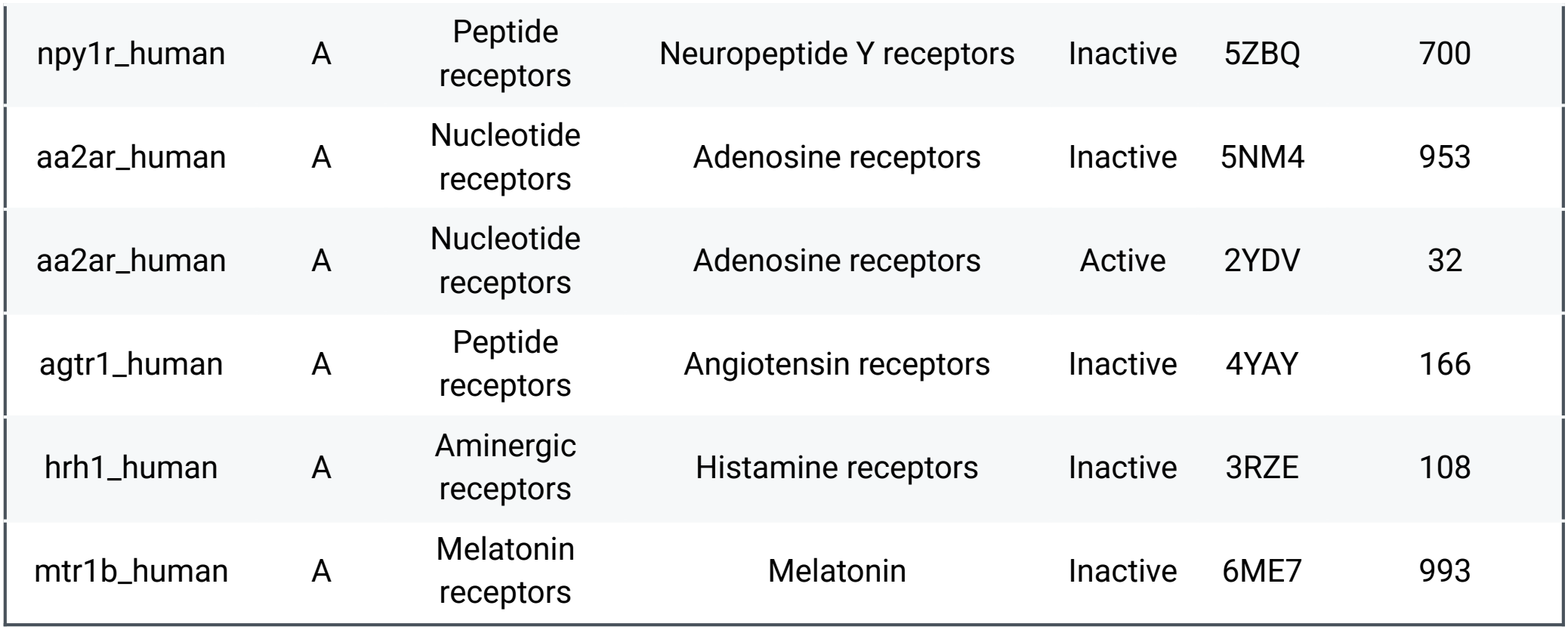
GPCRmd simulations used in the relative stability of segment dynamics analysis.

| **UniProt name** | **Class** | **Family** | **Type** | **State** | **PDB** | **GPCRmd DynID** |
|---|---|---|---|---|---|---|
| adrb2_human | A | Aminergic receptors | Adrenoceptors | Inactive | 3PDS | 107 |
| adrb2_human | A | Aminergic receptors | Adrenoceptors | Active | 4LDO | 116 |
| acm4_human | A | Aminergic receptors | Acetylcholine receptors (muscarinic) | Inactive | 6KP6 | 983 |
| drd2_human | A | Aminergic receptors | Dopamine receptors | Inactive | 6LUQ | 838 |
| cnr1_human | A | Lipid receptors | Cannabinoid receptors | Inactive | 5U09 | 163 |
| cnr1_human | A | Lipid receptors | Cannabinoid receptors | Active | 5XRA | 896 |
| drd4_human | A | Aminergic receptors | Dopamine receptors | Inactive | 5WIU | 1005 |
| aa1r_human | A | Nucleotide receptors | Adenosine receptors | Inactive | 5N2S | 775 |
| crfr1_human | B1 | Peptide receptors | Corticotropin-releasing factor receptors | Inactive | 4K5Y | 95 |
| oprk_human | A | Peptide receptors | Opioid receptors | Inactive | 4DJH | 59 |
| glp1r_human | B1 | Peptide receptors | Glucagon receptor family | Inactive | 6KK7 | 876 |
| glr_human | B1 | Peptide receptors | Glucagon receptor family | Inactive | 5YQZ | 742 |
| mtr1a_human | A | Melatonin receptors | Melatonin | Inactive | 6PS8 | 1007 |
| agtr2_human | A | Peptide receptors | Angiotensin receptors | Active | 5UNG | 890 |
| smo_human | F | Protein receptors | Frizzled | Inactive | 4O9R | 1022 |
| pd2r2_human | A | Lipid receptors | Prostanoid receptors | Inactive | 6D26 | 984 |
| ox2r_human | A | Peptide receptors | Orexin receptors | Inactive | 6TPG | 865 |
| fpr2_human | A | Peptide receptors | Formylpeptide receptors | Active | 6LW5 | 1082 |
| cnr2_human | A | Lipid receptors | Cannabinoid receptors | Inactive | 6KPC | 955 |
| grm5_human | C | Amino acid receptors | Metabotropic glutamate receptors | Inactive | 6FFH | 761 |
| ccr2_human | A | Protein receptors | Chemokine receptors | Inactive | 6GPS | 708 |
| pe2r3_human | A | Lipid receptors | Prostanoid receptors | Active | 6M9T | 748 |
| lpar1_human | A | Lipid receptors | Lysophospholipid (LPA) receptors | Inactive | 4Z34 | 171 |
| acm2_human | A | Aminergic receptors | Acetylcholine receptors (muscarinic) | Inactive | 5ZK8 | 797 |
| acm2_human | A | Aminergic receptors | Acetylcholine receptors (muscarinic) | Active | 4MQT | 72 |
| acm1_human | A | Aminergic receptors | Acetylcholine receptors (muscarinic) | Inactive | 5CXV | 154 |
| s1pr1_human | A | Lipid receptors | Lysophospholipid (S1P) receptors | Inactive | 3V2Y | 63 |
| c5ar1_human | A | Peptide receptors | Complement peptide receptors | Inactive | 6C1Q | 1084 |
| nk1r_human | A | Peptide receptors | Tachykinin receptors | Inactive | 6HLP | 937 |
| 5ht1b_human | A | Aminergic receptors | 5-Hydroxytryptamine receptors | Inactive | 5V54 | 908 |
| 5ht2a_human | A | Aminergic receptors | 5-Hydroxytryptamine receptors | Inactive | 6A94 | 801 |
| apj_human | A | Peptide receptors | Apelin receptors | Inactive | 5VBL | 1063 |
| drd3_human | A | Aminergic receptors | Dopamine receptors | Inactive | 3PBL | 105 |
| oprd_human | A | Peptide receptors | Opioid receptors | Inactive | 4N6H | 73 |
| oprx_human | A | Peptide receptors | Opioid receptors | Inactive | 5DHG | 156 |
| ccr5_human | A | Protein receptors | Chemokine receptors | Inactive | 6AKY | 1119 |
| cxcr4_human | A | Protein receptors | Chemokine receptors | Inactive | 3ODU | 101 |
| pth1r_human | B1 | Peptide receptors | Parathyroid hormone receptors | Inactive | 6FJ3 | 755 |
| grm1_human | C | Amino acid receptors | Metabotropic glutamate receptors | Inactive | 4OR2 | 81 |
| gpr52_human | A | Orphan receptors | Class A orphans | Inactive | 6LI1 | 934 |
| ox1r_human | A | Peptide receptors | Orexin receptors | Inactive | 6TOD | 914 |
| acm5_human | A | Aminergic receptors | Acetylcholine receptors (muscarinic) | Inactive | 6OL9 | 973 |
| ednrb_human | A | Peptide receptors | Endothelin receptors | Inactive | 6IGL | 1059 |
| npy1r_human | A | Peptide receptors | Neuropeptide Y receptors | Inactive | 5ZBQ | 700 |
| aa2ar_human | A | Nucleotide receptors | Adenosine receptors | Inactive | 5NM4 | 953 |
| aa2ar_human | A | Nucleotide receptors | Adenosine receptors | Active | 2YDV | 32 |
| agtr1_human | A | Peptide receptors | Angiotensin receptors | Inactive | 4YAY | 166 |
| hrh1_human | A | Aminergic receptors | Histamine receptors | Inactive | 3RZE | 108 |
| mtr1b_human | A | Melatonin receptors | Melatonin | Inactive | 6ME7 | 993 |

**Supplementary Table 3.**
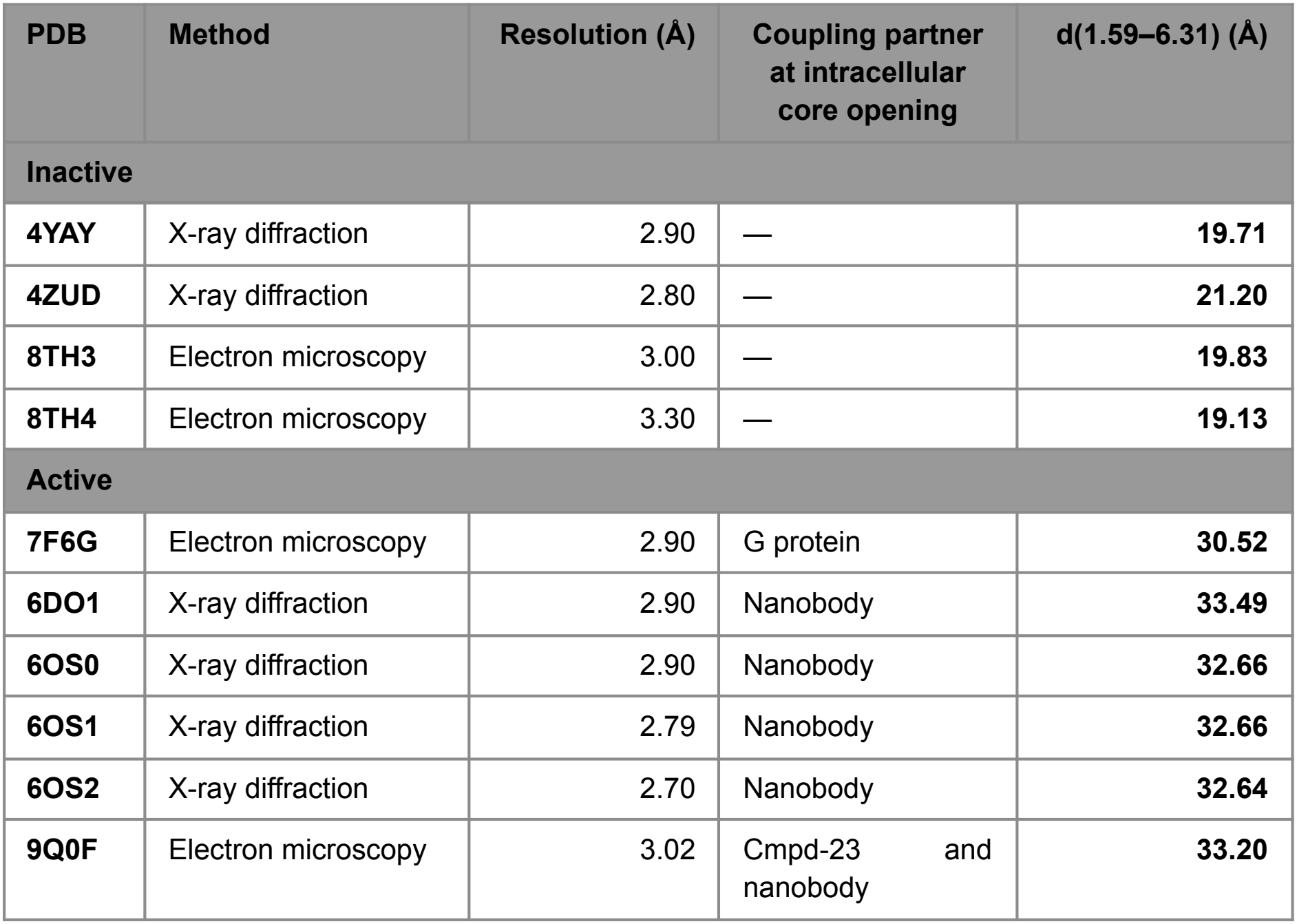
TM1–TM6 core-opening distances of experimentally solved AT1R structures. Distance between the Cα atoms of GPCRdb generic positions 1.59 (TM1) and 6.31 (TM6) in deposited structures of the angiotensin II type 1 receptor (AT1R, UniProt P30556), grouped by receptor state. For each structure, the PDB code, experimental method, resolution and intracellular coupling partner are listed. Inactive structures show distances of 19.1–21.2 Å. The G protein-bound structure (7F6G) reaches 30.5 Å, and nanobody-bound active structures show the largest openings (32.6–33.5 Å), up to about 3 Å beyond the G protein-bound state.

**Supplementary Table 4.**
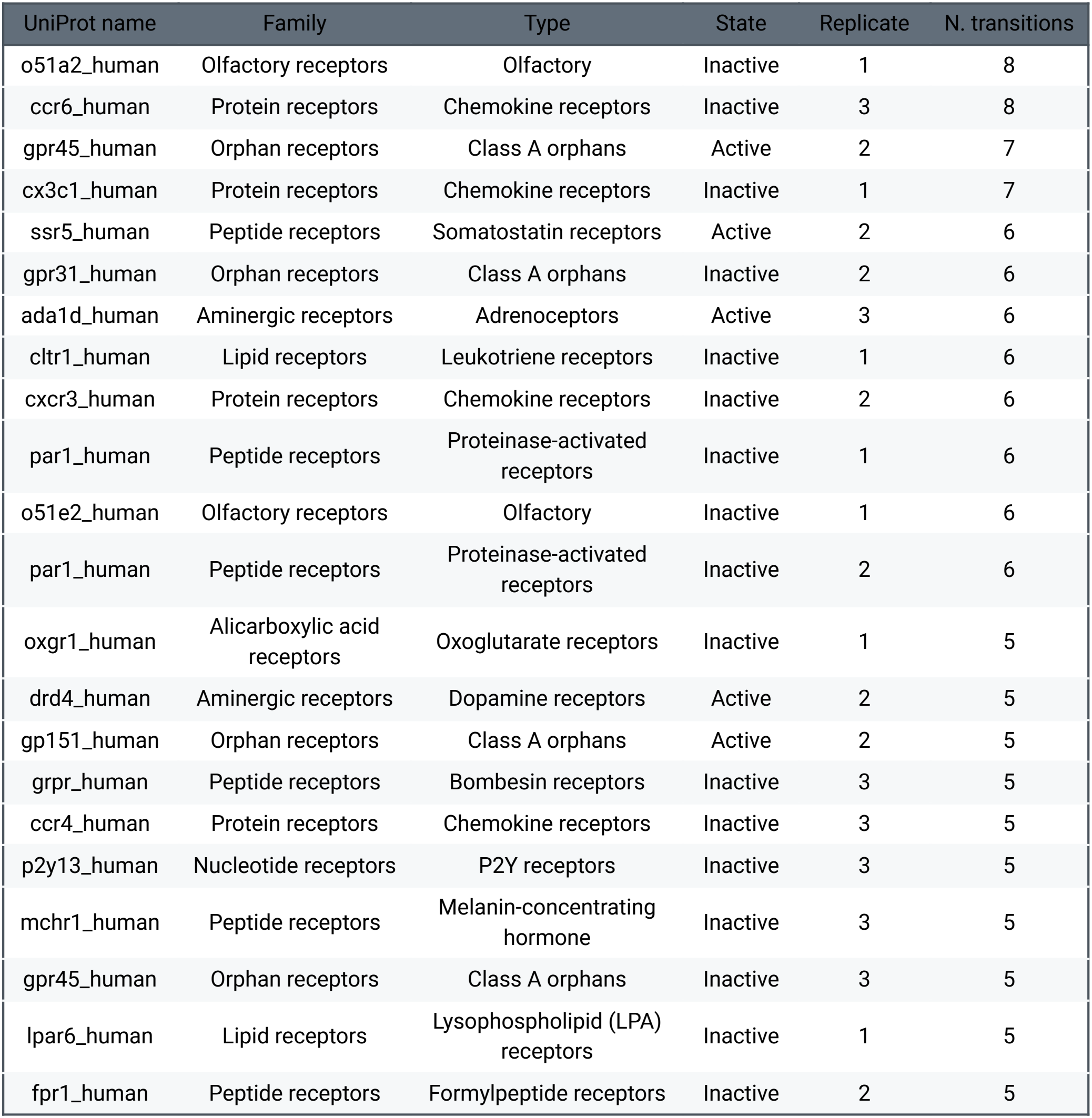
Number of state transitions (open to close + close to open). Replicates above 5 transitions are displayed in the table.

| UniProt name | Family | Type | State | Replicate | N. transitions |
|---|---|---|---|---|---|
| o51a2_human | Olfactory receptors | Olfactory | Inactive | 1 | 8 |
| ccr6_human | Protein receptors | Chemokine receptors | Inactive | 3 | 8 |
| gpr45_human | Orphan receptors | Class A orphans | Active | 2 | 7 |
| cx3c1_human | Protein receptors | Chemokine receptors | Inactive | 1 | 7 |
| ssr5_human | Peptide receptors | Somatostatin receptors | Active | 2 | 6 |
| gpr31_human | Orphan receptors | Class A orphans | Inactive | 2 | 6 |
| ada1d_human | Aminergic receptors | Adrenoceptors | Active | 3 | 6 |
| cltr1_human | Lipid receptors | Leukotriene receptors | Inactive | 1 | 6 |
| cxcr3_human | Protein receptors | Chemokine receptors | Inactive | 2 | 6 |
| par1_human | Peptide receptors | Proteinase-activated receptors | Inactive | 1 | 6 |
| o51e2_human | Olfactory receptors | Olfactory | Inactive | 1 | 6 |
| par1_human | Peptide receptors | Proteinase-activated receptors | Inactive | 2 | 6 |
| oxgr1_human | Alicarboxylic acid receptors | Oxoglutarate receptors | Inactive | 1 | 5 |
| drd4_human | Aminergic receptors | Dopamine receptors | Active | 2 | 5 |
| gp151_human | Orphan receptors | Class A orphans | Active | 2 | 5 |
| grpr_human | Peptide receptors | Bombesin receptors | Inactive | 3 | 5 |
| ccr4_human | Protein receptors | Chemokine receptors | Inactive | 3 | 5 |
| p2y13_human | Nucleotide receptors | P2Y receptors | Inactive | 3 | 5 |
| mchr1_human | Peptide receptors | Melanin-concentrating hormone | Inactive | 3 | 5 |
| gpr45_human | Orphan receptors | Class A orphans | Inactive | 3 | 5 |
| lpar6_human | Lipid receptors | Lysophospholipid (LPA) receptors | Inactive | 1 | 5 |
| fpr1_human | Peptide receptors | Formylpeptide receptors | Inactive | 2 | 5 |

**Supplementary Table 5.**
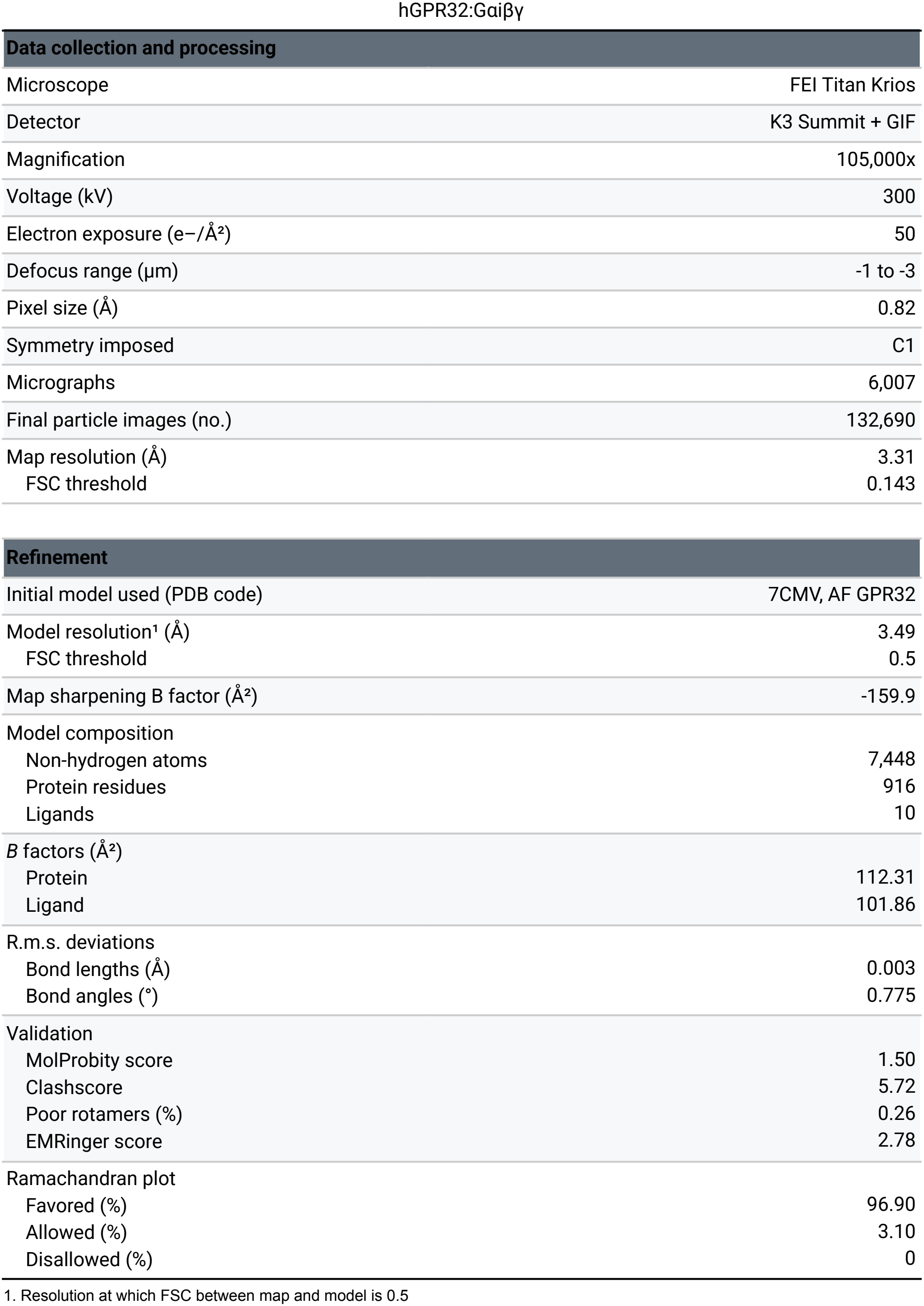
Cryo-EM data collection, refinement and validation statistics.

| hGPR32:Gαiβγ |  |
|---|---|
| **Data collection and processing** |  |
| Microscope | FEI Titan Krios |
| Detector | K3 Summit + GIF |
| Magnification | 105,000x |
| Voltage (kV) | 300 |
| Electron exposure (e–/Å<sup>2</sup>) | 50 |
| Defocus range (µm) | -1 to -3 |
| Pixel size (Å) | 0.82 |
| Symmetry imposed | C1 |
| Micrographs | 6,007 |
| Final particle images (no.) | 132,690 |
| Map resolution (Å)<br>FSC threshold | 3.31<br>0.143 |
| **Refinement** |  |
| Initial model used (PDB code) | 7CMV, AF GPR32 |
| Model resolution<sup>1</sup> (Å)<br>FSC threshold | 3.49<br>0.5 |
| Map sharpening B factor (Å<sup>2</sup>) | -159.9 |
| Model composition<br>Non-hydrogen atoms<br>Protein residues<br>Ligands | 7,448<br>916<br>10 |
| *B* factors (Å<sup>2</sup>)<br>Protein<br>Ligand | 112.31<br>101.86 |
| R.m.s. deviations<br>Bond lengths (Å)<br>Bond angles (°) | 0.003<br>0.775 |
| Validation<br>MolProbity score<br>Clashscore<br>Poor rotamers (%)<br>EMRinger score | 1.50<br>5.72<br>0.26<br>2.78 |
| Ramachandran plot<br>Favored (%)<br>Allowed (%)<br>Disallowed (%) | 96.90<br>3.10<br>0 |

1. Resolution at which FSC between map and model is 0.5

**Supplementary Table 6.**
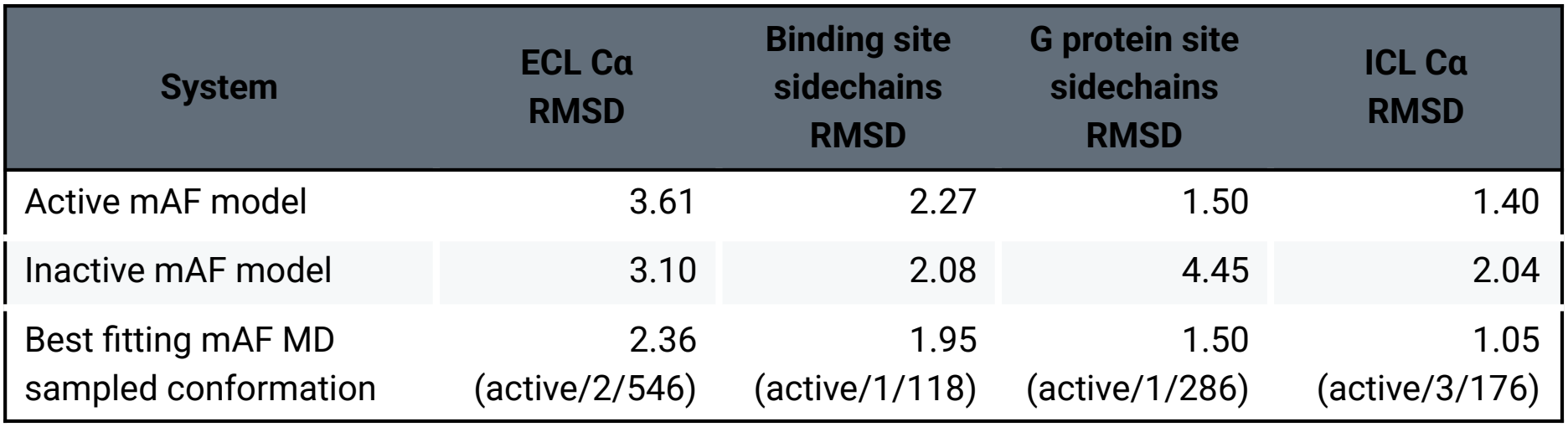
Comparison of GPR32 mAF models and conformations with the cryo-EM structure. The conformation showing the smallest structural deviation is indicated in brackets as (activation state/replicate/frame).

**Supplementary Table 7.**
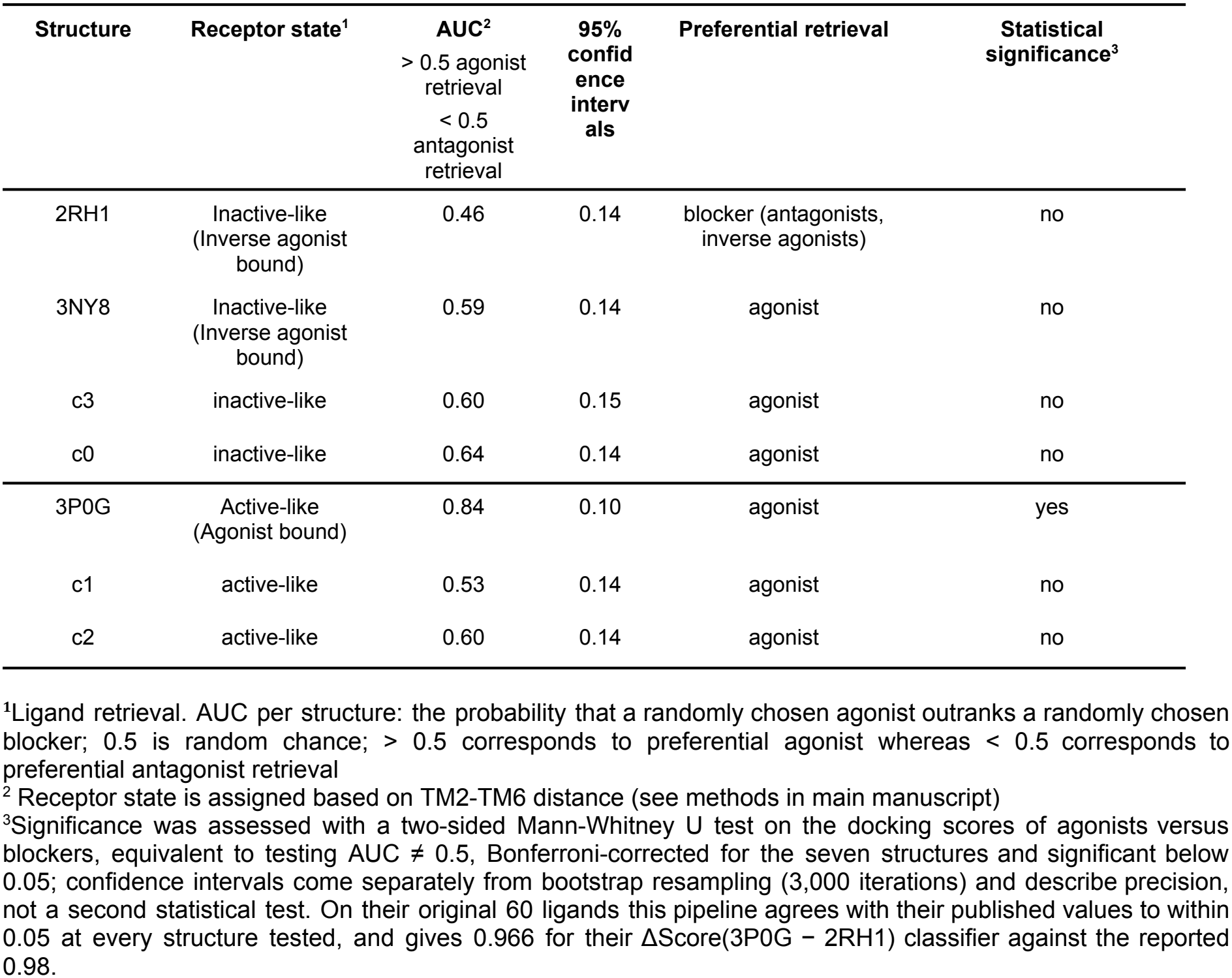
Functional hit enrichment (agonist versus blocker) for experimental and mAF-MD-derived β2AR conformations, assessed by docking-based ROC-AUC analysis. The detailed method and results explanation are found in the footnote.

**Supplementary Table 8.** Site-directed mutagenesis and its impact on ligand binding.

|  | **Ki (nM)** |  |  |  |
| **Compounds** | **h5-HT<sub>1A</sub>** | **Y2.64A** | **Y7.43A** | **W6.48A** |
|---|---|---|---|---|
| Z822213796 | 6.1 ± 0.3 | 22.6 ± 8.5 | n.a. | n.a. |
| Z379486682 | 132.7 ± 55.2 | 69.7 ± 18.8 | n.a. | n.a. |
| 8-OH-DPAT | 0.8 ± 0.1 | 1.2 ± 0.1 | No binding detected | No binding detected |

**Supplementary Table 9.** Residues generic numbering equivalents across GPCR classes, based on structural alignment of representative receptor structures. For each class, one residue per transmembrane helix is listed, located approximately at the same intracellular height as residues 2.46x46 (TM2), 6.37x37 (TM6), and 7.53x53 (TM7) in class A receptors.

| **A (6GDG)** | **B1 (6WI9)** | **B2 (7SF7)** | **C (7DTT)** | **F (8J9N)** | **T (9IIX)** |
|---|---|---|---|---|---|
| 1.53 | 1.57 | 1.57 | 1.54 | 1.53 | 1.53 |
| 2.46 | 2.53 | 2.53 | 2.49 | 2.47 | 2.46 |
| 3.46 | 3.50 | 3.50 | 3.42 | 3.46 | 3.46 |
| 4.46 | 4.46 | 4.46 | 4.35 | 4.46 | 4.43 |
| 5.58 | 5.54 | 5.54 | 5.54 | 5.62 | 5.58 |
| 6.37 | 6.45 | 6.45 | 6.39 | 6.34 | 6.41 |
| 7.53 | 7.53 | 7.53 | 7.44 | 7.55 | 7.53 |

**Supplementary Table 10.** mAF microswitches validation - list of simulated receptors and PDBs used for the analysis.

| **Microswitch** | **Simulated receptors** | **Inactive PDBs** | **Active PDBs** |
|---|---|---|---|
| **Ionic lock**<br>(84 simulated receptors, 138 inactive PDBs belonging to 22 receptors, and 193 active PDBs belonging to 45 receptors) | TAAR5, GPR37, G37L1, LGR5, GPR75, OPSR, OPSG, ADRB2, OPSD, ACM2, ACM4, ADRB1, 5HT1A, ACM5, ADA2A, AA3R, ACM1, ADRB3, DRD2, TSHR, ADA2B, ADA2C, ACM3, CNR1, DRD1, TA2R, DRD4, DRD5, LSHR, FSHR, HRH2, ADA1D, 5HT1D, 5HT1B, 5HT2A, 5HT2C, 5HT1E, AA2AR, AA2BR, BKRB2, AA1R, SSR1, SSR2, 5HT1F, SSR4, SSR3, 5HT7R, CNR2, PE2R1, SSR5, ADA1A, HRH1, ADA1B, PE2R4, DRD3, 5HT2B, PE2R2, PI2R, 5HT5A, MTR1A, MTR1B, GPR85, MTR1L, 5HT4R, GP176, FFAR4, OPN5, GP141, GP135, O51A2, GP119, TAAR8, TAAR6, TAAR9, TAAR1, GPR21, OPN3, GP173, GPR27, TAAR3, TAAR2, OPN4, GPR52, HRH3 | 2R4R, 2R4S, 2RH1, 3D4S, 3EML, 3NY8, 3NY9, 3NYA, 3PBL, 3PDS, 3PWH, 3REY, 3RFM, 3RZE, 3UZA, 3UZC, 3VG9, 3VGA, 4EIY, 4GBR, 5CXV, 5D5A, 5D5B, 5D6L, 5IU4, 5IU7, 5IU8, 5IUA, 5IUB, 5JTB, 5K2A, 5K2B, 5K2C, 5K2D, 5MZJ, 5MZP, 5N2R, 5N2S, 5NLX, 5NM2, 5NM4, 5OLG, 5OLH, 5OLO, 5OLV, 5OLZ, 5OM1, 5OM4, 5TGZ, 5U09, 5UEN, 5UIG, 5UVI, 5V54, 5VRA, 5YC8, 5YHL, 5YWY, 5ZK3, 5ZKB, 5ZKC, 5ZTY, 6A93, 6A94, 6AQF, 6BQH, 6CM4, 6GT3, 6IIU, 6IIV, 6JZH, 6KP6, 6KPC, 6KQI, 6KUW, 6LPJ, 6LPK, 6LPL, 6LUQ, 6MH8, 6OBA, 6OL9, 6PRZ, 6PS0, 6PS1, 6PS2, 6PS3, 6PS4, 6PS5, 6PS6, 6PS7, 6S0L, 6S0Q, 6WH4, 6WJC, 6WQA, 6ZDR, 6ZDV, 7ARO, 7BVQ, 7DFP, 7F61, 7FEE, 7PX4, 7PYR, 7RM5, 7T32, 7T9M, 7VOD, 7VOE, 7WC4, 7WC5, 7WC6, 7WC7, 7WC8, 7WC9, 7XN9, 7XNA, 8A2O, 8A2P, 8C9W, 8CIC, 8CU6, 8CU7, 8DU3, 8FYN, 8GNE, 8GNG, 8JJL, 8JT8, 8JWY, 8JWZ, 8PWN, 8X5X, 8X5Y, 8X63, 8X64, 9B9Y | 2YDO, 2YDV, 3QAK, 3SN6, 4LDE, 4LDL, 4LDO, 4MQS, 4QKX, 4UG2, 4UHR, 4ZWJ, 5DGY, 5TUD, 5W0P, 5WF5, 5WF6, 5XR8, 5XRA, 6BQG, 6CMO, 6D9H, 6G79, 6K41, 6K42, 6KPF, 6KPG, 6MXT, 6N48, 6NI3, 6PT0, 6VMS, 6WHA, 7BU7, 7CMU, 7CMV, 7CX2, 7CX3, 7CX4, 7D7M, 7DB6, 7DFL, 7DHI, 7DHR, 7E2X, 7E2Y, 7E2Z, 7E32, 7E33, 7EJ0, 7EJ8, 7EJA, 7EJK, 7EZC, 7F0T, 7F1O, 7F1Z, 7F23, 7F24, 7F2O, 7F6I, 7FIG, 7FIH, 7JOZ, 7JV5, 7JVP, 7JVQ, 7JVR, 7LD3, 7LD4, 7LJC, 7LJD, 7RAN, 7SRR, 7T8X, 7T90, 7T94, 7T96, 7T9I, 7T9N, 7TRK, 7TRP, 7TRQ, 7TRS, 7UM5, 7UTZ, 7V3Z, 7V68, 7V69, 7V6A, 7VGZ, 7W6P, 7W7E, 7WIC, 7WIG, 7WJ5, 7WV9, 7X2C, 7X2D, 7X2F, 7X5H, 7XK9, 7XKA, 7XMR, 7XMS, 7XMT, 7XW5, 7XW6, 7XY6, 7XY7, 7XZ5, 7Y24, 7Y26, 7Y27, 7YAC, 7YAE, 7YM8, 7YMH, 8DPF, 8DPG, 8DPH, 8DPI, 8E9W, 8E9X, 8EA0, 8FX5, 8FY8, 8FYE, 8FYL, 8FYT, 8FYX, 8G59, 8GAG, 8GD9, 8GDB, 8GFX, 8GHV, 8GUQ, 8GUR, 8GUS, 8GUT, 8H4K, 8H4L, 8HDO, 8HDP, 8I2G, 8ID3, 8ID4, 8ID6, 8ID8, 8ID9, 8IKG, 8IKH, 8IRR, 8IRS, 8IRT, 8IRV, 8IU2, 8IYS, 8JJ8, 8JLP, 8JSP, 8JT6, 8JXR, 8JXS, 8K8J, 8PJK, 8PKM, 8T3O, 8T3Q, 8TZQ, 8U02, 8UGW, 8UGY, 8UH3, 8UWL, 8V6U, 8W8B, 8WDT, 8WRZ, 8X16, 8X17, 8X3L, 8X79, 8X7A, 8X8L, 8X8N, 8YN2, 8YN3, 8YN5, 8YN6, 8YUU, 8ZCJ |
| **Toggle switch** (80 simulated receptors, 154 inactive PDBs belonging to 21 receptors, and 357 active PDBs belonging to 58 receptors) | ACKR2, TAAR5, GP182, ADRB2, ADRB1, 5HT1A, ADA2A, AA3R, ADRB3, DRD2, ADA2B, ADA2C, NK2R, DRD1, C5AR1, DRD4, DRD5, HRH2, CXCR1, CXCR2, ADA1D, NK1R, ACKR3, NPY1R, 5HT1D, 5HT1B, 5HT2A, 5HT2C, 5HT1E, AA2AR, AA2BR, NK3R, BKRB2, AA1R, SSR1, SSR2, 5HT1F, MC4R, CCR1, SSR3, 5HT7R, ADA1A, HRH1, ADA1B, OPRM, DRD3, OPRD, OPRK, 5HT2B, CCR2, MC3R, GPR3, XCR1, BKRB1, GALR1, 5HT5A, MTR1A, NPBW2, CX3C1, AGTR2, NPY4R, 5HT6R, CCR3, CCR4, CCR5, ACTHR, MTR1L, 5HT4R, GPR19, FFAR4, GP139, RL3R2, QRFPR, TAAR1, NPY6R, GPR61, NMUR2, OPN3, TAAR3, TAAR2 | 2R4R, 2R4S, 2RH1, 3D4S, 3EML, 3KJ6, 3NY8, 3NY9, 3NYA, 3PBL, 3PDS, 3PWH, 3REY, 3RFM, 3RZE, 3UZA, 3UZC, 3VG9, 3VGA, 4DJH, 4EIY, 4GBR, 4IAQ, 4IAR, 4MBS, 4N6H, 4RWA, 4RWD, 5D5A, 5D5B, 5D6L, 5IU4, 5IU7, 5IU8, 5IUA, 5IUB, 5JQH, 5JTB, 5K2A, 5K2B, 5K2C, 5K2D, 5MZJ, 5MZP, 5N2R, 5N2S, 5NLX, 5NM2, 5NM4, 5O9H, 5OLG, 5OLH, 5OLO, 5OLV, 5OLZ, 5OM1, 5OM4, 5T1A, 5UEN, 5UIG, 5UIW, 5UVI, 5V54, 5VRA, 5WIU, 5WIV, 5X7D, 5ZBH, 5ZBQ, 6A93, 6A94, 6AKX, 6AKY, 6AQF, 6BQH, 6C1Q, 6C1R, 6E59, 6GPS, 6GPX, 6GT3, 6HLL, 6HLO, 6HLP, 6J20, 6J21, 6JZH, 6LFL, 6LPJ, 6LPK, 6LPL, 6MEO, 6MET, 6MH8, 6OBA, 6PRZ, 6PS0, 6PS1, 6PS2, 6PS3, 6PS4, 6PS5, 6PS6, 6PS7, 6S0L, 6S0Q, 6VI4, 6WGT, 6WH4, 6WQA, 6ZDR, 6ZDV, 7ARO, 7BVQ, 7C61, 7DFP, 7F1T, 7PX4, 7PYR, 7RM5, 7T32, 7UL5, 7VOD, 7VOE, 7WC4, 7WC5, 7WC6, 7WC7, 7WC8, 7WC9, 7XN9, 7XNA, 7YMJ, 8A2O, 8A2P, 8C9W, 8CIC, 8CU6, 8CU7, 8DU3, 8FYN, 8GNE, 8GNG, 8HN1, 8JJL, 8JJO, 8JT8, 8JWY, 8JWZ, 8PWN, 8X5X, 8X5Y, 8X63, 8X64 | 2YDO, 2YDV, 3P0G, 3QAK, 3SN6, 4LDE, 4LDL, 4LDO, 4QKX, 4UG2, 4UHR, 5G53, 5TUD, 5UNF, 5UNG, 5UNH, 5WF5, 5WF6, 5XJM, 6B73, 6BQG, 6D9H, 6E67, 6G79, 6GDG, 6JOD, 6K41, 6K42, 6LFM, 6LFO, 6MXT, 6N48, 6NI3, 6PT2, 6PT3, 6VMS, 6WHA, 7AUE, 7BTS, 7BU6, 7BU7, 7BZ2, 7C6A, 7CKW, 7CKX, 7CKY, 7CKZ, 7CMU, 7CMV, 7CRH, 7DB6, 7DFL, 7DHI, 7DHR, 7E2X, 7E2Y, 7E2Z, 7E32, 7E33, 7EJ0, 7EJ8, 7EJA, 7EJK, 7F0T, 7F1O, 7F1Q, 7F1R, 7F1S, 7F1Z, 7F23, 7F24, 7F2O, 7F53, 7F54, 7F55, 7F58, 7F6H, 7F6I, 7JNI, 7JOZ, 7JV5, 7JVP, 7JVQ, 7JVR, 7LD3, 7LD4, 7LJC, 7LJD, 7O7F, 7P00, 7P02, 7PIU, 7PIV, 7RAN, 7RMG, 7RMH, 7RMI, 7SK3, 7SK4, 7SK5, 7SK6, 7SK7, 7SK8, 7SK9, 7SRR, 7SRS, 7T10, 7T11, 7UM5, 7UM6, 7UM7, 7VGX, 7VGY, 7VGZ, 7VL8, 7VL9, 7VLA, 7VUG, 7VUH, 7VUI, 7VUJ, 7W55, 7W57, 7W6P, 7W7E, 7WIC, 7WIG, 7WJ5, 7WQ3, 7X2C, 7X2D, 7X2F, 7X5H, 7X9A, 7X9Y, 7XAT, 7XAU, 7XAV, 7XBW, 7XBX, 7XJJ, 7XK8, 7XK9, 7XKA, 7XMR, 7XT8, 7XT9, 7XTA, 7XTB, 7XWO, 7XY6, 7XY7, 7Y1F, 7Y24, 7Y26, 7Y27, 7Y64, 7Y65, 7Y66, 7Y67, 7YAC, 7YAE, 7YIT, 7YJ4, 7YK6, 7YK7, 7YM8, 7YMH, 7YS6, 8DPF, 8DPG, 8DPH, 8DPI, 8DZP, 8DZQ, 8DZR, 8DZS, 8EF5, 8EF6, 8EFB, 8EFL, 8EFO, 8EFQ, 8F7Q, 8F7R, 8F7S, 8F7W, 8FEG, 8FY8, 8FYE, 8FYL, 8FYT, 8FYX, 8G59, 8GDZ, 8GE1, 8GE2, 8GE3, 8GE4, 8GE5, 8GE6, 8GE7, 8GE8, 8GE9, 8GEA, 8GEB, 8GEC, 8GED, 8GEE, 8GEF, 8GEG, 8GEH, 8GEI, 8GFV, 8GFW, 8GFX, 8GFY, 8GFZ, 8GG0, 8GG1, 8GG2, 8GG3, 8GG4, 8GG5, 8GG6, 8GG7, 8GG8, 8GG9, 8GGA, 8GGB, 8GGC, 8GGE, 8GGF, 8GGI, 8GGJ, 8GGK, 8GGL, 8GGM, 8GGN, 8GGO, 8GGP, 8GGQ, 8GGR, 8GGS, 8GGT, 8GGU, 8GGV, 8GGW, 8GGX, 8GGY, 8GGZ, 8GH0, 8GH1, 8GY7, 8H4I, 8H4K, 8H4L, 8HDO, 8HDP, 8HK5, 8IA2, 8IC0, 8ID3, 8ID4, 8ID6, 8ID8, 8ID9, 8IOC, 8IRR, 8IRS, 8IRT, 8IRV, 8IYS, 8JBF, 8JJ8, 8JLN, 8JLO, 8JLP, 8JLQ, 8JLR, 8JLZ, 8JSO, 8JSP, 8JT6, 8JXR, 8JXS, 8JZZ, 8K6M, 8K6O, 8K9K, 8K9L, 8KGK, 8PJK, 8PKM, 8POK, 8QJ2, 8T3O, 8T3Q, 8TB0, 8TB7, 8THK, 8THL, 8TZQ, 8U02, 8U26, 8U8F, 8UGW, 8UGY, 8UH3, 8UHB, 8UNL, 8UNM, 8UNN, 8UNO, 8UNP, 8UNQ, 8UNR, 8UNS, 8UNT, 8UNU, 8UNV, 8UNW, 8UNX, 8UNY, 8UNZ, 8UO0, 8UO1, 8UO2, 8UO3, 8UO4, 8UWL, 8V6U, 8W87, 8W88, 8W89, 8W8A, 8W8B, 8WC8, 8WCA, 8WDT, 8WW2, 8WZ2, 8X16, 8X17, 8X2K, 8YN2, 8YN3, 8YN4, 8ZH8, 8ZSJ, 8ZSP, 9AST, 9CBL, 9CBM, 9IJD, 9IJE, 9JKQ |
| **NPxxY** (222 simulated receptors, 246 inactive PDBs belonging to 50 receptors, and 610 active PDBs belonging to 121 receptors) | GPR25, PAR3, CCRL2, CXCR6, ACKR2, TAAR5, FFAR3, GPR42, MTLR, GALR2, OX1R, OX2R, GALR3, LGR5, S1PR2, GPR75, S1PR4, OPSR, OPSG, ADRB2, OPSD, ACM2, ACM4, ADRB1, 5HT1A, ACM5, ADA2A, AA3R, ACM1, ADRB3, DRD2, TSHR, ADA2B, ADA2C, ACM3, NK2R, S1PR1, FPR1, CNR1, DRD1, C5AR1, DRD4, DRD5, LSHR, FSHR, HRH2, CXCR1, CXCR2, FPR3, FPR2, ADA1D, NK1R, ACKR3, PAR1, NPY1R, 5HT1D, 5HT1B, 5HT2A, 5HT2C, 5HT1E, AA2AR, AA2BR, NK3R, AA1R, AGTR1, OXYR, SSR1, SSR2, 5HT1F, SSR4, CCKAR, GASR, MC4R, CCR1, CCR7, GP183, CXCR5, SSR3, MC5R, 5HT7R, CNR2, TRFR, SSR5, ADA1A, HRH1, ADA1B, OPRM, APJ, DRD3, V1AR, OPRD, OPRK, OPRX, P2RY2, 5HT2B, CCR2, MC3R, GPR3, CML2, CCR10, GPR4, XCR1, GPR6, GALR1, GPR12, OR1G1, 5HT5A, P2RY1, V1BR, MTR1A, NPBW1, NPBW2, NPY2R, CX3C1, MTR1B, CXCR3, PRLHR, GPR15, AGTR2, NPY4R, 5HT6R, P2RY4, CCR3, CCR4, CCR5, CCR6, CCR8, CCR9, PAR2, CXCR4, ACTHR, MSHR, GPR17, MTR1L, 5HT4R, GPR18, P2Y14, LT4R1, GPR68, GPR19, C3AR, GPR33, FFAR4, OPN5, NPSR1, P2RY8, GP161, GPR26, O51D1, O51L1, O51A4, O51A2, O51S1, O51T1, O51G2, O51G1, O2T11, O51Q1, O51F2, O51A7, O51E1, RL3R2, RXFP2, LPAR1, GHSR, KISSR, TAAR8, MCHR2, P2Y11, QRFPR, GP101, OXGR1, PAR4, TAAR6, TAAR9, TAAR1, S1PR3, GPER1, GPR22, MCHR1, CML1, P2Y13, SUCR1, LGR4, GPR87, GPR62, GPR61, GPR88, NMUR2, NPFF1, OPN3, S1PR5, P2Y12, O51E2, O51V1, O51B5, O51B6, O51M1, O51J1, O51I1, O51I2, NMUR1, LPAR2, LGR6, RXFP1, ACKR4, LT4R2, GPR84, CLTR2, RL3R1, GPR83, TAAR2, OR1A1, LPAR3, OPN4, UR2R, GPR34, CLTR1, O51B4, O51B2, NPFF2, GPR45 | 2RH1, 3D4S, 3EML, 3NY8, 3NY9, 3NYA, 3OE6, 3OE8, 3PBL, 3PDS, 3PWH, 3REY, 3RFM, 3RZE, 3UON, 3UZA, 3UZC, 3V2W, 3V2Y, 3VG9, 3VGA, 4DJH, 4EA3, 4EIY, 4GBR, 4IAQ, 4IAR, 4MBS, 4N6H, 4RWA, 4RWD, 4S0V, 4Z34, 4Z35, 4Z36, 4ZJ8, 4ZJC, 4ZUD, 5CXV, 5D5A, 5D5B, 5D6L, 5DHG, 5DHH, 5DSG, 5IU4, 5IU7, 5IU8, 5IUA, 5IUB, 5JQH, 5JTB, 5K2A, 5K2B, 5K2C, 5K2D, 5MZJ, 5MZP, 5N2R, 5N2S, 5NLX, 5NM2, 5NM4, 5O9H, 5OLG, 5OLH, 5OLO, 5OLV, 5OLZ, 5OM1, 5OM4, 5T1A, 5TGZ, 5U09, 5UEN, 5UIG, 5UIW, 5UVI, 5V54, 5VBL, 5VRA, 5WIU, 5WIV, 5WQC, 5WS3, 5X7D, 5YC8, 5ZBH, 5ZBQ, 5ZK3, 5ZK8, 5ZKB, 5ZKC, 5ZTY, 6A93, 6A94, 6AKX, 6AKY, 6AQF, 6BQH, 6C1Q, 6C1R, 6CM4, 6E59, 6GPS, 6GPX, 6GT3, 6HLL, 6HLO, 6HLP, 6J20, 6J21, 6JZH, 6KNM, 6KO5, 6KP6, 6KPC, 6KQI, 6KUW, 6KUX, 6KUY, 6LFL, 6LPJ, 6LPK, 6LPL, 6LUQ, 6ME2, 6ME3, 6ME4, 6ME5, 6ME6, 6ME7, 6ME8, 6ME9, 6MEO, 6MET, 6MH8, 6OBA, 6OL9, 6PRZ, 6PS0, 6PS1, 6PS2, 6PS3, 6PS4, 6PS5, 6PS6, 6PS7, 6PS8, 6QZH, 6S0L, 6S0Q, 6TO7, 6TOD, 6TOS, 6TOT, 6TP3, 6TP4, 6TP6, 6TPG, 6TPJ, 6TPK, 6TPN, 6TQ4, 6TQ6, 6TQ7, 6TQ9, 6V9S, 6VI4, 6WGT, 6WH4, 6WJC, 6WQA, 6ZDR, 6ZDV, 6ZFZ, 6ZG4, 6ZG9, 7ARO, 7BVQ, 7C61, 7DDZ, 7DFP, 7F1T, 7F83, 7F8U, 7F8X, 7F8Y, 7FEE, 7K15, 7PX4, 7PYR, 7RM5, 7SUS, 7T32, 7T9M, 7UL5, 7VOD, 7VOE, 7WC4, 7WC5, 7WC6, 7WC7, 7WC8, 7WC9, 7XN9, 7XNA, 7XRR, 7YMJ, 8A2O, 8A2P, 8C9W, 8CIC, 8CU6, 8CU7, 8DU3, 8FYN, 8GNE, 8GNG, 8HN1, 8HNN, 8JJL, 8JJO, 8JT8, 8JWY, 8JWZ, 8K2W, 8PWN, 8T1V, 8T1W, 8TH3, 8TH4, 8TLM, 8U4R, 8WVU, 8WVV, 8WVW, 8WVY, 8X5X, 8X5Y, 8X63, 8X64, 8XFP, 8XFS, 8Y69, 9B9Y | 2YDO, 2YDV, 3P0G, 3QAK, 3SN6, 3VW7, 4LDE, 4LDL, 4LDO, 4MQS, 4MQT, 4NTJ, 4QKX, 4UG2, 4UHR, 4XNV, 4XNW, 4ZWJ, 5DGY, 5G53, 5NDD, 5NDZ, 5NJ6, 5TUD, 5UNF, 5UNG, 5UNH, 5W0P, 5WF5, 5WF6, 5XJM, 5XR8, 5XRA, 6B73, 6BQG, 6CMO, 6D9H, 6DO1, 6G79, 6GDG, 6JOD, 6K41, 6K42, 6KPF, 6KPG, 6LFM, 6LFO, 6LW5, 6N4B, 6NI3, 6OIJ, 6OIK, 6OMM, 6OS0, 6OS1, 6OS2, 6PT0, 6PT2, 6PT3, 6RZ4, 6RZ5, 6RZ6, 6RZ7, 6RZ8, 6RZ9, 6U1N, 6VMS, 6WHA, 6WWZ, 7AUE, 7BTS, 7BU6, 7BU7, 7BZ2, 7C4S, 7C6A, 7CKW, 7CKX, 7CKY, 7CKZ, 7CMU, 7CMV, 7CRH, 7DB6, 7DFL, 7DHI, 7DHR, 7E2X, 7E2Y, 7E2Z, 7E32, 7E33, 7EJ0, 7EJ8, 7EJA, 7EJK, 7EJX, 7EO2, 7EO4, 7EUO, 7EVY, 7EVZ, 7EW0, 7EW2, 7EW3, 7EW4, 7EW7, 7EZC, 7EZH, 7EZK, 7EZM, 7F0T, 7F1O, 7F1Q, 7F1R, 7F1S, 7F1Z, 7F23, 7F24, 7F4D, 7F4F, 7F4H, 7F4I, 7F53, 7F54, 7F55, 7F58, 7F6G, 7F8V, 7F8W, 7F9Y, 7F9Z, 7FIG, 7FIH, 7FII, 7JNI, 7JOZ, 7JV5, 7JVP, 7JVQ, 7JVR, 7L1U, 7L1V, 7LD3, 7LD4, 7LJC, 7LJD, 7MBX, 7MBY, 7NA7, 7NA8, 7O7F, 7P00, 7P02, 7PIU, 7PIV, 7QVM, 7RAN, 7RMG, 7RMH, 7RMI, 7RYC, 7SK3, 7SK4, 7SK5, 7SK6, 7SK7, 7SK8, 7SK9, 7SQO, 7SR8, 7SRR, 7SRS, 7T10, 7T11, 7T6S, 7T6T, 7T6U, 7T6V, 7T8X, 7T90, 7T94, 7T96, 7T9I, 7T9N, 7TD0, 7TD1, 7TD2, 7TD3, 7TD4, 7TMW, 7TRK, 7TRP, 7TRQ, 7TRS, 7TUY, 7TUZ, 7UM5, 7UM6, 7UM7, 7UTZ, 7V3Z, 7V68, 7V69, 7V6A, 7VFX, 7VGX, 7VGY, 7VGZ, 7VIE, 7VIF, 7VIG, 7VIH, 7VL8, 7VL9, 7VLA, 7W0L, 7W0M, 7W0N, 7W0O, 7W0P, 7W2Z, 7W53, 7W55, 7W56, 7W57, 7W6P, 7W7E, 7WF7, 7WIC, 7WIG, 7WJ5, 7WKD, 7WQ3, 7WQ4, 7WV9, 7WVU, 7WVV, 7WVW, 7WVX, 7WVY, 7WZ4, 7X1T, 7X1U, 7X2C, 7X2D, 7X2F, 7X5H, 7X9A, 7X9B, 7X9Y, 7XAT, 7XAU, 7XAV, 7XBD, 7XBW, 7XBX, 7XJJ, 7XJK, 7XJL, 7XK8, 7XK9, 7XKA, 7XMR, 7XMS, 7XMT, 7XOU, 7XOV, 7XOW, 7XOX, 7XT8, 7XT9, 7XTA, 7XTB, 7XW5, 7XW6, 7XW9, 7XWO, 7XXH, 7XXI, 7XY6, 7XY7, 7Y1F, 7Y24, 7Y26, 7Y27, 7Y3G, 7Y64, 7Y65, 7Y66, 7Y67, 7Y89, 7YAC, 7YAE, 7YIT, 7YJ4, 7YK6, 7YK7, 7YKD, 7YM8, 7YMH, 7YON, 7YOO, 7YS6, 7YU3, 7YU4, 7YU5, 7YU6, 7YU7, 7YU8, 8DPF, 8DPG, 8DPH, 8DPI, 8DZP, 8DZQ, 8DZR, 8DZS, 8E9W, 8E9X, 8E9Y, 8E9Z, 8EA0, 8EF5, 8EF6, 8EFB, 8EFL, 8EFO, 8EFQ, 8F76, 8F7Q, 8F7R, 8F7S, 8F7W, 8FEG, 8FX5, 8FY8, 8FYE, 8FYL, 8FYT, 8FYX, 8G05, 8G59, 8G94, 8GAG, 8GDZ, 8GE1, 8GE2, 8GE3, 8GE4, 8GE5, 8GE6, 8GE7, 8GE8, 8GE9, 8GEA, 8GEB, 8GEC, 8GED, 8GEE, 8GEF, 8GEG, 8GEH, 8GFV, 8GFW, 8GFX, 8GFY, 8GFZ, 8GG0, 8GG1, 8GG2, 8GG3, 8GG4, 8GG5, 8GG6, 8GG7, 8GG8, 8GG9, 8GGA, 8GGB, 8GGI, 8GGJ, 8GGK, 8GGL, 8GGM, 8GGN, 8GGO, 8GGP, 8GGQ, 8GGR, 8GGS, 8GGT, 8GGU, 8GGV, 8GGW, 8GGX, 8GGY, 8GGZ, 8GH1, 8GHV, 8GUQ, 8GUR, 8GUS, 8GUT, 8GY7, 8H4I, 8H4K, 8H4L, 8HDO, 8HDP, 8HK2, 8HK3, 8HK5, 8HNK, 8HNL, 8HNM, 8I2G, 8I95, 8I97, 8I9A, 8I9L, 8I9S, 8IA2, 8IA7, 8IA8, 8IBU, 8IBV, 8IC0, 8ID3, 8ID4, 8ID6, 8ID8, 8ID9, 8IKG, 8IKH, 8INR, 8IOC, 8IOD, 8IRR, 8IRS, 8IRT, 8IRV, 8IU2, 8IYS, 8IYX, 8IZ4, 8J18, 8J19, 8J1A, 8J20, 8J21, 8J6D, 8JBF, 8JJ8, 8JJP, 8JLN, 8JLO, 8JLP, 8JLQ, 8JLR, 8JLZ, 8JPN, 8JPP, 8JSO, 8JSP, 8JT6, 8JXR, 8JXS, 8JZZ, 8K2X, 8K3Z, 8K6M, 8K6N, 8K6O, 8K8J, 8K9K, 8K9L, 8KFX, 8KFY, 8KFZ, 8KGK, 8KH4, 8PJK, 8PKM, 8POK, 8QJ2, 8SAI, 8SG1, 8SMV, 8T3O, 8T3Q, 8TB0, 8TF5, 8THK, 8THL, 8TYW, 8TZQ, 8U02, 8U1U, 8U26, 8U4N, 8U4O, 8U4P, 8U4Q, 8U4S, 8U8F, 8UGW, 8UGY, 8UH3, 8UHB, 8UNL, 8UNM, 8UNN, 8UNO, 8UNP, 8UNQ, 8UNR, 8UNS, 8UNT, 8UNU, 8UNV, 8UNW, 8UNX, 8UNY, 8UNZ, 8UO0, 8UO1, 8UO2, 8UO3, 8UO4, 8UWL, 8UXV, 8V6U, 8W87, 8W88, 8W89, 8W8A, 8W8B, 8W8Q, 8W8R, 8W8S, 8WC8, 8WCA, 8WDT, 8WJX, 8WOG, 8WP1, 8WRB, 8WRZ, 8WSS, 8WST, 8WU1, 8WW2, 8WWH, 8WWI, 8WWJ, 8WWK, 8WWL, 8WWM, 8WWN, 8WZ2, 8X16, 8X17, 8X2K, 8X3L, 8X8L, 8X8N, 8XBE, 8XBG, 8XBH, 8XBI, 8XGM, 8XGO, 8XGS, 8XGU, 8XML, 8XOG, 8XOH, 8XOI, 8XOJ, 8XOR, 8XOS, 8XZF, 8XZG, 8XZH, 8XZJ, 8YKW, 8YKX, 8YN2, 8YN3, 8YN4, 8ZBE, 8ZCJ, 8ZH8, 8ZJD, 8ZJE, 8ZPS, 8ZPT, 8ZQE, 8ZSJ, 8ZSP, 9AST, 9BKJ, 9BKK, 9CBL, 9CBM, 9IJD, 9IJE, 9IZH, 9JKQ |
| **PIF motif** (93 simulated receptors, 149 inactive PDBs belonging to 20 receptors, and 410 active PDBs belonging to 65 receptors) | PAR3, P2Y10, ACKR2, GP182, ADRB2, ADRB1, 5HT1A, ADA2A, AA3R, ADRB3, DRD2, ADA2B, ADA2C, NK2R, DRD1, C5AR1, DRD4, DRD5, HRH2, CXCR1, CXCR2, ADA1D, NK1R, ACKR3, PAR1, NPY1R, 5HT1D, 5HT1B, 5HT2A, 5HT2C, 5HT1E, AA2AR, AA2BR, NK3R, BKRB2, AA1R, SSR1, SSR2, 5HT1F, CCR1, SSR3, 5HT7R, ADA1A, HRH1, ADA1B, OPRM, DRD3, OPRD, OPRK, P2RY2, 5HT2B, LPAR6, BKRB1, GALR1, 5HT5A, P2RY1, MTR1A, HCAR3, CX3C1, AGTR2, NPY4R, 5HT6R, CCR3, CCR4, GPR17, MTR1L, 5HT4R, GP176, P2RY6, GPR19, FFAR4, GP139, P2RY8, HCAR2, RL3R2, QRFPR, OXGR1, TAAR1, NPY6R, GPR20, SUCR1, HCAR1, GP174, GPR61, NMUR2, OPN3, GPR35, CLTR2, TAAR3, TAAR2, UR2R, GP132, CLTR1 | 2R4R, 2R4S, 2RH1, 3D4S, 3EML, 3KJ6, 3NY8, 3NY9, 3NYA, 3PBL, 3PDS, 3PWH, 3REY, 3RFM, 3RZE, 3UZA, 3UZC, 3VG9, 3VGA, 4DJH, 4EIY, 4GBR, 4IAQ, 4IAR, 4N6H, 4RWA, 4RWD, 5D5A, 5D5B, 5D6L, 5IU4, 5IU7, 5IU8, 5IUA, 5IUB, 5JQH, 5JTB, 5K2A, 5K2B, 5K2C, 5K2D, 5MZJ, 5MZP, 5N2R, 5N2S, 5NLX, 5NM2, 5NM4, 5O9H, 5OLG, 5OLH, 5OLO, 5OLV, 5OLZ, 5OM1, 5OM4, 5UEN, 5UIG, 5UVI, 5V54, 5VRA, 5WIU, 5WIV, 5X7D, 5ZBH, 5ZBQ, 6A93, 6A94, 6AQF, 6BQH, 6C1Q, 6C1R, 6E59, 6GT3, 6HLL, 6HLO, 6HLP, 6J20, 6J21, 6JZH, 6LFL, 6LPJ, 6LPK, 6LPL, 6ME2, 6ME3, 6ME4, 6ME5, 6MH8, 6OBA, 6PRZ, 6PS0, 6PS1, 6PS2, 6PS3, 6PS4, 6PS5, 6PS6, 6PS7, 6PS8, 6S0L, 6S0Q, 6VI4, 6WGT, 6WH4, 6WQA, 6ZDR, 6ZDV, 7ARO, 7BVQ, 7C61, 7DFP, 7PX4, 7PYR, 7RM5, 7T32, 7UL5, 7VOD, 7VOE, 7WC4, 7WC5, 7WC6, 7WC7, 7WC8, 7WC9, 7XN9, 7XNA, 7YMJ, 8A2O, 8A2P, 8C9W, 8CIC, 8CU6, 8CU7, 8DU3, 8FYN, 8GNE, 8GNG, 8HN1, 8JJL, 8JJO, 8JT8, 8JWY, 8JWZ, 8PWN, 8X5X, 8X5Y, 8X63, 8X64 | 2YDO, 2YDV, 3P0G, 3QAK, 3SN6, 3VW7, 4LDE, 4LDL, 4LDO, 4QKX, 4UG2, 4UHR, 4XNV, 4XNW, 5G53, 5TUD, 5UNF, 5UNG, 5UNH, 5WF5, 5WF6, 5XJM, 6B73, 6BQG, 6D9H, 6E67, 6G79, 6GDG, 6JOD, 6K41, 6K42, 6LFM, 6LFO, 6MXT, 6N48, 6NI3, 6PT2, 6PT3, 6RZ4, 6RZ5, 6RZ6, 6RZ7, 6RZ8, 6RZ9, 6VMS, 6WHA, 7BTS, 7BU6, 7BU7, 7BZ2, 7C6A, 7CKW, 7CKX, 7CKY, 7CKZ, 7CMU, 7CMV, 7CRH, 7DB6, 7DFL, 7DHI, 7DHR, 7E2X, 7E2Y, 7E2Z, 7E32, 7E33, 7EJ0, 7EJ8, 7EJA, 7EJK, 7F0T, 7F1O, 7F1Z, 7F23, 7F24, 7F2O, 7F6H, 7F6I, 7JNI, 7JOZ, 7JV5, 7JVP, 7JVQ, 7JVR, 7LD3, 7LD4, 7LJC, 7LJD, 7P00, 7P02, 7RAN, 7RMG, 7RMH, 7RMI, 7SK3, 7SK4, 7SK5, 7SK6, 7SK7, 7SK8, 7SK9, 7SRR, 7SRS, 7T10, 7T11, 7UM5, 7UM6, 7UM7, 7VGX, 7VGY, 7VGZ, 7VL8, 7VL9, 7VLA, 7VUG, 7VUH, 7VUI, 7VUJ, 7W55, 7W57, 7W6P, 7W7E, 7WIC, 7WIG, 7WJ5, 7WQ3, 7X2C, 7X2D, 7X2F, 7X5H, 7X9A, 7X9Y, 7XAT, 7XAU, 7XAV, 7XBW, 7XBX, 7XJJ, 7XK2, 7XK8, 7XK9, 7XKA, 7XMR, 7XT8, 7XT9, 7XTA, 7XTB, 7XV3, 7XWO, 7XXH, 7XY6, 7XY7, 7Y1F, 7Y24, 7Y26, 7Y27, 7Y64, 7Y65, 7Y66, 7Y67, 7Y89, 7YAC, 7YAE, 7YIT, 7YJ4, 7YK6, 7YK7, 7YM8, 7YMH, 7YS6, 7ZL9, 7ZLY, 8DPF, 8DPG, 8DPH, 8DPI, 8DZP, 8DZQ, 8DZR, 8DZS, 8EF5, 8EF6, 8EFB, 8EFL, 8EFO, 8EFQ, 8F7Q, 8F7R, 8F7S, 8F7W, 8FEG, 8FY8, 8FYE, 8FYL, 8FYT, 8FYX, 8G59, 8GDZ, 8GE1, 8GE2, 8GE3, 8GE4, 8GE5, 8GE6, 8GE7, 8GE8, 8GE9, 8GEA, 8GEB, 8GEC, 8GED, 8GEE, 8GEF, 8GEG, 8GEH, 8GEI, 8GEJ, 8GFV, 8GFW, 8GFX, 8GFY, 8GFZ, 8GG0, 8GG1, 8GG2, 8GG3, 8GG4, 8GG5, 8GG6, 8GG7, 8GG8, 8GG9, 8GGA, 8GGB, 8GGC, 8GGE, 8GGF, 8GGI, 8GGJ, 8GGK, 8GGL, 8GGM, 8GGN, 8GGO, 8GGP, 8GGQ, 8GGR, 8GGS, 8GGT, 8GGU, 8GGV, 8GGW, 8GGX, 8GGY, 8GGZ, 8GH0, 8GH1, 8H2G, 8H4I, 8H4K, 8H4L, 8H8J, 8HDO, 8HDP, 8HK5, 8HQE, 8HQM, 8HQN, 8HS2, 8HS3, 8HSC, 8HVI, 8I7V, 8I7W, 8IA2, 8IC0, 8ID3, 8ID4, 8ID6, 8ID8, 8ID9, 8IHB, 8IHF, 8IHH, 8IHI, 8IHJ, 8IHK, 8IJ3, 8IJA, 8IJB, 8IJD, 8IRR, 8IRS, 8IRT, 8IRV, 8IY9, 8IYH, 8IYS, 8IYW, 8IZB, 8J6I, 8J6J, 8J6L, 8J6P, 8J6Q, 8J6R, 8JBF, 8JEF, 8JEI, 8JER, 8JHN, 8JHY, 8JII, 8JIL, 8JIM, 8JJ8, 8JLN, 8JLO, 8JLP, 8JLQ, 8JLR, 8JLZ, 8JPN, 8JPP, 8JSO, 8JSP, 8JT6, 8JXR, 8JXS, 8JZ7, 8JZZ, 8K5B, 8K5C, 8K5D, 8K6M, 8K6O, 8K9K, 8K9L, 8KGG, 8KGK, 8KH5, 8PJK, 8PKM, 8POK, 8T3O, 8T3Q, 8TB0, 8TB7, 8THK, 8THL, 8TZQ, 8U02, 8U26, 8UGW, 8UGY, 8UH3, 8UHB, 8UNL, 8UNM, 8UNN, 8UNO, 8UNP, 8UNQ, 8UNR, 8UNS, 8UNT, 8UNU, 8UNV, 8UNW, 8UNX, 8UNY, 8UNZ, 8UO0, 8UO1, 8UO2, 8UO3, 8UO4, 8UWL, 8V6U, 8W87, 8W88, 8W89, 8W8A, 8W8B, 8WC8, 8WCA, 8WDT, 8WJX, 8WOG, 8WP1, 8WZ2, 8X16, 8X17, 8XOR, 8XOS, 8YKW, 8YKX, 8YN2, 8YN3, 8YN4, 8ZH8, 8ZSJ, 8ZSP, 9CBL, 9CBM, 9IJD, 9IJE, 9IQT, 9JKQ |

## Source Data Files

**Source Data 1** (*s01_receptors_is_resolved.csv)*. This CSV contains all simulated receptors, including their class, type, and subclass, as well as whether a PDB entry is available in UniProt and GPCRdb. A manual review of UniProt and GPCRdb was conducted to determine whether each receptor is considered experimentally resolved.

**Source Data 2** (*s02_maf_segment_description.csv*). This CSV contains information about the different ICL and ECL loops per receptor and state in the mAF models.

**Source Data 3** (*s03_pdb_segment_description.csv*). This CSV contains information about ICL and ECL loops per experimentally resolved structure.

**Source Data 4** (*s04_plddt_segment.csv*). This CSV contains the average pLDDT confidence score per receptor and segment.

**Source Data 5** (*s05_maf_rmsf.csv*). This CSV contains the RMSF per residue for the mAF simulations.

**Source Data 6** (*s06_gpcrmd_rmsf.csv*). This CSV contains the RMSF per residue for the simulations obtained from GPCRmd.

**Source Data 7** (*s07_initial_state.csv*. This CSV contains the mAF models’ TM6–TM2 interhelix distance (before simulation), used to determine activation state.

**Source Data 8** (*s08_transitions.csv*). This CSV contains the number of activation state transitions per receptor, state, and replicate.

**Source Data 9** (*s09_state.csv*). This CSV contains the TM6–TM2 interhelix distance per frame (simulation strided with a value of 10).

**Source Data 10** (*s10_adrb2_rmsd_pdbs.csv*). This CSV contains the per-frame RMSD of the orthosteric binding pocket (OBP) for β2AR, compared against all β2AR PDBs with a bound ligand.

**Source Data 11** (*s11_orthosteric_pocket_additional.csv*). This CSV contains additional OBP information per receptor, related to Source Data 11.

**Source Data 12** (*s12_cluster_info_per_receptor.csv*). This CSV contains clustering summary information per receptor.

**Source Data 13** (*s13_cluster_info_per_cluster.csv*). This CSV contains clustering results per receptor and cluster.

**Source Data 14** (*s14_closest_frame_per_cluster.csv*). This CSV contains the most representative frame per cluster (closest to the average structure).

**Source Data 15** (*s15_cluster_refframe_rmsd_to_ref.csv*). This CSV contains the RMSD of the reference frame per cluster compared to the global reference structure.

**Source Data 16** (*s16_cluster_descriptors.csv*). This CSV contains descriptors calculated per cluster using fpocket.

